# A COQ4-like enzyme catalyzes one-step oxidative decarboxylation in shikonin biosynthesis

**DOI:** 10.64898/2026.11.29.768455

**Authors:** Yuxing Xu, Panyun Wang, Zhongxiang Su, Yaxin Chang, Che Zhan, Yuweng Zhang, Yunting Lei, Han Guo, Ke-Na Feng

## Abstract

Shikonin/alkannin and their derivatives are bioactive naphthoquinones characteristic of Boraginaceae plants. Despite decades of research, the enzyme converting 3-geranyl-4-hydroxybenzoic acid (GBA) to geranylhydroquinone (GHQ), a central step in shikonin scaffold formation, has remained unknown. Here, we identify this enzyme and uncover its evolutionary recruitment into specialized metabolism.

Using *Onosma paniculata*, we combined haplotype-resolved genome assembly, root single-nucleus transcriptomics, enzymatic screening, comparative genomics, and biochemical analyses to identify the COQ4-family protein OpC4L as the missing enzyme and reconstruct the evolutionary assembly of the pathway.

We show that COQ4, typically a single-copy gene in angiosperms, underwent unusual expansion in Boraginales. OpC4L retained an ancestral activity shared by diverse eukaryotic COQ4 proteins but was recruited through expression enrichment in periderm-like cells and relocalization to the endoplasmic reticulum. Biochemical and isotope-labelling analyses demonstrate that OpC4L catalyses an O₂-dependent, single-step oxidative decarboxylation of GBA to GHQ without releasing a free decarboxylated intermediate.

This work fills a long-standing gap in shikonin biosynthesis and supports stepwise pathway evolution through gene-family expansion, duplication, and clustering. It also provides direct biochemical evidence relevant to the debated catalytic role of COQ4 in eukaryotic coenzyme Q biosynthesis, illustrating how specialized metabolism can illuminate unresolved enzyme chemistry in primary metabolism.

## Introduction

Many Boraginaceae plants with red roots have been used for centuries as traditional medicines and natural dyes (Papageorgiou *et al*., 1999; Auber *et al*., 2020). Shikonin/alkannin and their derivatives are the major bioactive compounds accumulating in the root periderm of these plants and exhibit anti-inflammatory (Andújar *et al*., 2010), anticancer (Sankawa *et al*., 1977; Han *et al*., 2007; Chen *et al*., 2011), antimicrobial (Brigham *et al*., 1999), antiviral (Jin *et al*., 2020), and wound-healing activities (Papageorgiou, 1978; Shu *et al*., 2022). Their combined pharmacological and natural coloring properties have supported broad applications and substantial demand in the pharmaceutical, cosmetic, and food industries (Andújar *et al*., 2013; Guo *et al*., 2019).

Shikonin biosynthesis has been extensively studied, yet several key steps remain unresolved. The pathway combines a phenylpropanoid-derived aromatic moiety, *p*-hydroxybenzoic acid, with an isoprenoid side chain from geranyl diphosphate (Schmid and Zenk, 1971). These two precursors are joined by *p*-hydroxybenzoate geranyltransferase to form 3-geranyl-4-hydroxybenzoic acid (GBA), which is subsequently converted to geranylhydroquinone (GHQ), a key intermediate in shikonin scaffold formation (Inouye *et al*., 1979; R. Wang *et al*., 2023). Chemically, this conversion entails both decarboxylation and aromatic hydroxylation, raising two possible mechanistic models (Widhalm and Rhodes, 2016): a one-step reaction that directly couples the two transformations, or a two-step process involving geranylphenol as a free decarboxylated intermediate (Fig. 1A). Although several upstream and downstream enzymes in shikonin biosynthesis have been identified (Figs. 2A, S1) (Wang *et al*., 2019; Ueoka *et al*., 2020; Song *et al*., 2020, 2021; Oshikiri *et al*., 2020; Suttiyut *et al*., 2022), the enzyme responsible for GBA-to-GHQ conversion has remained unknown, leaving a central gap in the pathway.

**Fig. 1.**
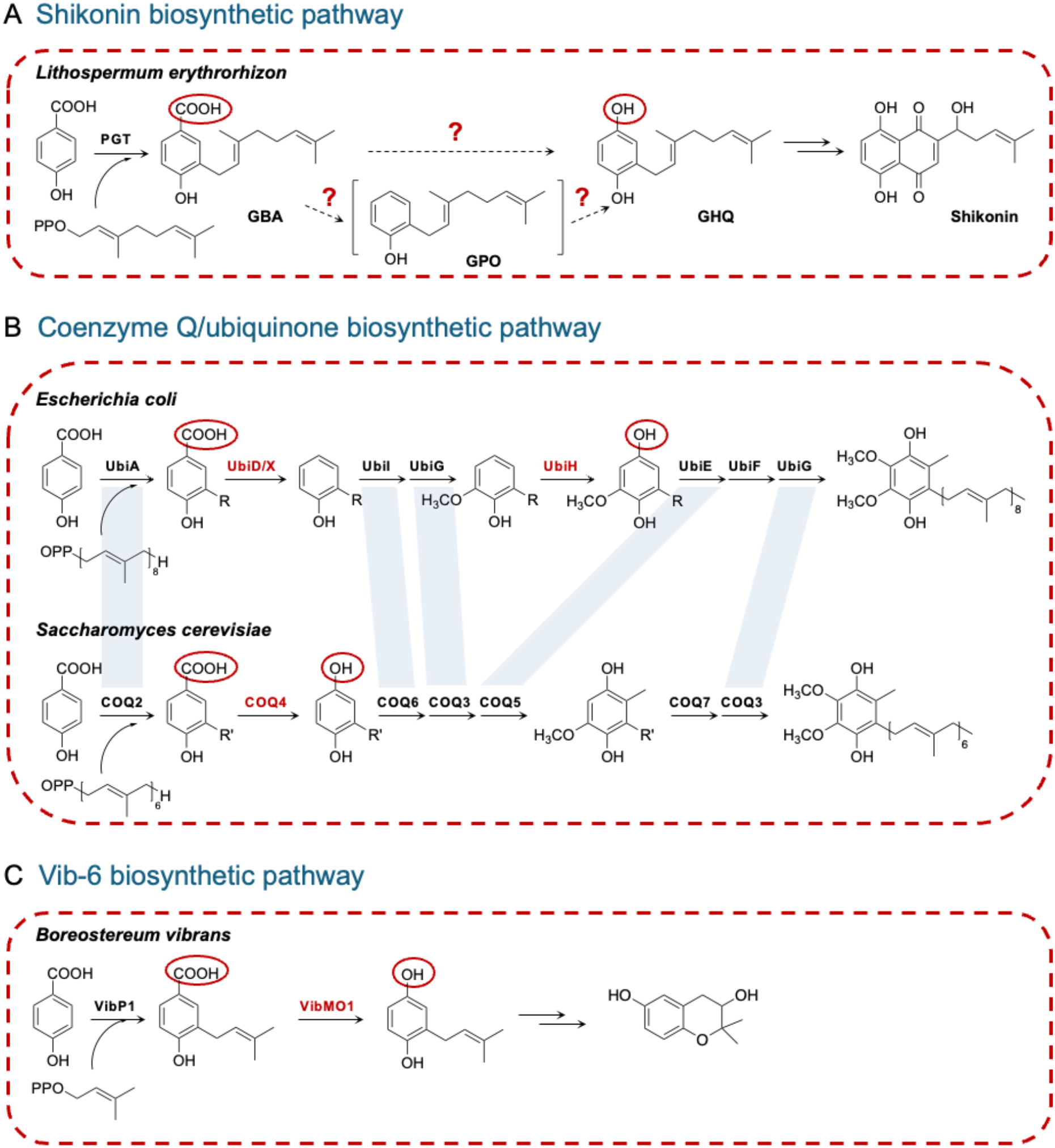
Biosynthetic pathways of four hydroquinone meroterpenoids. **(A)** The shikonin biosynthetic pathway, in which the enzyme responsible for the oxidative decarboxylation step remains unidentified. **(B)** The coenzyme Q/ubiquinone biosynthetic pathways in *Escherichia coli* and yeast. In *E. coli*, formation of the hydroquinone moiety is jointly catalyzed by the UbiX/UbiD decarboxylase complex and the UbiH hydroxylase. In yeast, ScCOQ4 is considered a key enzyme involved in this process, although its precise catalytic order within the pathway remains unresolved. Colored ribbons connect orthologous genes between *E. coli* and yeast. **(C)** VibMO1 from *Boreostereum vibrans* catalyzes oxidative decarboxylation to generate the hydroquinone moiety.

**Fig. 2.**
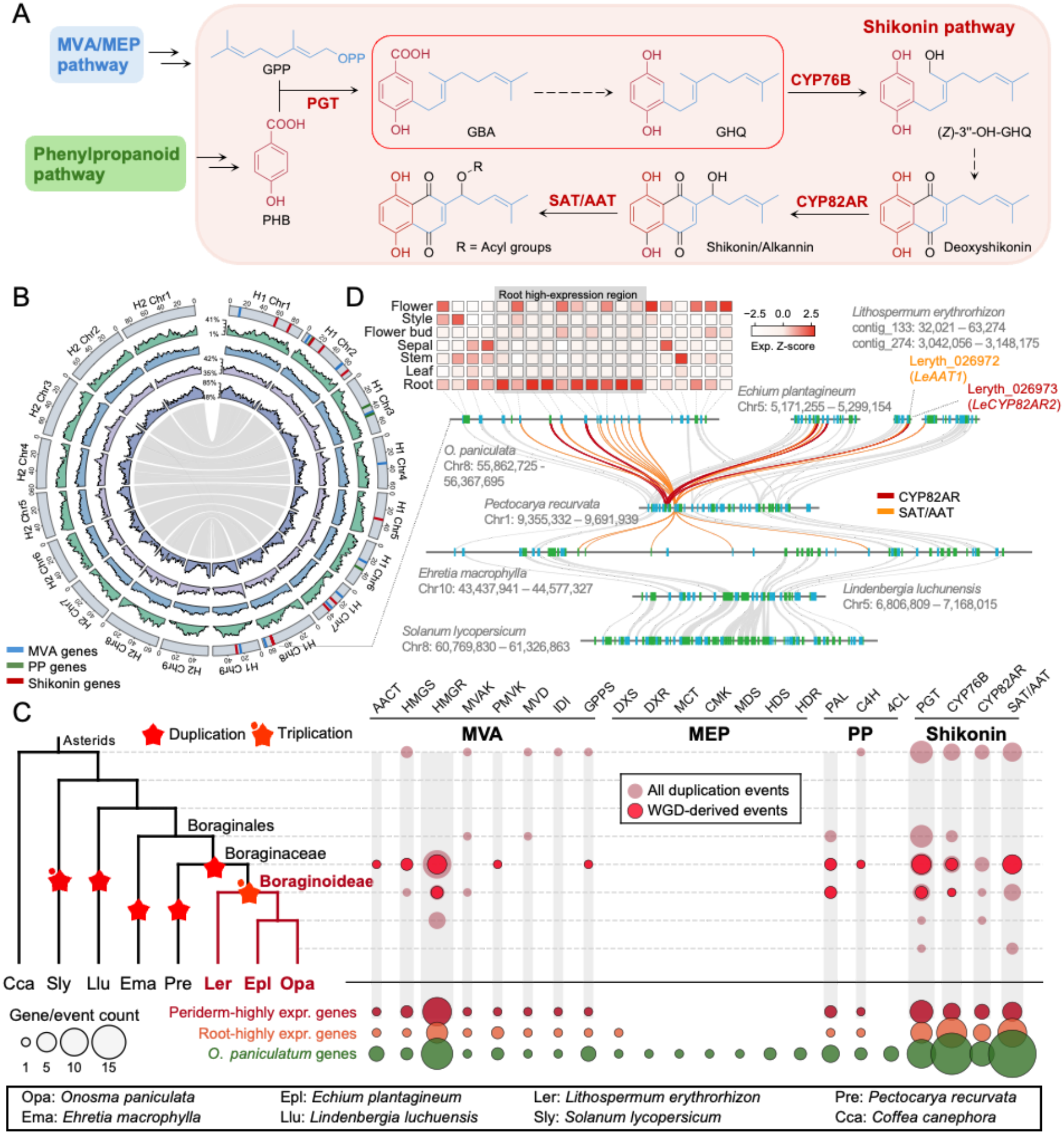
Evolution of Boraginaceae genomes and known shikonin biosynthetic enzyme families. **(A)** Shikonin biosynthetic pathway. A more complete pathway diagram is provided in Fig. S1. **(B)** Overview of the *O. paniculata* genome assembly. Tracks (inside to outside): segmental similarity links, repeat density, GC content, relative expression level, gene density, and chromosome length. **(C)** Polyploidization history and duplication patterns of known shikonin biosynthetic enzyme families. Left, inferred post-gamma polyploidization events on the species tree (star, WGD; star with dot, WGT; red branches, shikonin-accumulating species). Bottom dot plots indicate *O. paniculata* gene copy numbers, root-enriched genes, and periderm-enriched genes for each family. Right dot plots summarize duplication events of periderm-enriched genes across phylogenetic placements (pink, all duplication events; red, WGD/WGT-derived events). **(D)** Evolution of the *CYP82AR*-*SAT*/*AAT* gene cluster. The inset heatmap shows relative expression of genes in the *O. paniculata* cluster across bulk tissues, with the root high-expression region indicated. Microsyntenic regions are labeled by species and genomic coordinates. Genes are shown as boxes (blue, forward strand; green, reverse strand), and syntenic gene pairs are connected by curves. *CYP82AR* and *SAT*/*AAT* genes are highlighted in red and orange, respectively.

This missing shikonin step is chemically similar to the C1 modification in coenzyme Q (ubiquinone) biosynthesis (Fig. 1B) (Auber *et al*., 2020). Coenzyme Q is a conserved lipid-soluble electron carrier in the respiratory chain. Like shikonin, it is a hydroquinone meroterpenoid derived from a prenylated aromatic precursor (Aussel *et al*., 2014; Stefely and Pagliarini, 2017). In *Escherichia coli*, C1 modification is achieved through two separable reactions: decarboxylation catalyzed by the UbiD/UbiX system (White *et al*., 2015; Marshall *et al*., 2017) and hydroxylation catalyzed by UbiH (Abby *et al*., 2020). However, eukaryotes do not have clear homologs of these bacterial decarboxylases, implying that they use a different enzymatic strategy (Auber *et al*., 2020). COQ4 has long been considered a scaffold component of the eukaryotic coenzyme Q biosynthetic complex (Marbois *et al*., 2005), but recent studies suggest that it may directly participate in C1 modification (Pelosi *et al*., 2024; Nicoll *et al*., 2024). Whether this COQ4-associated reaction proceeds through a one-step oxidative decarboxylation (Pelosi *et al*., 2024) or through a two-step process (Nicoll *et al*., 2024) involving a free decarboxylated intermediate remains controversial (Fig. S2).

Despite this similarity in catalytic transformation to coenzyme Q biosynthesis, the missing enzyme in the shikonin pathway was not necessarily expected to belong to the COQ4 family. In a previous study, we identified VibMO1, a flavin-dependent monooxygenase from the fungus *Boreostereum vibrans*, that catalyzes oxidative decarboxylation to form a hydroquinone scaffold (Fig. 1C) (Yang *et al*., 2016). This precedent suggested that such reactions are not limited to COQ4-like proteins and can be catalyzed independently by different classes of oxidative enzymes. Peroxidases (Berlin and Barz, 1975), cytochrome P450s (Grant *et al*., 2015), flavin-dependent enzymes (Feng *et al*., 2015), and other oxidoreductases were therefore all plausible candidates for aromatic hydroxylation or oxidative decarboxylation.

To identify the enzyme responsible for this missing step, here we focused on *Onosma paniculata*, a Boraginoideae species that accumulates shikonin derivatives in its roots (Fig. S3). By integrating genome assembly, tissue-level transcriptomes, and root single-nucleus transcriptomes, we identified a periderm-like cell cluster enriched for known shikonin biosynthetic genes and defined a pathway-associated coexpression module within shikonin-producing cells. Candidate screening and in vitro enzyme assays then identified OpC4L as the enzyme converting GBA to GHQ. OpC4L is a paralog of COQ4, which is highly conserved and typically present as a single-copy gene in other species but underwent an unusual expansion in Boraginales. Together with the evolutionary histories of other shikonin enzyme families, these findings support a stepwise assembly of the pathway through gene duplication, regulatory divergence, and gene clustering. Comparative assays showed that OpC4L activity is conserved among diverse eukaryotic COQ4 proteins, allowing the catalytic function of the COQ4 family to be examined outside the native CoQ biosynthetic complex. Further biochemical analyses demonstrate that OpC4L catalyzes an O₂-dependent oxidative decarboxylation of GBA to GHQ without releasing free geranylphenol (GPO), directly supporting a one-step reaction model. Thus, our work resolves a long-standing gap in shikonin biosynthesis by identifying the enzyme responsible for the oxidative decarboxylation step and provides new insight into the catalytic function of COQ4 in eukaryotic coenzyme Q biosynthesis.

## Materials and Methods

### Plant materials

Wild *Onosma paniculata* plants and seeds were collected from Huize County, Yunnan, China. Leaf tissue from a wild plant was used for genome survey sequencing and PacBio HiFi genome sequencing. Multiple tissues from mature wild plants, including roots, leaves, flowering stems, shoot tips, floral buds, sepals, red flowers, purple flowers, and styles, were collected for bulk RNA-seq. Seeds were germinated and grown under laboratory conditions, and tissues from laboratory-cultivated seedlings were used for Hi-C sequencing, full-length transcriptome sequencing, and mature-root single-nucleus RNA-seq. Roots showing visible red shikonin/alkannin and their derivatives accumulation were used for single-nucleus RNA-seq. *Arabidopsis thaliana* and *Nicotiana benthamiana* were used for transient subcellular localization assays. Additional information on plant growth and tissue collection is provided in Supplemental Information.

### Sequencing datasets

Genome survey sequencing was performed using paired-end short reads generated on the DNBSEQ-T7 platform. For *de novo* genome assembly, a PacBio HiFi long-read library was constructed from genomic DNA extracted from wild *O. paniculata* leaf tissue and sequenced on the PacBio Sequel II platform. A Hi-C library was constructed from leaf tissue of a laboratory-cultivated seedling and sequenced on the DNBSEQ-T7 platform to support chromosome-scale scaffolding. For transcriptome-based gene annotation, a full-length cDNA library was constructed from mixed root and leaf RNA of a laboratory-cultivated seedling and sequenced on the PacBio Sequel II platform. Bulk RNA-seq libraries were constructed from field-collected tissues and sequenced on the DNBSEQ-T7 platform to support tissue-level expression analysis. For single-nucleus RNA-seq, nuclei were isolated from mature roots of two laboratory-cultivated seedlings by tissue chopping, purified by fluorescence-activated nuclei sorting, and used to construct 10x Genomics single-nucleus transcriptome libraries. These libraries were sequenced on the Illumina NovaSeq 6000 platform. Details of library construction, nuclei sorting, sequencing, and subsequent bioinformatic analyses are provided in Supplemental Information.

### Gene cloning, heterologous expression, and subcellular localization

Candidate genes were cloned from *O. paniculata* root cDNA. Representative COQ4 orthologs from *O. paniculata*, *Arabidopsis thaliana*, *B. vibrans*, and *Saccharomyces cerevisiae* were obtained for comparative functional assays. Candidate genes and COQ4 orthologs were heterologously expressed in *Escherichia coli* BL21(DE3), and crude enzyme extracts were prepared for in vitro enzyme assays. For purified-enzyme assays, OpC4L6 was expressed as tagged recombinant protein and purified by affinity chromatography. For subcellular localization, OpC4L6 and OpCOQ4 were expressed as GFP-fusion proteins together with ER or mitochondrial markers in transient expression assays using Arabidopsis protoplasts and *N. benthamiana* leaves. Detailed cloning, expression, protein purification, and transient expression procedures are described in Supplemental Information.

### Enzyme assays and metabolite identification

Crude enzyme extracts and purified proteins were assayed in vitro using GBA or GPO as substrates. Reaction products were analyzed by LC-MS, and GBA, GPO, and GHQ were identified by comparison with authentic standards. The standards were chemically prepared and confirmed by ¹H NMR spectroscopy before use. To distinguish one-step oxidative decarboxylation from a two-step pathway through free GPO, enzyme assays included time-course analysis, GPO feeding, catalytic-site mutagenesis, EDTA treatment, anaerobic reactions, ^18^O_2_ labeling, and purified OpC4L reactions supplemented with low-molecular-weight fractions from empty-vector lysates. Detailed procedures for enzyme reactions, chemical synthesis, LC-MS analysis, and metabolite identification are provided in Supplemental Information.

## Results

### The *Onosma paniculata* genome reveals polyploidization history and a *CYP82AR*-*SAT*/*AAT* biosynthetic gene cluster

To provide a genomic framework for shikonin pathway discovery and comparative analyses, we generated a chromosome-scale genome assembly of *O. paniculata* (Opa). Using 79.42 Gb of PacBio HiFi CCS reads (∼100× coverage; read N50 = 17,505 bp) and 115.64 Gb of Hi-C data (∼150× coverage), we obtained a haplotype-resolved assembly partitioned into two haplotypes, each anchored to nine pseudochromosomes, indicating a haploid chromosome number of n = 9 for *O. paniculata* (Figs. 2B, S6). The two haplotypes covered 618.99 Mb and 594.67 Mb, respectively (with contig N50 of 9.55 Mb and 10.31 Mb, respectively), and BUSCO analysis indicated high completeness, with complete BUSCO scores of 97.7% and 97.3%, respectively (Table S2). The Opa pseudochromosomes showed strong synteny with the related Boraginaceae species *Echium plantagineum* (Epl), supporting the high continuity and completeness of the assembly (Fig. S9). We annotated protein-coding genes by integrating multi-tissue RNA-seq, PacBio Iso-Seq, homologous protein evidence, and *de novo* prediction (Table S3), yielding 29,644 and 27,644 protein-coding genes in the two haplotypes, respectively. Gene models from haplotype 1 were used for subsequent analyses (Dataset S1).

We next reconstructed the polyploidization history of Opa and related Boraginales species. Comparative synteny and gene tree analyses revealed different genome duplication histories among the sampled Boraginales lineages after the core-eudicot gamma event (Fig. 2C; Supplemental Notes). Boraginaceae species underwent at least two post-gamma whole-genome duplication (WGD) events, with the older event inferred in the common ancestor of the family, whereas only one post-gamma WGD was detected in the Ehretiaceae species *Ehretia macrophylla* (Ema). Cross-species comparisons of syntenic blocks further showed that Opa, Epl, and *Lithospermum erythrorhizon* (Ler), all from Boraginoideae, share a more recent polyploidization event that is more consistent with whole-genome triplication (WGT) than with a simple duplication (Figs. 2C, S7 and S10). By contrast, *Pectocarya recurvata* (Pre) from Cynoglossinae appears to have inherited the ancestral Boraginaceae WGD and then independently undergone an additional WGD event (Fig. 2C). We next traced the evolutionary histories of shikonin biosynthetic gene families. Nearly all examined families in the mevalonate (MVA), phenylpropanoid (PP), and shikonin-specific pathways, except the *4CL* family, contained members exhibiting enriched expression in roots or periderm-like cells (see below), most of which had undergone one or more duplications. Several duplications near the origins of Boraginaceae or Boraginoideae were associated with WGD/WGT-derived syntenic blocks (Fig. 2C), suggesting that early polyploidization promoted gene retention and expression specialization during shikonin pathway evolution.

In addition to whole-genome duplication, local gene duplication and clustering also contributed to the organization of the shikonin pathway. We identified a compact *CYP82AR-SAT/AAT* gene cluster containing shikonin-biosynthesis-related genes on Opa chromosome 8 (Fig. 2D). This cluster spans approximately 266 kb and contains 13 genes, including nine *SAT/AAT* genes (Oshikiri *et al*., 2020, 2024) and two *CYP82AR* genes (Song *et al*., 2021). Except for three genes with no detectable expression in the tissues examined, the remaining ten genes were highly expressed in roots, and five showed root-specific expression. Cross-species synteny comparisons showed that homologous regions outside Boraginales lacked both *CYP82AR* and *SAT/AAT* genes. *SAT/AAT* genes first appeared in the corresponding region of Ema, whereas all examined Boraginaceae species retained adjacent *CYP82AR* and SAT/AAT genes in this region, although copy numbers varied among species (Fig. 2D). These results suggest that the *CYP82AR*-*SAT/AAT* gene cluster was assembled gradually around the origin of Boraginaceae. Its local organization may have facilitated coordinated, tissue-enriched expression of shikonin-specific pathway genes.

### Single-nucleus RNA-seq identifies candidate enzymes for GBA-to-GHQ conversion

Shikonin and its derivatives accumulate predominantly in roots, especially in the outer tissues of mature roots (Figs. 3A, S3). Previous tissue-level comparisons (Wu *et al*., 2017), hairy root transcriptomes (Auber *et al*., 2020; Suttiyut *et al*., 2022), and dissected periderm transcriptomes (Auber *et al*., 2020) have provided important leads for shikonin pathway discovery, but bulk RNA-seq cannot resolve cell-type or metabolic-state heterogeneity within these tissues. Because known shikonin biosynthetic genes can serve as pathway markers, we applied root single-nucleus RNA-seq to identify the shikonin-associated cell cluster and narrow the candidate space for the missing pathway enzyme.

**Fig. 3.**
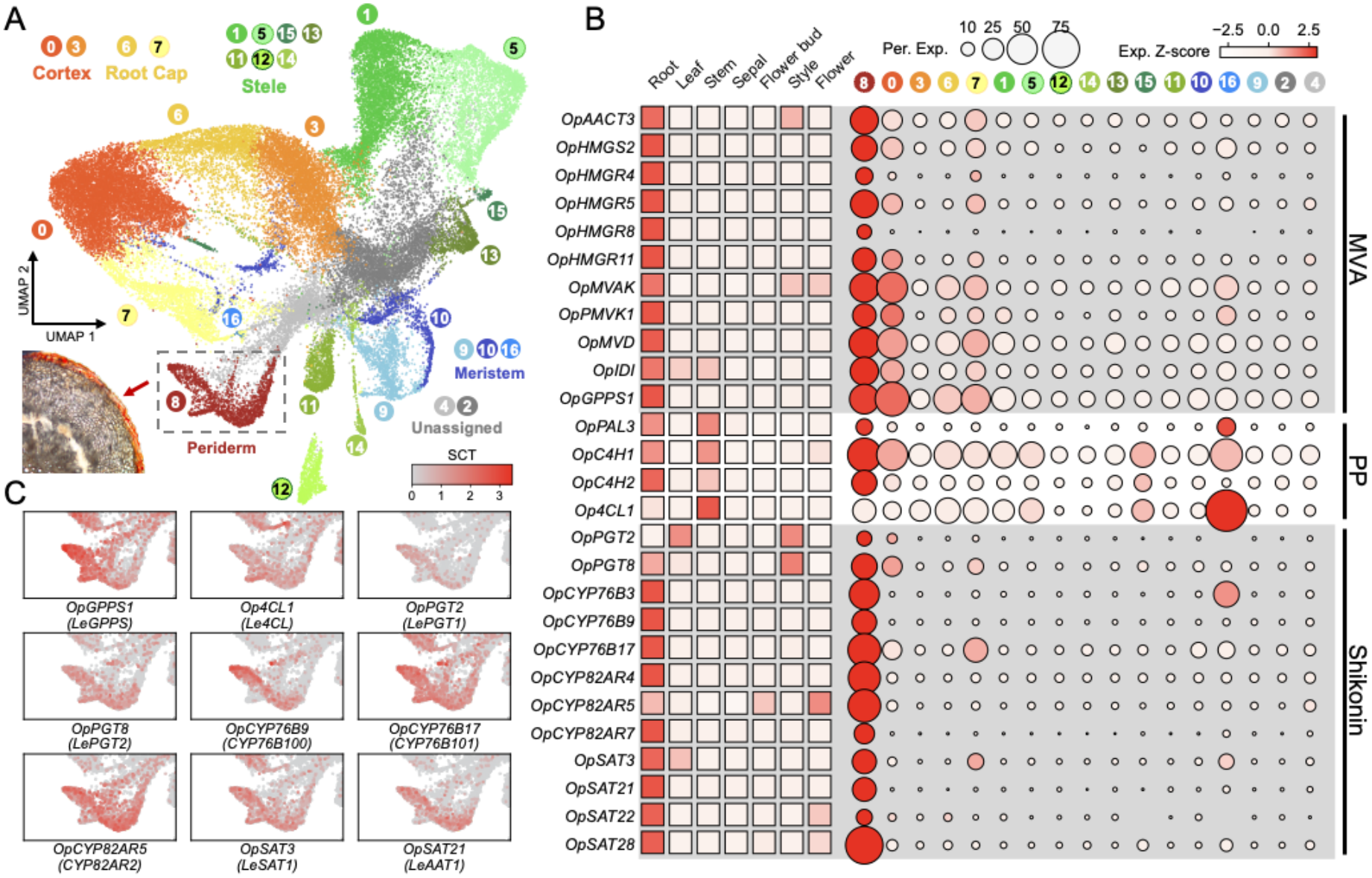
Root single-nucleus transcriptome identifies a periderm-like cell cluster enriched for known shikonin biosynthetic genes. **(A)** UMAP visualization of nuclei from mature *O. paniculata* roots, grouped into 17 clusters. Major cell-type groups are indicated by color. Cluster 8, annotated as a periderm-like cluster, is highlighted with a dashed box. The inset shows shikonin/alkannin accumulation in the outer layer of mature roots. **(B)** Expression profiles of *O. paniculata* homologs of known shikonin-related enzyme families across bulk tissues and root single-nucleus clusters. Bulk RNA-seq expression is shown as square heatmaps; single-nucleus expression is shown as dot plots (dot size, percentage of expressing nuclei; dot color, normalized expression *Z*-score). Genes are grouped by pathway: MVA, phenylpropanoid (PP), and shikonin-specific pathways. Cluster IDs are colored as in (A). **(C)** Close-up views of single-nucleus expression profiles in Cluster 8 for representative *O. paniculata* genes from known shikonin biosynthetic enzyme families (parentheses, previously reported *L. erythrorhizon* homologs). The color scale depicts relative expression in each nucleus.

We performed single-nucleus RNA-seq using mature roots from two biological replicates and obtained 43,758 high-quality nuclei, which were grouped into 17 clusters (Fig. 3A). Clusters were annotated based on the expression of marker-gene homologs from model plants. Cluster 8 contained 1,847 nuclei, representing 4.22% of all high-quality nuclei, and showed the closest similarity to outer root cell types in the reference annotation (Table S5). This cluster did not show specific expression of the primary-root non-hair epidermal markers *WER* and *GL2* (Lee and Schiefelbein, 1999), but was enriched for *WRKY75* (Rishmawi *et al*., 2014), *GL3/EGL3* (Bernhardt *et al*., 2003, 2005), *LTPG1* (Kim *et al*., 2012), and genes associated with outer protective tissues, lipid barriers, and phenylpropanoid metabolism, including *PAL* and *C4H* (and S15-21) (Dixon *et al*., 2002; Vogt, 2010). We therefore annotated Cluster 8 as a periderm-like cell cluster (Fig. 3A).

Expression patterns of known shikonin biosynthetic genes further supported the association of Cluster 8 with shikonin biosynthesis. We curated a list of shikonin-related genes from previous reports and identified their homologous families in Opa (Dataset S4). Except for genes in the methylerythritol phosphate (MEP) pathway and the 4CL family in the PP pathway, 14 known shikonin-related gene families from the MVA, PP, and shikonin-specific pathways contained Opa members that were highly expressed in both roots and Cluster 8 (Fig. 3B; Table S6). Opa homologs of functionally characterized pathway genes, including *CYP76B100/101* (Wang *et al*., 2019; Song *et al*., 2020), *CYP82AR2* (Song *et al*., 2021), *LeSAT1*, and *LeAAT1* (Oshikiri *et al*., 2020, 2024), showed particularly strong enrichment in Cluster 8 (Fig. S24). The degree of Cluster 8 enrichment differed among pathway modules, with shikonin-specific genes showing the strongest enrichment, followed by MVA and PP pathway genes (Fig. 3B). Moreover, known pathway genes showed heterogeneous expression within Cluster 8, suggesting that this cluster contains cells with distinct developmental or metabolic states (Fig. 3C).

We next used expression patterns within Cluster 8 to narrow the candidate space. Pseudobulk differential expression analysis identified 466 Cluster 8-enriched genes (Dataset S3). At the metacell level (see Supplemental Notes), pairwise correlations among known shikonin-related genes were significantly stronger than their correlations with other genes (Figs. 4A, 4B). Correlation analysis within Cluster 8 captured pathway gene coordination more clearly than analysis across the whole root dataset (Figs. S22, S23). We therefore constructed a coexpression network using the 466 Cluster 8-enriched genes across Cluster 8 metacells (see Supplemental Notes). The network resolved eight coexpression modules, including a 117-gene module with the strongest enrichment of known shikonin-related genes. This module contained 22 known shikonin-related genes (18.8% of module genes; Fig. 4C; Dataset S5), including all MVA pathway enzymes represented in our analysis and key PP and shikonin-specific pathway genes such as *PAL*, *PGT*, *CYP76B101*, and *SAT*. We therefore defined this module as the shikonin biosynthetic module. In addition, the module contained 66 enzyme-coding genes assigned Enzyme Commission (EC) numbers, six transcription factors, and 32 transporters, providing a candidate space for additional pathway enzymes, regulators, and transport components.

**Fig. 4.**
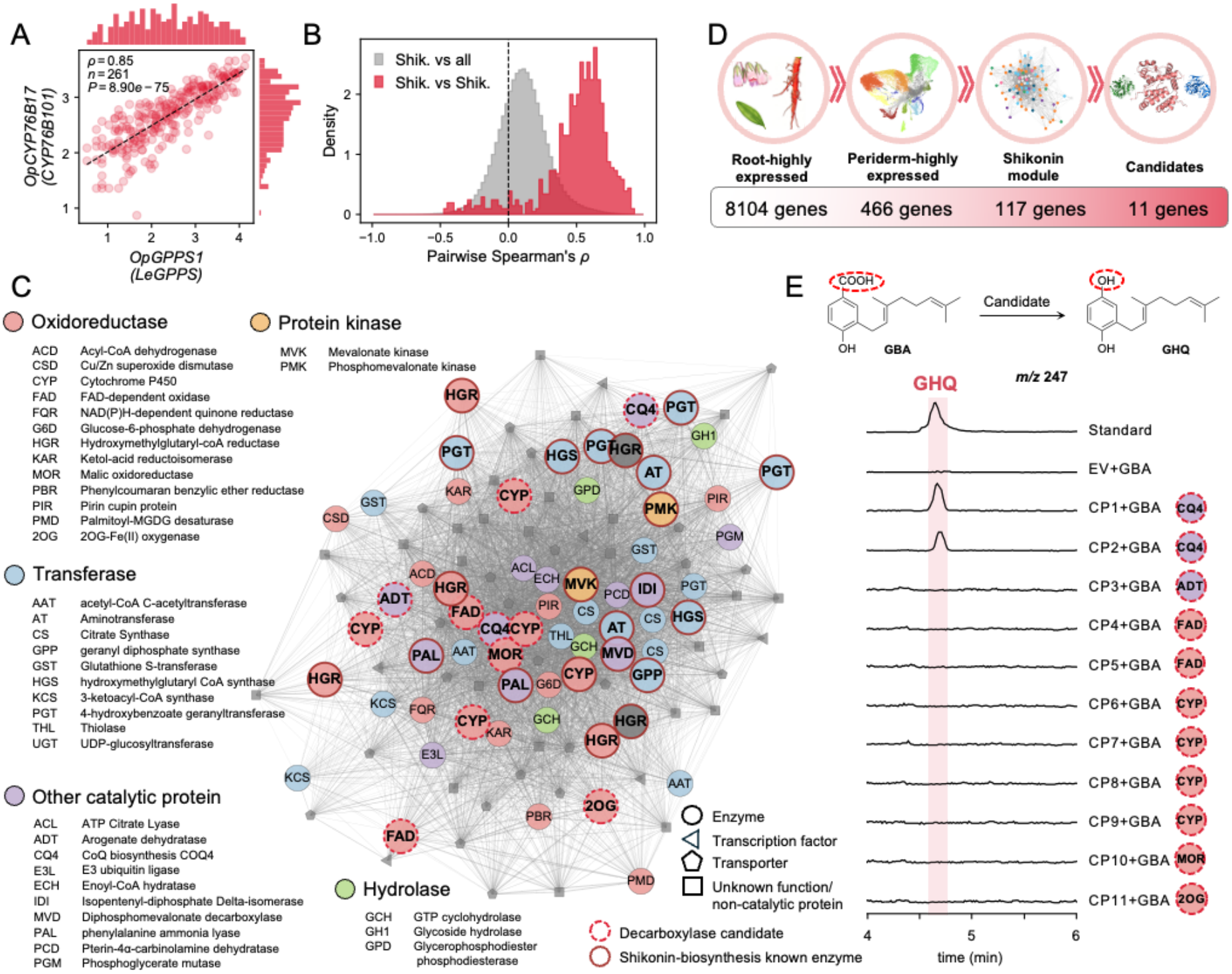
Shikonin coexpression module prioritizes COQ4-like candidates for GBA-to-GHQ conversion. **(A)** Pairwise coexpression between representative known shikonin-related genes across Cluster 8 metacells, represented by *OpGPPS1* and *OpCYP76B17*; full comparisons are shown in Fig. S23. **(B)** Distribution of pairwise Spearman’s ρ values among known shikonin-related genes (red) and between known shikonin-related genes and all other genes (gray) in Cluster 8 metacells. **(C)** Coexpression network of the 117-gene shikonin biosynthetic module. Nodes indicate genes and are shaped by annotation class (circle, enzyme; triangle, transcription factor; pentagon, transporter; square, unknown function/non-catalytic protein). Enzyme nodes are colored by functional categories. Known shikonin-related enzymes are outlined in red, and decarboxylase candidates selected for biochemical screening are outlined with dashed red circles. **(D)** Stepwise candidate prioritization for GBA-to-GHQ enzyme identification, narrowing from root-enriched genes to 11 candidates. **(E)** LC-MS analysis of in vitro assays with recombinant candidate proteins using GBA as the substrate. The empty-vector (EV) reaction was used as the control. The extracted ion chromatogram at m/z 247 corresponds to the [*M*+H]^+^ ion of the product GHQ.

We next used the 117-gene shikonin biosynthetic module to identify enzymes potentially involved in GBA-to-GHQ conversion. Based on functional annotations and manual curation, we identified 82 enzyme-coding genes and prioritized 11 candidates with potential decarboxylation, hydroxylation, or oxidoreductase functions for in vitro testing (Fig. 4D). These candidates included two COQ4-like genes, two FAD-dependent oxidase genes, four cytochrome P450 genes, and single genes encoding an arogenate dehydratase, a malic oxidoreductase, and a 2-oxoglutarate/Fe(II)-dependent oxygenase. All 11 candidates were cloned from Opa root cDNA and heterologously expressed in *Escherichia coli* BL21(DE3). Crude enzyme assays were performed using GBA as the substrate, and LC-MS was used to detect both the possible decarboxylation product GPO and the oxidative decarboxylation product GHQ. Only the two COQ4-like candidates (98.69% amino acid identity) generated a specific peak at *m/z* 247 [*M* + H]⁺ that matched the GHQ standard in retention time and mass spectral features. No corresponding signal was detected in the empty-vector (EV) control or in reactions with the remaining candidates (Figs. 4E, S26). These results implicated COQ4-like proteins in the GBA-to-GHQ conversion.

### Expression and subcellular redeployment of conserved COQ4 activity into shikonin biosynthesis

COQ4 is a conserved eukaryotic protein required for coenzyme Q biosynthesis and has been proposed to participate directly in C1 modification (Pelosi *et al*., 2024; Nicoll *et al*., 2024). Given that only COQ4-like candidates showed activity in the initial GBA-to-GHQ screening, we further investigated the evolutionary history and functional diversification of the COQ4 family in Opa and related Boraginales species. Copy-number analysis across angiosperms showed that most species contain a single COQ4 copy, with only limited expansion in a few lineages (Table S7). In contrast, all five sampled Boraginales species contained multiple COQ4 family members, with an average copy number of 7.8, markedly higher than that observed in other angiosperm orders (Fig. 5A). These results indicate that the COQ4 family underwent lineage-specific expansion in Boraginales, providing genetic material for subsequent functional diversification.

**Fig. 5.**
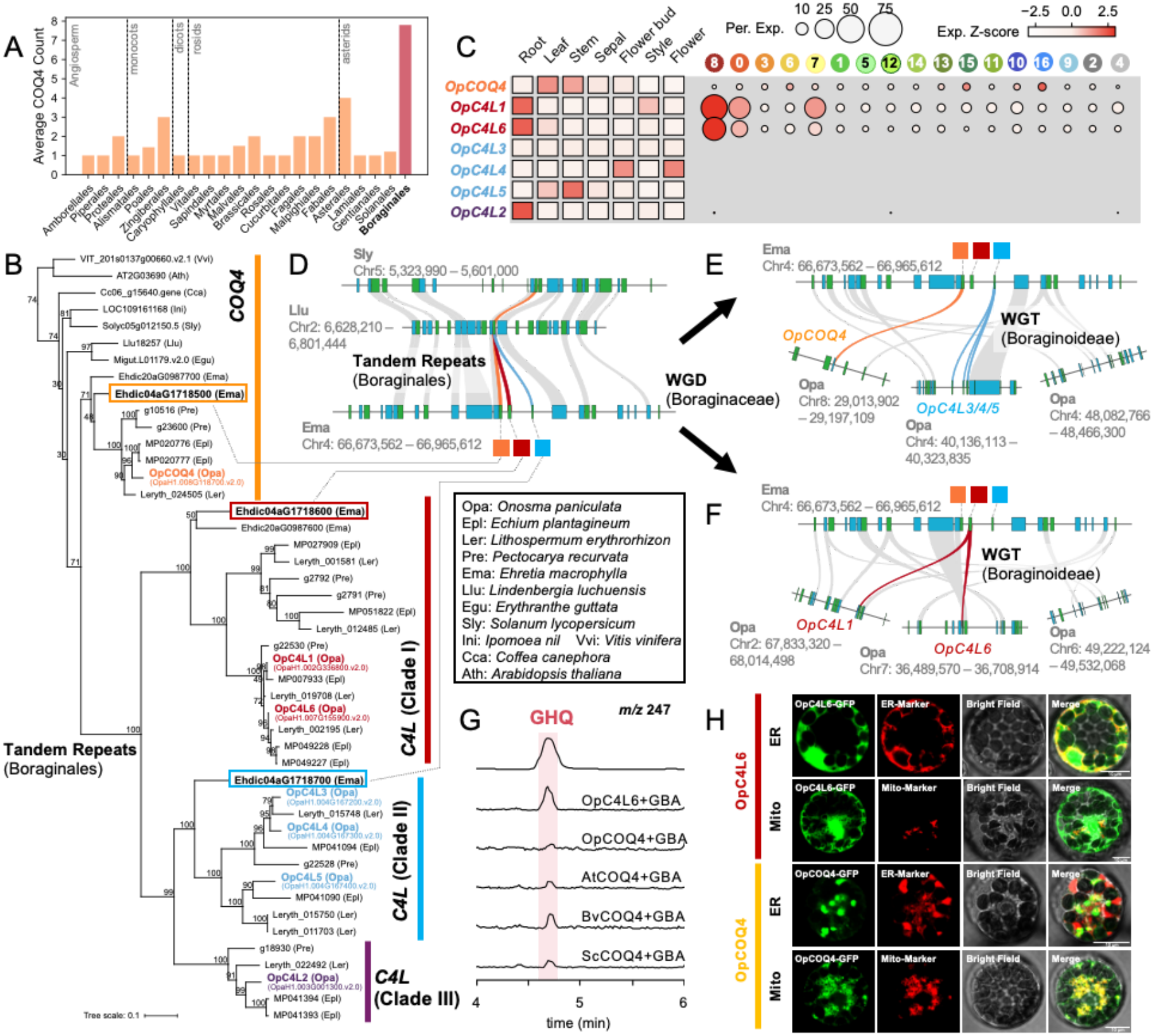
Repeated *COQ4* duplications enabled spatiotemporal redeployment from primary metabolism to shikonin biosynthesis. **(A)** Average *COQ4* family copy numbers across representative angiosperm orders. Boraginales is highlighted in red. **(B)** Maximum-likelihood phylogeny of the *COQ4* family from Boraginales and related species (species abbreviations listed in inset; node values, bootstrap support). The conserved *COQ4* clade and *C4L* clades I/II/III are indicated. *O. paniculata* genes are labeled with assigned names and clade-specific colors; *E. macrophylla* genes from the tandemly repeated *COQ4*/*C4L* locus are boxed with corresponding clade colors. **(C)** Expression profiles of *O. paniculata COQ4*/*C4L* genes in bulk tissues and root single-nucleus clusters. Bulk RNA-seq expression is shown as square heatmaps; single-nucleus expression is shown as dot plots (cluster IDs as in Fig. 3; dot size, percentage of expressing nuclei; dot color, normalized expression *Z*-score). (D-F) Microsynteny of *COQ4*/*C4L* loci in selected Boraginales and related species. Chromosomal segments are labeled by species abbreviation and genomic coordinates. Gene positions and orientations are shown along each segment (blue, forward strand; green, reverse strand); *COQ4*/*C4L* genes are colored by phylogenetic clade, and gray ribbons indicate collinear gene pairs. Duplication events are marked on the Fig. (Tandem Repeats, WGD, and WGT; parentheses, phylogenetic placement). **(D)** Microsynteny among Sly, Llu, and Ema, with three adjacent Ema *COQ4*/*C4L* copies corresponding to the conserved *COQ4* clade, *C4L* clade I, and *C4L* clade II. **(E, F)** Two *COQ4*/*C4L*-containing region sets associated with the Boraginaceae WGD and Boraginoideae WGT. The Opa regions shown retain *OpCOQ4* and *OpC4L3*/*4*/*5* in (E), and *OpC4L1* and *OpC4L6* in (F). **(G)** LC-MS analysis of in vitro assays performed with OpC4L6 and conserved COQ4 proteins using GBA as the substrate. OpC4L6 and OpCOQ4 are from *Onosma paniculata*, AtCOQ4 from *Arabidopsis thaliana*, BvCOQ4 from *Boreostereum vibrans*, and ScCOQ4 from *Saccharomyces cerevisiae*. **(H)** Subcellular localization of OpC4L6 and OpCOQ4 in Arabidopsis protoplasts.

Phylogenetic analysis revealed lineage-specific diversification of the Boraginales COQ4 family into a conserved COQ4 clade and a Boraginales-specific COQ4-like (C4L) clade (Fig. 5B). The conserved clade clustered with COQ4 proteins from non-Boraginales species and contained a single Opa gene (*OpCOQ4*), whereas the C4L clade contained six Opa genes (*OpC4L1*-*6*) and showed substantially longer branches. The C4L clade was further divided into three subclades, with the shikonin-associated genes *OpC4L1* and *OpC4L6* belonging to C4L Clade I. Expression patterns supported functional divergence between these clades: *OpCOQ4* showed low and ubiquitous expression across tissues and root cell clusters, consistent with a role in coenzyme Q primary metabolism, whereas *OpC4L1* and *OpC4L6* were root-enriched and preferentially expressed in the periderm-like cell cluster (Fig. 5C). Microsynteny analysis suggested that C4L Clades I and II originated from an ancestral tandem duplication near the conserved *COQ4* locus in Boraginales. Consistently, Ema chromosome 4 retains adjacent *COQ4*, C4L Clade I, and C4L Clade II members, despite their divergence into distinct phylogenetic clades (Fig. 5D), and a similar gene arrangement was observed in Pre (Fig. S27). In Opa, subsequent WGD/WGT events and gene losses further reshaped COQ4 family composition, with different syntenic regions retaining distinct ancestral copies (Figs. 5E, 5F). *OpC4L1* and *OpC4L6* represent retained C4L Clade I copies following the Boraginoideae WGT. In addition, C4L Clade III is restricted to Boraginaceae and lacks clear syntenic relationships with other C4L loci, suggesting an independent expansion event.

We next compared the catalytic activities of COQ4 proteins from the conserved clade, the C4L clade, and other eukaryotic lineages to determine whether C4L functionalization involved the emergence of a new enzymatic activity. We expressed the conserved Opa member OpCOQ4, the shikonin-associated member OpC4L6, and COQ4 proteins from *Arabidopsis thaliana* (AtCOQ4), *Boreostereum vibrans* (BvCOQ4), and *Saccharomyces cerevisiae* (ScCOQ4) in *E. coli* and performed crude enzyme assays using GBA as the substrate. All tested proteins catalyzed the formation of the oxidative decarboxylation product GHQ (Fig. 5G), indicating that GBA-to-GHQ conversion is not a newly evolved activity of the C4L clade but rather a conserved catalytic capacity of the COQ4 family. Product levels varied among reactions, with OpCOQ4 showing lower activity, potentially due to differences in protein abundance or solubility in the heterologous system (Fig. S28). Subcellular localization further revealed functional divergence between OpCOQ4 and OpC4L6. OpCOQ4 colocalized with a mitochondrial marker, consistent with its expected role in coenzyme Q biosynthesis, whereas OpC4L6 predominantly colocalized with an ER marker (Figs. 5H, S29). This relocation is metabolically relevant because both the upstream GBA-producing enzyme PGT and the downstream hydroxylation enzyme CYP76B74 in the shikonin pathway are associated with the ER (Wang *et al*., 2019, 2023b). Together, these results indicate that C4L functionalization occurred primarily through changes in expression and subcellular localization rather than acquisition of a new catalytic activity. Conserved COQ4 oxidative decarboxylation capacity was thereby redeployed from mitochondrial primary metabolism into an ER-associated secondary metabolic environment for shikonin biosynthesis.

### OpC4L catalyzes one-step oxidative decarboxylation of GBA to GHQ without GPO as a free intermediate

Whether COQ4-mediated C1 modification in eukaryotic coenzyme Q biosynthesis proceeds through a one-step oxidative decarboxylation or a two-step process involving a free intermediate remains controversial (Fig. S2) (Pelosi *et al*., 2024; Nicoll *et al*., 2024). A similar mechanistic question exists for GBA-to-GHQ conversion in shikonin biosynthesis, where GHQ formation may occur either through direct oxidative decarboxylation or through a pathway involving the decarboxylation product GPO as a free intermediate (Fig. 1A). Therefore, in our initial candidate screening, we monitored both GHQ and GPO formation. Although OpC4L6 reactions produced abundant GHQ, trace amounts of GPO were also detected (Fig. S26), prompting further investigation into the role of GPO in this reaction.

We first performed parallel time-course analyses of reactions containing OpC4L6 (used as the representative enzyme for mechanistic analyses, hereafter OpC4L) crude enzyme extracts or the EV control. In the OpC4L reaction, both GHQ and GPO accumulated over time, although GPO increased more slowly than GHQ (Figs. 6A, S30). In the EV control, GHQ remained undetectable, whereas GPO became detectable after 8 h and continued to accumulate over time (Figs. 6A, S30). These results suggest that the *E. coli* crude-extract contains endogenous background activity capable of converting GBA to GPO. In *E. coli* ubiquinone biosynthesis, C1 modification proceeds through separate decarboxylation and hydroxylation steps, with UbiD/UbiX mediating the decarboxylation of aromatic carboxylic acids (White *et al*., 2015; Marshall *et al*., 2017). Therefore, the GPO detected in the EV control likely resulted from UbiD/UbiX or other endogenous decarboxylase activity. The presence of GPO in crude enzyme assays alone cannot be taken as evidence for a two-step OpC4L-catalyzed mechanism.

**Fig. 6.**
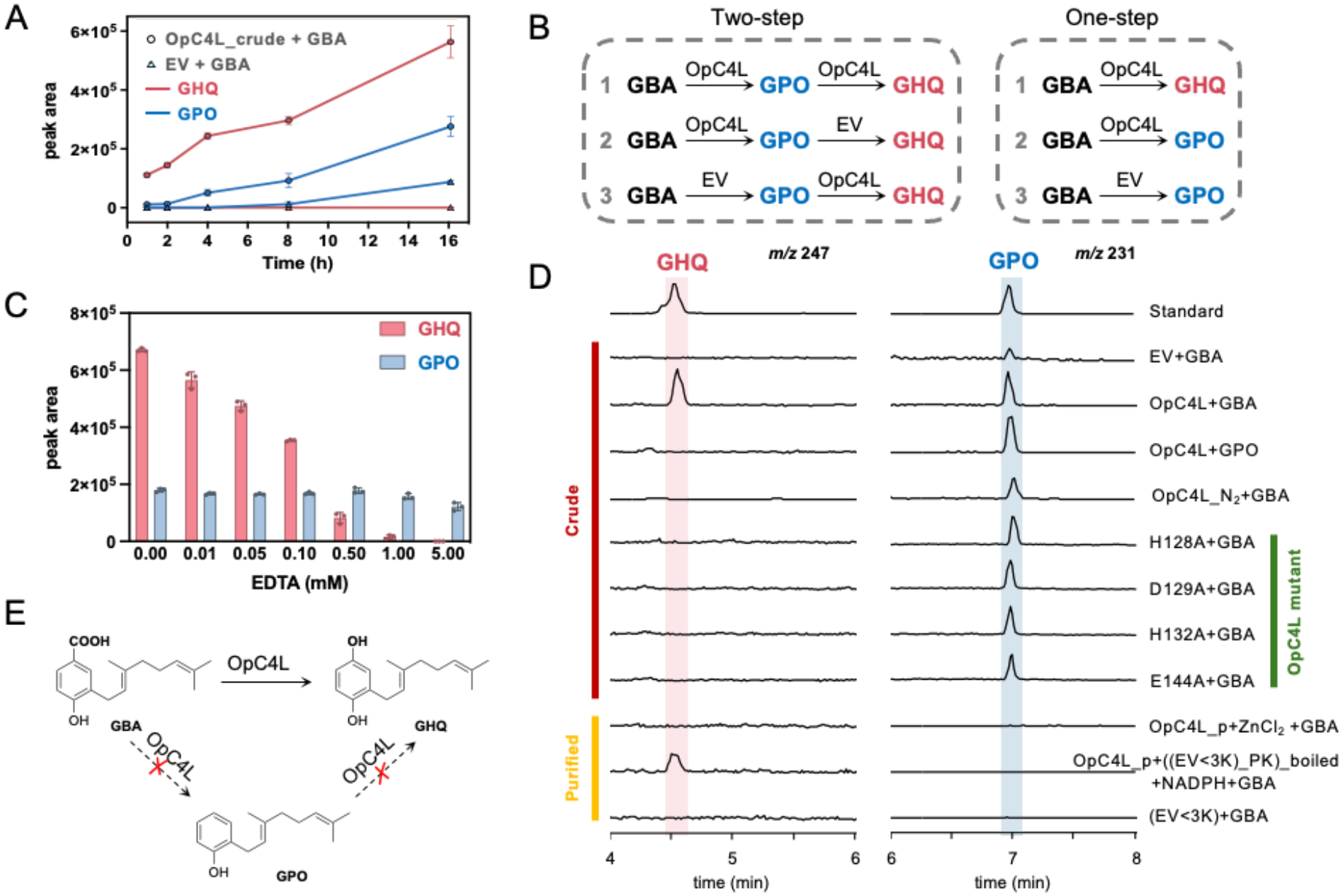
Biochemical characterization of OpC4L expressed in *E. coli* as a soluble protein. **(A)** Time-course analysis of products formed in OpC4L crude enzyme extracts and EV control reactions. **(B)** One-step and two-step models for the conversion of GBA to GHQ. **(C)** Effects of different EDTA concentrations on the production of GHQ and GPO. **(D)** LC-MS analysis of the in vitro activities of OpC4L and its mutants using crude enzyme extracts and purified proteins, with crude extracts from empty-vector (EV) *E. coli* cells as the control. The extracted ion chromatogram at m/z 247 corresponds to [*M+*H]^+^ of GHQ; m/z 231 corresponds to [*M+*H]^+^ of GPO. OpC4L_p, purified OpC4L; EV<3K, the <3 kDa fraction of EV; ((EV<3K)_PK)_boiled, the <3 kDa fraction of EV after Proteinase K(PK) treatment followed by boiling. **(E)** Proposed reaction scheme of OpC4L.

Based on these observations, we proposed two alternative models for GBA-to-GHQ conversion (Fig. 6B). In the two-step model, GPO acts as a free intermediate. GBA is first converted to GPO by OpC4L or endogenous *E. coli* decarboxylases, and GPO is then hydroxylated to GHQ by OpC4L or other components in the crude-extract system. In the one-step model, OpC4L directly converts GBA to GHQ, whereas GPO detected in crude enzyme assays either arises entirely from endogenous *E. coli* decarboxylase activity or is formed as a by-product of OpC4L catalysis.

To distinguish between the two models, we first tested whether OpC4L could use GPO as a substrate. Incubation of GPO with OpC4L crude enzyme extracts did not produce detectable GHQ (Fig. 6D), indicating that free GPO was not converted to GHQ by OpC4L or endogenous *E. coli* enzymes. These results rule out the two-step model in which GPO is released as a free intermediate before GHQ formation.

We next examined whether the formation of GHQ and GPO depended on the predicted metal-binding catalytic center of OpC4L. OpC4L, together with OpCOQ4, AtCOQ4, BvCOQ4, and ScCOQ4, contains a conserved Zn-binding motif (HD-xx-H-(x)_11_-E) (Fig. S31). Based on structural modeling, we mutated residues predicted to participate in Zn²⁺ coordination, including His128, Asp129, His132, and Glu144. All tested mutations abolished OpC4L-mediated GHQ formation, whereas GPO production was unaffected (Figs. 6D, S33). Consistently, EDTA treatment progressively reduced GHQ formation to undetectable levels, while having little effect on GPO accumulation (Fig. 6C). These results indicate that GHQ formation requires the conserved metal-dependent catalytic activity of OpC4L, whereas GPO formation does not.

We further investigated the oxygen dependence of OpC4L catalysis and the source of the oxygen atom incorporated into GHQ. OpC4L failed to generate GHQ under anaerobic conditions. Isotope-labeling experiments showed that GHQ incorporated a single ^18^O atom when ^18^O_2_ was supplied, but no ^18^O incorporation when H_2_^18^O was used. Together, these findings establish O_2_ as the oxygen source for OpC4L-catalyzed GHQ formation (Figs. 6D, S35).

Because endogenous activities in *E. coli* crude-extract system could affect these assays, we next tested purified OpC4L. Purified OpC4L supplemented with a range of metal ions failed to restore GHQ formation (Fig. 6D), suggesting that additional cofactors in the crude extracts may be required. To provide potential low-molecular-weight factors while excluding UbiD (55.6 kDa) and UbiX (20.7 kDa) involved in *E. coli* ubiquinone biosynthesis, we prepared a <3 kDa fraction from EV lysates. The EV<3 kDa fraction alone did not convert GBA to either GPO or GHQ, whereas supplementation of purified OpC4L with this fraction restored GHQ formation without detectable GPO production (Figs. 6D, S37). Moreover, the EV<3 kDa fraction retained its restorative activity after proteinase K treatment followed by boiling. These results show that purified OpC4L, in the presence of one or more low-molecular-weight factors from *E. coli*, directly catalyzes the oxidative decarboxylation of GBA to GHQ without releasing GPO as a free intermediate.

Taken together, these biochemical and isotope-labeling results demonstrate that OpC4L is a metal-dependent enzyme that uses GBA and O_2_ as substrates to produce GHQ. In contrast, GPO formation is independent of OpC4L, and assays with purified OpC4L further support that GPO is not released as a free intermediate. Collectively, our results support the conclusion that OpC4L converts GBA to GHQ through a one-step oxidative decarboxylation.

## Discussion

Shikonin and its derivatives are important medicinal hydroquinone meroterpenoids accumulated in the roots of Boraginaceae plants. However, the enzymatic basis of GBA-to-GHQ conversion, a key step in shikonin scaffold formation involving both decarboxylation and aromatic hydroxylation, has remained unresolved. In this study, we identify the COQ4-like enzyme OpC4L as the missing catalyst and demonstrate that it converts GBA to GHQ through an O_2_-dependent one-step oxidative decarboxylation. Our findings complete a key step in shikonin biosynthesis and reveal how a conserved primary metabolic enzyme family can be redeployed into secondary metabolism, providing a biochemical system to COQ4-associated catalytic functions outside the native coenzyme Q biosynthetic complex.

### Cell-type-resolved transcriptomics accelerates biosynthetic pathway discovery in non-model plants

Plant secondary metabolism often shows strong lineage- and cell-type-specific patterns. Thus, pathway identification in non-model plants often relies on a clear understanding of the cellular background of metabolite production. Among shikonin-producing plants, *L. erythrorhizon* has been one of the most extensively studied systems, with rich bulk transcriptomic resources across tissues, culture systems, and experimental conditions (Wu et al., 2017; Wang *et al*., 2019, 2023b; Auber et al., 2020; Suttiyut et al., 2022). Integration of these datasets has successfully recovered pathway-associated coexpression networks and proposed new candidate genes (Suttiyut et al., 2022). However, bulk transcriptomes combine heterogeneous cell types and metabolic states, and known shikonin pathway genes do not necessarily converge into a single coexpression module (Suttiyut et al., 2022). Consequently, reconstruction of pathway-associated networks may require integrating overlapping modules, reflecting the limited resolution of bulk datasets for cell-type-restricted metabolic pathways.

In contrast, for *O. paniculata*, a species with relatively limited prior knowledge, we show that single-nucleus transcriptomics can directly identify the cell types involved in shikonin biosynthesis. Using only mature roots, the major shikonin-accumulating organ, we identified a periderm-like cell cluster enriched for known pathway genes and constructed a cell-type-specific coexpression network that identified a coherent shikonin biosynthetic module enriched for known pathway components. This module provided a focused and reliably candidate space for OpC4L discovery and functional validation. Together, these results demonstrate that cell-type-resolved transcriptomics provides an efficient framework for biosynthetic pathway discovery in non-model plants, enabling pathway-associated modules to be identified and candidate genes to be prioritized with high confidence within the relevant cell types.

### Shikonin pathway evolution reflects stepwise assembly and metabolic redeployment

Comparative genomic analyses across Boraginaceae and related lineages suggest that shikonin pathway evolution involved stepwise assembly of existing genetic components rather than a single evolutionary innovation. Recurrent genome duplications in Boraginaceae and Boraginoideae provided opportunities for gene retention and functional divergence, whereas local duplication, gene insertion, and clustering further reshaped the genomic organization and regulatory relationships of pathway-related genes. The *CYP82AR*-*SAT*/*AAT* gene cluster illustrates how specialized metabolic functions can be assembled through local genomic rearrangement and coordinated expression. This cluster appears to have gradually emerged in Boraginaceae and, in *O. paniculata*, its constituent genes show coordinated root expression, suggesting that locally organized gene clusters can facilitate the integration of downstream modification steps into a shared metabolic program.

The evolution of the *COQ4*/*C4L* family provides an example of metabolic redeployment through changes in expression and subcellular localization. The *C4L* lineage likely originated from a tandem duplication near the conserved *COQ4* locus, followed by subsequent WGD/WGT events that expanded opportunities for copy retention and diversification. Because conserved COQ4 proteins from *O. paniculata* and other eukaryotic lineages retain GBA-to-GHQ catalytic activity, recruitment of *C4L* into shikonin biosynthesis did not require the emergence of a new catalytic function. Instead, changes in expression pattern and subcellular localization appear to have enabled pathway integration. Expression of OpC4L1 and OpC4L6 became enriched in root periderm-like cells, and OpC4L6 was further acquired ER localization, placing this conserved catalytic activity within the same subcellular environment as ER-associated upstream and downstream shikonin biosynthetic reactions (Wang *et al*., 2019, 2023b). Together, these findings indicate that shikonin pathway evolution was shaped by the combined effects of genome restructuring, regulatory rewiring, and remodeling of cellular metabolic environments.

### OpC4L supports an oxygen-dependent one-step oxidative decarboxylation model

The conversion of GBA to GHQ involves decarboxylation and aromatic hydroxylation, raising the question of whether these transformations are coupled within a single catalytic event or proceed through a free decarboxylated intermediate (Widhalm and Rhodes, 2016). A similar question has emerged for C1 modification in eukaryotic coenzyme Q biosynthesis (Aussel *et al*., 2014; Stefely and Pagliarini, 2017). Although recent studies have established a role for COQ4 in this reaction, different experimental systems have supported distinct models. Pelosi et al. (2024) provided primarily in vivo evidence from COQ4-deficient human cells and heterologous bacterial systems, supporting a one-step oxidative decarboxylation model. However, because the activity could not be reproduced with purified COQ4, the one-step model remained supported mainly by evidence obtained in complex cellular environments. By contrast, Nicoll et al. (2024) provided direct in vitro evidence from a reconstituted animal coenzyme Q biosynthetic pathway, supporting a two-step model in which COQ4 catalyzes Zn²⁺-dependent decarboxylation and COQ6 subsequently hydroxylates the free decarboxylated product. These different outcomes may reflect variations in experimental conditions and the use of native versus reconstructed proteins. A particularly notable difference lies in substrate structure. Nicoll et al. used a vanillate-like substrate that had already undergone C5 hydroxylation and O-methylation, whereas the cellular systems examined by Pelosi et al. acted on prenylated p-hydroxybenzoate precursors. Thus, the contrasting conclusions may also reflect substrate-dependent differences in COQ4 activity.

In our study, the prenylated *p*-hydroxybenzoate substrate GBA underwent the same one-step reaction proposed by Pelosi et al. The consistent results from coenzyme Q biosynthesis and shikonin biosynthesis provide independent support for this model. Our purified assays with a naturally occurring COQ4-family protein further extend the evidence beyond the cellular and genetic studies of Pelosi et al. Together, these findings demonstrate that COQ4-family proteins can catalyze one-step oxidative decarboxylation.

Our findings may also provide insight into the debated order of aromatic-ring modifications in eukaryotic coenzyme Q biosynthesis (Ozeir *et al*., 2011; Stefely & Pagliarini, 2017; Acosta Lopez *et al*., 2019). The conventional pathway generally places COQ6-mediated C5 hydroxylation and subsequent COQ3-mediated O-methylation before C1 decarboxylation and hydroxylation (Fig. S2) (Ozeir *et al*., 2011; Stefely and Pagliarini, 2017). However, the accumulation of polyprenyl-hydroquinone in COQ6-deficient human and yeast cells indicates that C1 decarboxylation and hydroxylation can occur before C5 hydroxylation (Ozeir *et al*., 2011; Acosta Lopez *et al*., 2019). In the shikonin pathway, OpC4L acts on the similar unmodified prenylated p-hydroxybenzoate substrate GBA, supporting the possibility that COQ4 may likewise directly catalyze C1 oxidative decarboxylation precedes later ring modifications. Nevertheless, the shikonin pathway provides only an independent biochemical reference and does not directly establish the actual order of reactions in coenzyme Q biosynthesis.

OpC4L provides a simpler and more experimentally tractable system for studying the oxidative decarboxylation activity of COQ4-like proteins. Mitochondrial COQ4 functions within the multisubunit COQ complex, making its catalytic activity difficult to study independently. In contrast, OpC4L operates in an ER-associated secondary metabolic pathway and does not appear to depend on stable association with other COQ proteins. It also shows good expression and solubility in heterologous systems, enabling sufficient soluble protein to be obtained for biochemical and mechanistic analyses. Compared with the long-chain polyprenylated substrates of coenzyme Q biosynthesis, GBA is easier to use in enzyme assays and product detection. OpC4L therefore offers a useful biochemical model for investigating COQ4-like catalysis outside the native mitochondrial COQ complex.

### Limitations and Future Perspectives

Direct genetic validation of OpC4L function in planta is also lacking. Its expression pattern, coexpression with known pathway genes, and ER localization strongly support its role in shikonin biosynthesis, but these observations do not replace genetic evidence. A stable transformation system has not yet been established for *O. paniculata*. Transformation has been reported in the related species *L. erythrorhizon*, but both species contain expanded COQ4-like families with highly similar paralogs. This makes gene-specific manipulation difficult and may also lead to functional redundancy. Future studies using multiplex gene editing or family-wide gene silencing will be needed to test OpC4L function directly in shikonin-producing plants.

Although our results define the overall reaction model, the molecular mechanism of OpC4L catalysis remains to be fully resolved. Purified OpC4L could not be activated by metal supplementation alone, whereas addition of a heat- and protease-resistant <3 kDa fraction from empty-vector lysates restored GHQ production. This observation indicates that OpC4L activity requires additional low-molecular-weight components beyond a simple metal-dependent catalytic center. Because the active fraction was derived from host cells lacking OpC4L and was resistant to protein degradation, it is unlikely to represent a proteinaceous cofactor. Together with previous observations that COQ4 homologs can support oxidative decarboxylation in heterologous systems (Pelosi *et al*., 2024; Nicoll *et al*., 2024), these low-molecular-weight components may represent broadly conserved cellular metabolites or redox-active molecules rather than species-specific factors. The enhancement of activity by NADPH further suggests a possible role in electron transfer or oxygen activation. Identifying these supporting components will be important for understanding how COQ4-like proteins coordinate metal center, small molecules, and O_2_ to achieve oxidative decarboxylation. Future work will therefore focus on identifying and characterizing the unknown cofactors present in the <3 kDa fraction.

## Supporting information

Shikonin_OpC4L_SI

## Acknowledgments

We thank Professor Ying Zeng for invaluable scientific guidance; Mr. Haoxian Chen for assistance in locating wild populations of *Onosma paniculata* and collecting seeds; Professor Xiao Liang for providing the synthetic compounds used in this study; and Dr. Canrong Ma, Dr. Mou Zhang, and Tianyin Zheng for assistance with seed germination and plant cultivation. We also acknowledge the Scientific Data Center of the Kunming Institute of Botany for providing computational resources. This work was supported by the National Natural Science Foundation of China (32300236), the Yunnan Revitalization Talent Support Program ’Young Talent’ Project (XDYC-QNRC-2024-543, XDYC-QNRC-2022-0201), the National Key R&D Program of China (2024YFF1307402), and the Agricultural Industry Integration Development Projects (GZFCG2026-31239).

## Competing interests

The authors declare no competing interests.

## Author Contributions

K-NF, YX, and HG conceived and designed the study. YX, ZS, and YL performed the data analyses. K-NF, YZ, and HG isolated nuclei from *Onosma paniculata* roots for single-nucleus RNA sequencing. K-NF, PW, YC, and CZ performed the biochemical assays. K-NF and YX wrote the manuscript. All authors reviewed and approved the final manuscript.

## Data availability

The raw sequencing data generated in this study, including PacBio HiFi, Hi-C, full-length transcriptome, bulk RNA-seq, and single-nucleus RNA-seq data, have been deposited in the National Genomics Data Center under BioProject PRJCA065003, with individual accession numbers listed in Table S3. The haplotype-resolved genome assemblies and annotations have been deposited in the Genome Warehouse under BioProject PRJCA069420, with accession numbers GWHJNIO00000000.1 for haplotype 1 and GWHJNIP00000000.1 for haplotype 2, and are publicly accessible at https://ngdc.cncb.ac.cn/gwh.

## Supporting Information

**Fig. S1** Overview of the complete shikonin biosynthetic pathway.

**Fig. S2** Proposed models for C1 modification in the eukaryotic CoQ biosynthetic pathway.

**Fig. S3** Field and greenhouse-grown materials of *O. paniculata*.

**Fig. S4** Genome survey analysis of *O. paniculata* using 17-mer frequency distribution.

**Fig. S5** Contig-level filtering of haplotype assemblies using GC content, short-read depth, organelle similarity, and Hi-C contact density.

**Fig. S6** Hi-C contact map of the *O. paniculata*..

**Fig. S7** Inferred paleopolyploidization events in *O. paniculata* and selected representative plant lineages.

**Fig. S8** Collinearity dot plot between *O. paniculata* and *Lithospermum erythrorhizon*.

**Fig. S9** Collinearity dot plot between *O. paniculata* and *Echium plantagineum*.

**Fig. S10** Collinearity dot plot between *O. paniculata* and *Pectocarya recurvata*.

**Fig. S11** Collinearity dot plot between *O. paniculata* and *Ehretia macrophylla*.

**Fig. S12** Collinearity dot plot between *O. paniculata* and *Coffea canephora*.

**Fig. S13** UMAP visualization of sample mixing between two root single-nucleus RNA-seq replicates before anchor-based integration.

**Fig. S14** Clustree analysis of root single-nucleus clustering across resolutions.

**Fig. S15** Phylogenetic relationship and expression pattern of the *WER* orthogroup.

**Fig. S16** Phylogenetic relationship and expression pattern of the *GL2* orthogroup.

**Fig. S17** Phylogenetic relationship and expression pattern of the *GL3*/*EGL3* orthogroup.

**Fig. S18** Phylogenetic relationship and expression pattern of the *WRKY75* orthogroup.

**Fig. S19** Phylogenetic relationship and expression pattern of the *C4H* orthogroup.

**Fig. S20** Phylogenetic relationship and expression pattern of the *PAL* orthogroup.

**Fig. S21** Phylogenetic relationship and expression pattern of the *LTPG1* orthogroup.

**Fig. S22** Pairwise expression correlations among known and candidate shikonin biosynthetic genes across root metacells.

**Fig. S23** Pairwise expression correlations among known and candidate shikonin biosynthetic genes in Cluster 8 metacells.

**Fig. S24** UMAP visualization of selected shikonin biosynthesis-related genes in *O. paniculata* root single-nucleus RNA-seq data.

**Fig. S25** SDS-PAGE analysis of heterologously expressed recombinant candidate proteins.

**Fig. S26** LC-MS analysis of reactions of candidate proteins with GBA.

**Fig. S27** Microsynteny of COQ4/C4L loci in *Pectocarya recurvata*.

**Fig. S28** SDS-PAGE analysis of heterologously expressed recombinant OpC4L6, OpCOQ4, AtCOQ4, BvCOQ4, and ScCOQ4 proteins.

**Fig. S29** Subcellular localization of OpC4L6 and OpCOQ4 in *Nicotiana bethamiana* leaves.

**Fig. S30** Time-course LC-MS analysis of GBA conversion catalyzed by OpC4L crude lysate and empty-vector control (EV).

**Fig. S31** Sequence alignment of OpC4L with OpCOQ4, AtCOQ4, BvCOQ4 and ScCOQ4.

**Fig. S32** SDS-PAGE analysis of heterologously expressed recombinant OpC4L mutant proteins.

**Fig. S33** In vitro enzyme assays of OpC4L wild type (WT) and its mutants.

**Fig. S34** LC-MS analysis of mass changes following the conversion of GBA to GPO under different isotope-labeling conditions.

**Fig. S35** LC-MS analysis of mass changes following the conversion of GBA to GHQ under different isotope-labeling conditions.

**Fig. S36** SDS-PAGE analysis of recombinant OpC4L purification and tag removal.

**Fig. S37** LC-MS analysis of the in vitro activity of purified OpC4L.

**Fig. S38** ^1^H-NMR spectrum (600 MHz, CDCl_3_) of GBA.

**Fig. S39** ^1^H-NMR spectrum (600 MHz, CDCl_3_) of GHQ.

**Fig. S40** ^1^H-NMR spectrum (600 MHz, CDCl_3_) of GPO.

**Table S1** Flow cytometry-based genome size estimation of *O. paniculata*.

**Table S2** Summary statistics and BUSCO assessment of *O. paniculata* genome assemblies.

**Table S3** Summary of sequencing data generated in this study.

**Table S4** Summary of Cell Ranger processing metrics for root single-nucleus RNA-seq samples.

**Table S5** Arabidopsis marker enrichment used for *O. paniculata* root cluster annotation.

**Table S6** Known shikonin biosynthetic gene families in *O. paniculata*.

**Table S7** Copy number of the COQ4 gene family across representative species.

**Table S8** Primers for cloning OpC4L candidates.

**Table S9** Primers for cloning COQ4 family proteins identified in this study.

**Table S10** Primers for cloning OpC4L mutants.

**Table S11** Primers for construction of OpC4L and OpCOQ4 expression vectors.

## Notes

### Competing Interest Statement

The authors have declared no competing interest.

