## Supplementary material for "A COQ4-like enzyme catalyzes one-step oxidative decarboxylation in shikonin biosynthesis": Shikonin_OpC4L_SI

* Corresponding authors: Han Guo (guohan@mail.kib.ac.cn); Ke-Na Feng (fengkena@mail.kib.ac.cn)

### Contents



- **Contents** ... **2**
- **Supplemental Notes** ... **3**
  - Plant materials ... 3
  - Genome size estimation ... 3
  - Genome assembly ... 4
  - Genome annotation ... 5
  - Comparative genomic analysis and paleopolyploidization inference ... 6
  - Bulk RNA-seq Processing ... 9
  - Single-nucleus RNA-seq Processing ... 10
  - Identification of Shikonin Biosynthetic Module ... 15
  - Gene cloning and plasmid construction ... 16
  - Heterologous expression and enzyme activity assays of candidate oxidative decarboxylases, COQ4 orthologs, and OpC4L mutants in E. coli ... 17
  - Subcellular localization of OpC4L and OpCOQ4 ... 17
  - Purification of OpC4L ... 18
  - Enzyme assays of OpC4L ... 19
  - LC-MS analysis ... 20
  - Chemical synthesis ... 21
- **Supplemental information References** ... **22**
- **Supplemental Figures** ... **26**
- **Supplemental Tables** ... **71**
- **Datasets (separate file)** ... **85**

### Supplemental Notes

#### Plant materials

*Onosma paniculata* plant materials and seeds were collected from Huize County, Yunnan, China. Wild plant tissues were used for genome survey sequencing, PacBio HiFi genome sequencing and bulk RNA-seq. Seeds were germinated at 25 °C under a 16 h light / 8 h dark photoperiod, and tissues from laboratory-cultivated seedlings were used for Hi-C sequencing and full-length transcriptome sequencing. After three months of growth, roots producing red shikonin were harvested for single-nucleus RNA sequencing. *Arabidopsis thaliana* and *Nicotiana benthamiana* plants were grown at 23 °C under a 16 h light / 8 h dark photoperiod. *A. thaliana* seedlings were grown until the 5-6 leaf stage and used for mesophyll protoplast-based transient expression assays. *N. benthamiana* plants were grown for approximately one month until the 4-6 leaf stage and used for Agrobacterium-mediated transient expression assays.

#### Genome size estimation

Because greenhouse-cultivated *O. paniculata* plants were not yet available when genome sequencing began (Figure S3), field-collected material was used for the initial genome survey and genome assembly. Short-read sequencing of leaf tissue on the DNBSEQ-T7 platform yielded 101.84 Gb of clean data for *k*-mer-based genome size estimation with GCE (v1.0.2) (Liu *et al.*, 2013). The resulting 17-mer frequency distribution supported an estimated genome size of approximately 858 Mb and a heterozygosity rate of 0.55% (Figure S4).

We further estimated genome size by flow cytometry (FCM) using maize as an internal reference standard, with a reference genome size of 2.3 Gb. Young leaves of *O. paniculata* and maize were co-chopped in nuclei isolation buffer, incubated for 10 min, and filtered to obtain a nuclei suspension. After treatment with RNase and staining with propidium iodide, fluorescence was measured on a BD FACScalibur flow cytometer with 488 nm excitation. For each sample, 10,000 particles were collected, and only measurements with a coefficient of variation below 5% were retained. Genome size was calculated from the fluorescence peak ratio between *O. paniculata* and maize using ModFit 3.0. This analysis estimated the *O. paniculata* genome size to be approximately 760 Mb, which was lower than the k-mer-based estimate (Table S1).

#### Genome assembly

The discrepancy of approximately 100 Mb between the *k*-mer estimate and the FCM estimate prompted us to further examine whether contamination, organellar sequences, or repeat-rich regions contributed to the inflated assembly size. Guided by the genome survey result, we set the expected genome size to 858 Mb in Hifiasm (0.19.8) (Cheng *et al.*, 2021) and performed haplotype-aware assembly using both PacBio HiFi and Hi-C data. This produced two contig-level haplotype assemblies (Table S2). In parallel, we assembled the chloroplast and mitochondrial genomes from the NGS data using GetOrganelle (v1.7.7.0) (Jin *et al.*, 2020), providing organellar references for downstream contig classification.

To select contigs suitable for chromosome-scale scaffolding, we evaluated each haplotype assembly using GC content, short-read depth, organelle-alignment coverage, and Hi-C contact density. Survey short reads were mapped back to the haplotype contig assemblies with BWA-MEM (v0.7.17) (Li, 2013) to estimate mean sequencing depth, and Hi-C reads were mapped with Juicer (v1.6) (Durand, Shamim, *et al.*, 2016) to quantify genome-wide contact density for each contig. To identify organelle-derived sequences, contigs were aligned against the GetOrganelle chloroplast and mitochondrial assemblies using blastn (v2.7.1) (Camacho *et al.*, 2009), and contigs with organelle-aligned regions covering more than 80% of their length were classified as organellar and excluded from nuclear genome scaffolding (Figure S5).

GC content and short-read depth alone did not provide reliable separation between nuclear contigs and non-target sequences (Figure S5). Before filtering, organelle-classified contigs overlapped substantially with the main nuclear contig cluster in GC-depth space, and several GC-outlier contigs, including sequences with GC content close to 50%, showed read depths comparable to nuclear contigs (Figure S5). We therefore incorporated Hi-C contact density as an additional filtering criterion. Organellar contigs and many GC-outlier contigs showed weak or nearly absent Hi-C contacts with the nuclear genome, whereas the main nuclear contigs had substantially higher genome-wide contact density. Although this conservative strategy may remove some genuine nuclear contigs, particularly highly repetitive or poorly mappable sequences with weak Hi-C signal, such contigs are unlikely to provide reliable long-range linkage information and could compromise pseudochromosome construction. The retained nuclear contigs were scaffolded with 3D-DNA (v180922) (Dudchenko *et al.*, 2017) and manually inspected and corrected in Juicebox (v2.20.00) (Durand, Robinson, *et al.*, 2016), producing two chromosome-scale haplotype assemblies, each consisting of nine chromosomes, consistent with the diploid chromosome number of $2n = 18$ (Figure S6).

We further evaluated the completeness and chromosomal representation of the final chromosome-scale assembly using BUSCO and cross-species synteny. BUSCO (v5.5.0) (Manni *et al.*, 2021) analysis in genome mode showed high completeness for both the contig-level and chromosome-scale assemblies, with scores above 97% (Table S2), indicating that conserved gene content was well represented after filtering and scaffolding. Furthermore, we performed synteny analyses between the *O. paniculata* assembly and multiple closely related reference genomes (see below). The resulting syntenic blocks broadly covered the reference genomes (Figures S8-S12), supporting the completeness of the *O. paniculata* assembly.

Together with the *k*-mer survey, FCM estimate, and contig filtering results, these analyses indicate that the discrepancy between the initial genome size estimates and the final chromosome-scale assembly size is mainly attributable to contaminating sequences, organellar sequences, and highly repetitive or poorly scaffoldable regions, rather than loss of gene-rich nuclear regions. The final assembly therefore represents a structurally reliable and largely gene-complete reference genome for downstream functional gene discovery, pathway analysis, and comparative genomics.

#### Genome annotation

Genome annotation was performed by integrating repeat annotation, transcript evidence, homologous protein evidence, and *ab initio* gene prediction. Repetitive sequences were annotated using EDTA (v1.8.3) (Ou *et al.*, 2019), and the resulting repeat library was used with RepeatMasker (http://repeatmasker.org) to generate a repeat-masked genome for downstream gene prediction.

Protein-coding genes were annotated using a combined evidence-based strategy. Transcript evidence was generated from both short-read RNA-seq and full-length transcriptome data (Table S3). Short-read RNA-seq reads were mapped to the genome with HISAT2 (v2.2.1) (Kim *et al.*, 2019) and assembled into reference-guided transcript models with StringTie (v2.2.0) (Pertea *et al.*, 2016). In parallel, Trinity-based (v2.15.0) (Grabherr *et al.*, 2011) *de novo* transcript assemblies and PacBio full-length transcript sequences were aligned to the genome with PASA (v2.4.1) (Haas *et al.*, 2003). Homology evidence was generated by aligning protein sequences from closely related or representative plant species (*Echium plantagineum*, *Lithospermum erythrorhizon*, *Pectocarya recurvata*, *Ehretia macrophylla*, *Lindenbergia luchunensis*, *Solanum lycopersicum*, and *Coffea canephora*) to the genome, followed by gene structure refinement with GeneWise2 (v2.4.1) (Birney *et al.*, 2004). *Ab initio* gene prediction was performed with BRAKER (v3.0.1) (Stanke *et al.*, 2008), using the transcript evidence described above to improve model training and prediction accuracy. Gene models supported by transcript, homology, and *ab initio* evidence were integrated with EVidenceModeler (v1.1.1) (Haas *et al.*, 2008) to generate a consensus protein-coding gene set. Gene models overlapping annotated repetitive elements were further inspected and filtered to reduce transposable element-derived false positives.

Functional annotation of the predicted protein-coding genes was performed using multiple complementary databases. Protein sequences were searched against Swiss-Prot (release 2025-01) (Boutet *et al.*, 2007) to assign curated protein functions, InterProScan (v5.72-103.0; InterPro 104.0) (Blum *et al.*, 2021; Jones *et al.*, 2014) was used to identify conserved domains and protein signatures, KEGG (release 113.0) (Kanehisa *et al.*, 2025) was used to assign pathway-related annotations, PlantTFDB (v4.0) (Jin *et al.*, 2017) was used to identify transcription factors, and Transport classification database (TCDB) (Saier *et al.*, 2021) was used to annotate putative transporter proteins. These annotations provided functional descriptions (Dataset S1) for the predicted gene set and supported downstream pathway, regulatory, and comparative genomic analyses.

#### Comparative genomic analysis and paleopolyploidization inference

To establish a comparative genomic framework for identifying gene family relationships and tracing the evolutionary history of *O. paniculata* (Opa), we compared the Opa genome with nine representative plant genomes: *Echium plantagineum* (Epl), *Lithospermum erythrorhizon* (Ler), *Pectocarya recurvata* (Pre), *Ehretia macrophylla* (Ema), *Lindenbergia luchuensis* (Llu), *Solanum lycopersicum* (Sly), *Coffea canephora* (Cca), *Arabidopsis thaliana* (Ath), and *Amborella trichopoda* (Atr).

For each species, one representative model was retained per gene, and the corresponding protein sequences were clustered into orthogroups with OrthoFinder (v3.1.0) (Emms and Kelly, 2019). Orthogroup alignments were generated with MAFFT (v7.526) (Katoh and Standley, 2013), and gene trees were inferred with IQ-TREE (v3.0.1) (Wong *et al.*, 2026). Orthologous and paralogous relationships were identified from orthogroup membership and gene-tree topology.

To infer the history of paleopolyploidization, we followed the general strategy described by Xu et al. (Xu *et al.*, 2022), which evaluates paleopolyploidization events using orthologous collinear fragments (OCFs) rather than collinear blocks constructed from all homologous gene pairs. This distinction is important because all homologous collinear blocks can contain signals from older duplications that predate the divergence of the species being compared. By focusing on interspecific OCFs, the analysis preferentially captures collinear relationships that are informative for lineage-specific or clade-specific changes in genome copy number after the divergence of the compared lineages.

Briefly, orthologous gene pairs between each pair of species were identified from the orthogroup and gene-tree analyses. These orthologous gene pairs, together with their genomic order, were used to detect and construct OCFs for each pairwise species comparison using MCScanX_h (Wang *et al.*, 2012). For each species pair, the OCFs were mapped reciprocally to both genomes, and the OCF coverage depth was calculated using each genome in turn as the reference genome. Conceptually, if one species has experienced a genome duplication or triplication after its divergence from another species, multiple collinear fragments from the polyploidized genome may correspond to the same orthologous region in the other species. Therefore, when OCFs derived from the polyploidized species are mapped to another reference genome, elevated OCF coverage depths can reveal the relative genome copy number contributed by that species. By comparing OCF coverage-depth patterns across all pairwise species comparisons in the context of the species tree, whole-genome duplication (WGD) and whole-genome triplication (WGT) events can be assigned to specific lineages or ancestral nodes. This cross-species comparison also helps distinguish shared ancestral paleopolyploidization events from lineage-specific duplications and reduces interference among WGD signals occurring at different phylogenetic depths.

Using this approach, we generated a pairwise histogram matrix of reciprocal OCF coverage depths among the selected species (Figure S7). In this matrix, each row represents the species from which OCFs were derived, whereas each column represents the reference genome onto which OCFs were mapped. For each row species, elevated maximum OCF coverage depths against other reference genomes indicate that multiple collinear fragments from the row species map to the same orthologous regions in the reference genome, thereby reflecting the relative ploidy of the row species.

We first evaluated whether the OCF-based framework recovered well-established paleopolyploidization events. Ath showed maximum OCF coverage depths of three to four when compared with other core eudicot species (Figure S7), consistent with the known $\alpha$ and $\beta$ WGD events (Simillion *et al.*, 2002) in the Ath lineage in addition to the shared core-eudicot $\gamma$ event (Jiao *et al.*, 2012). In contrast, Cca, which has not been reported to have experienced lineage-specific WGD after the divergence of core eudicots (Denoeud *et al.*, 2014), generally showed one-fold OCF coverage when compared with other core eudicot species, but showed three-fold coverage relative to Atr, consistent with the $\gamma$ triplication shared by core eudicots (Figure S7). In addition, the previously reported Solanales triplication (Sato *et al.*, 2012) and Orobanchaceae duplication (Xu *et al.*, 2022) were also recovered from the OCF coverage-depth matrix (Figure S7), as reflected by the elevated coverage depths observed for Sly and Llu, respectively. These results indicate that the OCF-based framework can reliably detect both known WGD/WGT events and lineage-specific differences in relative ploidy.

We then examined the five Boraginales species included in this analysis. Within Boraginoideae, Opa and Ler showed predominantly one-fold OCF coverage relative to each other (Figures S7, S8), indicating no additional WGD separating these two lineages after their divergence. However, when Boraginoideae species were compared with Pre, which belongs to Boraginaceae but is outside Boraginoideae, Opa and Ler showed maximum OCF coverage depths of three (Figures S7, S10). This pattern suggests that the common ancestor of the sampled Boraginoideae lineages experienced a genome triplication after its divergence from the lineage represented by Pre.

Compared with Opa and Ler, Epl showed only a weak two-fold OCF coverage signal rather than a clear genome-wide two-fold pattern. To evaluate this signal more closely, we inspected the OCF dot plots between Epl and Opa (Figure S9). The weak two-fold signal was mainly associated with localized overlaps among a small number of relatively long OCFs rather than being distributed broadly across the genome. Given the close relationship between Epl and the other Boraginoideae species, an additional independent WGD in Epl would be expected to produce a stronger and more genome-wide two-fold coverage pattern. We therefore interpret the Epl signal as being more consistent with local or segmental duplication rather than an additional lineage-specific WGD.

Pre showed approximately two-fold OCF coverage when compared with the Boraginoideae species (Figure S7), indicating that Pre likely experienced an independent WGD after its divergence from Boraginoideae. Comparisons between Boraginaceae species and more distant outgroups further supported this interpretation. Boraginoideae species generally showed approximately six-fold OCF coverage (Figure S7) relative to outgroups such as Ema (Figure S11), Llu, Sly, and Cca (Figure S12), whereas Pre generally showed approximately four-fold coverage relative to these outgroups. These patterns are consistent with one WGD shared by the sampled Boraginaceae species, followed by an additional WGT in the Boraginoideae ancestor and an independent WGD in the Pre lineage. Finally, Ema showed a consistent two-fold coverage pattern relative to other dicot species (Figure S7), supporting an independent WGD in the Ema lineage, as previously reported (Tang *et al.*, 2020).

Together, the OCF coverage-depth matrix supports a stepwise paleopolyploidization history in the sampled Boraginales lineages. In this scenario, the sampled Boraginaceae species share an ancestral WGD. After the divergence of Pre and Boraginoideae, the Boraginoideae ancestor experienced an additional WGT, whereas Pre experienced an independent WGD. Within Boraginoideae, Opa and Ler did not show evidence of additional lineage-specific WGD after their divergence, and the signal in Epl is best explained by local or segmental duplication rather than genome-wide duplication.

#### Bulk RNA-seq Processing

To characterize tissue-level gene expression patterns in *O. paniculata*, bulk RNA-seq samples were collected from wild plants growing at two field sites in Huize County, Yunnan Province, China. The sampled materials covered multiple organs and tissues, including roots, leaves, flowering stems, shoot tips, floral buds, sepals, flowers, and styles (Table S2), were collected and immediately frozen in liquid nitrogen. After grinding, total RNA was extracted from each tissue using the MolPure Plant RNA Kit (Yeasen). RNA samples that passed quality control were used for DNBSEQ-T7 short-read library construction, and the resulting libraries were sequenced after quantification and quality control.

Raw RNA-seq reads were first subjected to quality control and adapter trimming using fastp v0.23.4 (Chen, 2023). The cleaned reads were then aligned to the *O. paniculata* reference genome using HISAT2 (v2.2.1) (Kim *et al.*, 2019). Gene-level read counts were generated using featureCounts (v2.0.2) (Liao *et al.*, 2014) based on the gene annotation file. For downstream expression analysis, read counts were converted to transcripts per million (TPM).

To identify genes with high expression in roots at tissue-level, we used a threshold-based criterion rather than formal differential expression testing, because only two root samples were available and they were collected from plants growing at different field sites rather than as controlled biological replicates. For each gene, we calculated the average TPM across the two root samples and across all non-root samples. Genes were classified as root-high expression genes if their average TPM in roots was greater than 1 and at least two-fold higher than their average TPM in non-root tissues. Using these criteria, we identified 8,104 root-highly expressed genes (Dataset S2).

#### Single-nucleus RNA-seq Processing

##### *Root nuclei isolation, sorting, and single-nucleus RNA sequencing*

Fresh *O. paniculata* roots from two independent biological replicates were processed separately throughout nuclei isolation and sorting. Roots were quickly rinsed, blotted dry, and placed on ice in a chilled Petri dish. Pre-cooled nuclei isolation buffer (10 mM Tris-HCl pH 8.0, 10 mM $MgCl_2$, 400 mM sucrose, 0.5% Triton X-100, 1 mM DTT, 1× protease inhibitor, and 0.4 U/μL RNase inhibitor) was added to the tissue, which was then finely chopped and homogenized on ice to release nuclei. The homogenates were separately filtered through 40-μm CellTrics filters to remove tissue debris and undissociated fragments, and the filtrate was centrifuged at 1,000 × g for 5 min at 4 °C to pellet nuclei, which was then resuspended in nuclei storage buffer supplemented with RNase inhibitor.

Nuclei sorting was performed on a BD FACSAria III flow cytometer using forward scatter (FSC), side scatter (SSC), and propidium iodide (PI) fluorescence to select high-quality nuclei and exclude debris. PI was added to the nuclei suspension, followed by staining for 10 min before sorting. A singlet gate was applied during sorting to exclude aggregates. Collected nuclei were immediately used for library construction with the 10x Genomics Chromium Single Cell 3′ v3 kit. Libraries were sequenced on an Illumina NovaSeq X Plus platform with 150 bp paired-end reads.

##### *Quality Control and Preprocessing*

Raw single-nucleus RNA-seq reads from two root biological replicates, ROOTC1 and ROOTC2, were processed independently using Cell Ranger (v9.0.1) (Zheng *et al.*, 2017). Reads were aligned to the *O. paniculata* genome, and gene-level unique molecular identifier (UMI) count matrices were generated for each replicate (Table S4). Raw droplet matrices were then analyzed with the emptyDrops function in DropletUtils (v1.18.0) (Lun *et al.*, 2019) to distinguish cell-containing droplets from ambient RNA, with barcode rank curves inspected for each sample and cell-associated barcodes retained (lower = 200, $FDR \leq 0.01$). Low-quality nuclei and potential outliers were further filtered in Scanpy (v1.11.0) (Wolf *et al.*, 2018) based on the number of detected genes per nucleus, retaining nuclei with 200 to 5,000 detected genes. After quality control, 28,409 candidate nuclei in ROOTC1 and 26,305 candidate nuclei in ROOTC2 were retained.

To reduce the impact of doublets on clustering and cell type annotation, we applied four independent doublet detection methods, including DoubletFinder v2.0.4 (McGinnis *et al.*, 2019), scDblFinder (v1.20.2) (Germain *et al.*, 2022), DoubletDetection (v4.2) (Adam Gayoso and Jonathan Shor, 2025), and Scrublet (v0.2.3) (Wolock *et al.*, 2019), following the recommended workflow for each tool. We integrated the predictions from all four methods and removed nuclei classified as doublets by at least two methods. This consensus filtering removed 6,079 nuclei from ROOTC1 and 4,877 nuclei from ROOTC2, leaving 43,758 high-quality single nuclei for downstream analyses.

The filtered ROOTC1 and ROOTC2 datasets were normalized and merged in Seurat (v5.2.1) (Hao *et al.*, 2024). To ensure that both samples were analyzed in a common gene space, we first retained genes shared by the two samples, created Seurat objects for each sample, and normalized each object with SCTransform (Choudhary and Satija, 2022) from Seurat. We evaluated sample mixing in the merged SCT-normalized object before anchor-based integration. Because ROOTC1 and ROOTC2 were broadly intermingled in the Uniform Manifold Approximation and Projection (UMAP) embedding and showed limited sample-specific separation (Figure S13), and because anchor-based integration partially attenuated biologically interpretable structure, the merged SCT-normalized object was used for the main downstream analyses. Variable feature selection, PCA, UMAP dimensional reduction, and nearest-neighbor graph construction were performed using the first 15 principal components. The resulting SCT expression matrix, cell metadata, and UMAP coordinates were used for clustering, annotation, and figure generation.

##### *Single-nucleus Clustering and Cell Type Annotation*

Nucleus clustering was performed using the shared nearest-neighbor graph generated in Seurat. We evaluated clustering resolutions from 0.1 to 1.0 using clustree (v0.5.1) (Zappia and Oshlack, 2018) (Figure S14). Based on cluster stability and biological interpretability, we selected 0.4 as the primary clustering resolution for downstream analyses, which identified 17 nucleus clusters.

To annotate the root nucleus clusters, we used a reference-guided strategy that connected cluster-enriched genes in *O. paniculata* with known root cell type markers from the model plant *Arabidopsis thaliana*. Briefly, we first identified marker genes for each *O. paniculata* cluster, then obtained Arabidopsis root cell type marker sets from a public single-cell reference database. Orthologous relationships between *O. paniculata* and Arabidopsis genes were then used to connect the two marker systems. For each *O. paniculata* cluster, enrichment of its marker genes in each Arabidopsis root cell type marker set was tested to provide reference information for cluster annotation. Final cluster identities were manually curated by integrating Arabidopsis marker enrichment, cluster size, cluster-enriched genes identified in *O. paniculata*, and UMAP-based expression patterns of representative genes.

For the *O. paniculata* dataset, genes preferentially expressed in each cluster relative to all other nuclei were identified using the Wilcoxon rank-sum test implemented in Scanpy. Cluster marker genes were defined using three criteria: log2FC $\geq 1$, adjusted $P \leq 0.01$, and a percentage of nuclei expressing the gene at least 10 percentage points higher in the target cluster than in any other cluster. For the Arabidopsis reference, root cell type marker information was obtained from scPlantDB (He *et al.*, 2024), and entries annotated as root tissue were retained. For each Arabidopsis root cell type or cell state, marker genes were filtered using criteria comparable to those used for the *O. paniculata* cluster markers. Orthologous relationships between *O. paniculata* and *A. thaliana* genes were obtained from the orthogroup and gene-tree-based comparative genomic analysis described above. For each *O. paniculata* root cluster, we tested whether its cluster marker genes were enriched for each Arabidopsis root cell type marker set using a hypergeometric enrichment test implemented in SciPy v1.15.1 (Virtanen *et al.*, 2020). *P* values from all cluster-by-cell-type comparisons were adjusted using the Benjamini-Hochberg method implemented in statsmodels v0.14.4 (Seabold and Perktold, 2010). The resulting enrichment statistics were used as external reference information for cluster annotation (Table S5).

##### *Identification of a Putative Root periderm-like Cell Cluster*

Because shikonin accumulates in the outer cell layers of *O. paniculata* roots, we specifically focused on cell clusters related to epidermis and periderm annotations. During the primary growth stage, the root periphery is composed of the epidermis. As roots continue to develop and undergo secondary growth, radial expansion often leads to compression, rupture, or loss of the original epidermis and cortex. New cell layers derived from pericycle-associated cells can form the periderm, which functions as a protective outer tissue in mature roots (Vishwanath *et al.*, 2015). Therefore, the identity of outer cell layers in mature roots does not necessarily correspond directly to classical epidermal cell types defined from young roots or root tips in Arabidopsis. The material used in this study consisted of whole roots from mature plants, which likely contained regions undergoing both primary and secondary growth, with secondary growth-stage tissues contributing substantially to the sampled cell population. In contrast, currently available Arabidopsis single-cell reference datasets are mainly derived from young roots or root tips and therefore primarily represent cell types from the primary growth stage (He *et al.*, 2024). For this reason, reference-guided annotation alone cannot be treated as definitive evidence for mature root cell identity. We therefore integrated reference-based enrichment, marker gene expression patterns, and the expression of genes associated with outer protective tissues to infer the identity of this cluster.

Among the 17 cell clusters, Cluster 8 (1,847 nuclei; 4.22%) showed the closest reference-guided match to epidermis non-hair cells, with 38 of its 103 marker genes mapped to Arabidopsis epidermis non-hair-associated cell types (Table S5). This cluster was also enriched for “Stem cell niche”, “Lateral root cap”, and “Root cap” terms, suggesting a cell state associated with the root periphery or developmental boundary regions.

To further evaluate the identity of Cluster 8, we examined the expression of *O. paniculata* orthologs of representative Arabidopsis epidermal marker genes. *WER* and *GL2* are classical regulators of hair and non-hair cell fate in the primary Arabidopsis root epidermis (Lee and Schiefelbein, 1999; Masucci and Schiefelbein, 1996). *WER* promotes *GL2* expression, whereas *GL2* suppresses root hair fate. However, the *O. paniculata* orthologs of *WER* and *GL2* were not specifically expressed in Cluster 8 (Figures S15, S16), suggesting that this cluster is unlikely to correspond to a typical primary root non-hair epidermis.

By contrast, the ortholog of *GL3* and *EGL3* showed moderate enrichment in Cluster 8 (Figure S17). In Arabidopsis, *GL3* and *EGL3* encode bHLH transcription factors that participate in root epidermal cell fate specification, partly by regulating *GL2* and *CPC* expression and thereby controlling hair and non-hair cell fates (Bernhardt *et al.*, 2003, 2005). However, because GL3 and EGL3 are broadly expressed and function as regulatory genes in root epidermal patterning, their enrichment alone cannot be interpreted as specific evidence for non-hair epidermal identity (Bernhardt *et al.*, 2003, 2005). Thus, enrichment of *GL3*/*EGL3* supports the presence of root epidermal patterning-related features in Cluster 8, but is insufficient on its own to define this cluster as classical epidermis.

More notably, the *WRKY75* ortholog was highly and specifically expressed in Cluster 8 and represented one of the strongest markers of this cluster (Figure S18). In Arabidopsis, *WRKY75* is mainly expressed in internal root tissues, including pericycle and vascular tissues, while its RNA or protein can move to the epidermis and regulate root hair patterning genes in a non-cell-autonomous manner (Rishmawi *et al.*, 2014). This expression pattern suggests that Cluster 8 is unlikely to represent typical primary epidermis, but may instead be associated with pericycle-related or secondary growth-associated outer protective identity. Given that mature root periderm can be generated from pericycle-derived cells, the strong and specific expression of *WRKY75* supports a possible link between Cluster 8 and a periderm-associated cell state.

In addition, Cluster 8 exhibited expression of multiple genes associated with outer protective and defense-related functions. For example, phenylpropanoid biosynthesis genes such as *C4H* and *PAL* were enriched in this cluster (Figures S19, S20) (Dixon *et al.*, 2002; Vogt, 2010), suggesting potential involvement in phenolic cell wall modification or defense-related metabolism. The enrichment of lipid transfer genes associated with outer lipid barriers, such as *LTPG1* (Figure S21) (Kim *et al.*, 2012), further supports a role for this cluster in outer barrier formation and protective tissue function.

Overall, Cluster 8 displayed a root peripheral protective signature, including epidermal patterning-related genes, strong *WRKY75* expression, and elevated expression of genes involved in lipid barrier formation and phenylpropanoid metabolism. The lack of specific *WER* and *GL2* expression argues against a typical primary root non-hair epidermis identity, whereas the strong and specific *WRKY75* signal suggests a closer relationship to pericycle-associated regulatory programs and secondary growth-associated outer tissues. We therefore annotated Cluster 8 as a periderm-like cell cluster.

##### *Identification of Genes Specifically Highly Expressed in the periderm-like Cell Cluster*

To identify genes specifically highly expressed in the periderm-like cell cluster (Cluster 8), we performed pseudobulk differential expression analysis using the single-nucleus RNA-seq data. Because the dataset contained two biological replicates, raw UMI counts were aggregated separately for each sample and each cluster using the AggregateExpression function in Seurat v5.2.1 (Hao *et al.*, 2024). This generated a gene-level pseudobulk count matrix in which each cluster was represented by two replicate pseudobulk profiles.

Differential expression analysis was performed with DESeq2 v1.46.0 (Love *et al.*, 2014). Cluster 8 was compared pairwise against each of the other clusters using the sample-level pseudobulk replicates. In each comparison, genes were considered specifically highly expressed in Cluster 8 if they showed an adjusted $P$ value $< 0.05$, log2 fold change $> 1$ in favor of Cluster 8, and mean normalized count $> 10$. To obtain a conservative gene set, we retained only genes that met these criteria in at least 90% of pairwise comparisons between Cluster 8 and the remaining clusters.

We further required these genes to be detectably expressed in Cluster 8 based on the SCT-normalized expression matrix, with average SCT expression $> 0.1$ and expression detected in >5% of Cluster 8 nuclei. Genes passing both the pseudobulk differential expression criteria and the Cluster 8 expression filters were defined as Cluster 8 specifically highly expressed genes. In total, this analysis identified 466 genes specifically highly expressed in the periderm-like cell cluster (Dataset S3).

#### Identification of Shikonin Biosynthetic Module

To evaluate whether the periderm-like cluster was associated with shikonin biosynthesis, we collected previously reported genes potentially involved in shikonin biosynthesis and used the corresponding *L. erythrorhizon* sequences as queries to locate their orthogroups in the comparative genomic framework described above (Figure S1). *O. paniculata* members from these orthogroups were then extracted as candidate homologs of known shikonin-related genes (Table S6 and Dataset S4). We further examined whether members of these *O. paniculata* gene families overlapped with the root-high expression genes and the periderm-high expression genes defined above. Except for the 2-C-methyl-D-erythritol-4-phosphate (MEP) pathway genes and the 4CL family in the phenylpropanoid (PP) pathway, all other 14 gene families associated with shikonin biosynthesis contained *O. paniculata* members with high expression in both roots and the periderm-like cluster (Figure 2; Table S6). Notably, the *O. paniculata* orthologs of *L. erythrorhizon* genes with experimentally demonstrated roles in shikonin biosynthesis, including *CYP76B100/101* (Song *et al.*, 2020; Wang *et al.*, 2019), *CYP82AR2* (Song *et al.*, 2021), *LeSAT1*, and *LeAAT1* (Oshikiri *et al.*, 2020, 2024), showed specific high expression in Cluster 8, the periderm-like cell cluster (Figure 2). These results support Cluster 8 as the major cellular cluster expressing shikonin biosynthesis-related genes in *O. paniculata* roots.

To further characterize co-expression relationships between candidate genes and known shikonin pathway genes, we constructed a metacell-level gene co-expression network (GCN). Metacells were generated with hdWGCNA (v0.4.03) (Morabito *et al.*, 2023) by grouping cells jointly by sample identity and cell cluster. Each metacell aggregated 25 cells, with a maximum of 10 shared cells allowed between any two metacells. This procedure produced 11,020 metacells covering 41,980 cells, representing 95.94% of all high-quality cells. For each metacell, SCT-normalized expression values were summed across constituent cells and then log-transformed to generate a metacell expression matrix.

We next assessed pairwise similarity in expression patterns among known shikonin biosynthesis-related genes using two alternative strategies: calculating correlations across all root metacells (Figure S22) or only across metacells from Cluster 8 (Figure S23). We selected nine known or putative shikonin biosynthesis-related genes and compared their pairwise Spearman correlations under both strategies. Correlations calculated using only Cluster 8 metacells produced clearer co-expression relationships among these genes, whereas correlations calculated across all root metacells were weakened by the lack of detectable expression of target genes in many non-Cluster 8 metacells. Therefore, subsequent GCN construction was based on correlation estimates calculated within Cluster 8 metacells.

To construct the GCN, we followed the approach of Wisecaver et al. (Wisecaver *et al.*, 2017). Among the 466 genes specifically highly expressed in the periderm-like cell cluster, Spearman’s correlation coefficients were calculated for all pairwise gene combinations across Cluster 8 metacells. For each gene, all other genes were ranked according to their correlation coefficients. For each gene pair, the mutual rank (MR) was calculated as the geometric mean of the two reciprocal correlation ranks. MR values were then converted to edge weights using an exponential decay function with $N = 3$ (Wisecaver *et al.*, 2017). Edges with weights below 0.1 were removed, and overlapping co-expression modules were identified from the resulting weighted network using ClusterONE v1.0 (Nepusz *et al.*, 2012), with a maximum overlap threshold of 0.2.

This analysis assigned the 466 periderm-high genes into eight co-expression modules. One module contained 117 genes, including 22 members from gene families associated with shikonin biosynthesis. These shikonin-related genes accounted for 18.8% of the module, representing the highest proportion among all identified modules. We therefore defined this 117-gene module as the shikonin biosynthetic module (Figure 3C; Dataset S5).

#### Gene cloning and plasmid construction

Total RNA was extracted from the roots of *O. paniculata*, and first-strand cDNA was synthesized using the Superscript™ III First-Strand Synthesis System (Invitrogen). The candidate genes were individually amplified by PCR using the corresponding primers (Supplementary Tables 8) and cloned into the expression vectors pET28a (+) and pGEX-6P-1 using a recombination cloning strategy. Using the same procedure, *COQ4* orthologs from *O. paniculata*, *Arabidopsis thaliana*, *Boreostereum vibrans*, and *Saccharomyces cerevisiae* were amplified (Supplementary Table 9) and inserted into pET28a (+). Site-directed mutagenesis was performed by rolling-circle PCR using mutation-specific primers (Supplementary Table 10), followed by DpnI digestion to remove the template plasmid. For subcellular localization assays, the pRI101-GFP vector was linearized with SalI and assembled with stop-codon-removed gene fragments to generate C-terminal GFP fusion constructs, including OpC4L6-GFP and OpCOQ4-GFP (Supplementary Table 11). All recombinant plasmids were transformed into *Escherichia coli* DH5α and selected on LB agar supplemented with appropriate antibiotics. Positive colonies were identified by colony PCR, and plasmids were isolated from overnight cultures grown at 37 °C for verification by sequencing.

#### Heterologous expression and enzyme activity assays of candidate oxidative decarboxylases, COQ4 orthologs, and OpC4L mutants in *E. coli*

The resulting pET28a (+)-based expression plasmids were transformed into *E. coli* BL21(DE3) for recombinant protein expression, with the empty pET28a (+) vector used as a negative control. A single colony was inoculated into 5 mL LB medium containing 50 μg/mL kanamycin and grown overnight at 37 °C with shaking at 220 rpm. The overnight culture was diluted 1:100 into fresh LB medium and grown at 37 °C until the $OD_{600}$ reached 0.4-0.6. Protein expression was induced with 0.1 mM IPTG, followed by incubation at 16 °C or 30 °C for 24 h. Cells were harvested by centrifugation at 8,000 rpm for 2 min at 4 °C, washed with deionized water, and resuspended in 10 mM PBS buffer (pH 7.2). The cells were lysed on ice by sonication, and the lysates were clarified by centrifugation at 12,000 rpm for 10 min at 4 °C to obtain crude enzyme extracts. Recombinant protein expression and solubility were evaluated by SDS-PAGE analysis of total lysates and soluble fractions (Figures S25, S28, S32).

Enzyme reactions were performed by incubating 200 μL of crude enzyme extracts with 0.5 mM GBA as the substrate at 30 °C. Reactions with candidate oxidative decarboxylases were incubated for 2 h, while reactions with COQ4 orthologs from different species were incubated for 4 h. The reaction mixtures were extracted three times with an equal volume of ethyl acetate. The combined organic phases were dried, dissolved in 50 μL of methanol, and analyzed by LC-MS (Figures 4E, 5G, S26).

#### Subcellular localization of OpC4L and OpCOQ4

Protoplast transient expression assays were performed using *Arabidopsis thaliana* mesophyll cells for subcellular localization analysis. *A. thaliana* seedlings were grown at 23 °C until reaching the 5-6 leaf stage. Fully expanded leaves were harvested and enzymatically digested with gentle shaking in the dark for 5-6 h. The digestion mixture was filtered through a 40 μm mesh and centrifuged at 50 × g for 5 min to collect protoplasts. The pellet was washed twice with pre-chilled W5 solution and resuspended in MMG buffer. The OpC4L6-GFP and OpCOQ4-GFP constructs were co-transfected into protoplasts with either the endoplasmic reticulum marker WAK2-HDEL-RFP (Nelson *et al.*, 2007) or the mitochondrial marker COX11-RFP (Radin *et al.*, 2015) using PEG-mediated transfection. After incubation at room temperature for 30 min, W5 solution was added to terminate the transfection. The transformed protoplasts were then incubated at 28 °C in the dark for 48 h, and fluorescence signals were observed using a confocal laser scanning microscope (Figure 5H).

Protoplast-independent transient expression assays were performed in *Nicotiana benthamiana* leaves for subcellular localization analysis. *N. benthamiana* plants were grown for approximately one month until reaching the 4-6 leaf stage. The expression constructs were identical to those used in the *Arabidopsis* mesophyll protoplast transient expression assays described above. These constructs were introduced into *Agrobacterium tumefaciens* GV3101 and plated on selective medium containing kanamycin. Single colonies were inoculated into YEB liquid medium and cultured at 28 °C with shaking for approximately 2 days. Bacterial cells were collected by centrifugation and resuspended in infiltration buffer (10 mM $MgCl_2$ supplemented with 120 μM acetosyringone), and the cell density was adjusted to an $OD_{600}$ of approximately 0.6. For transient expression, *Agrobacterium* cultures carrying the gene of interest were mixed with cultures carrying the corresponding marker constructs at a 1:1 volume ratio; empty vector controls were prepared in the same manner.

The mixtures were infiltrated into the abaxial side of *N. benthamiana* leaves using a needleless 1 mL syringe. The infiltrated plants were maintained under low-light conditions for 2 days. At 2-3 days post infiltration, leaf sections from the infiltrated regions were mounted on slides, and fluorescence signals were observed using a confocal laser scanning microscope (Figure S29).

#### Purification of OpC4L

Recombinant proteins fused to an N-terminal His tag or GST tag were expressed in *E. coli* BL21(DE3) and purified using Ni-NTA or GST affinity chromatography, respectively. Cells were harvested by centrifugation, washed with deionized water, and resuspended in lysis buffer (10 mM PBS, pH 7.2, 0.05% DDM). Cells were then lysed by sonication on ice, and the lysates were clarified by centrifugation at 12,000 rpm for 10 min at 4 °C.

For His-tagged proteins, the clarified lysate (crude extract) was supplemented to final concentrations of 2 mM imidazole and 300 mM NaCl, and incubated with 1 mL pre-equilibrated Ni-NTA resin on ice with gentle shaking for 1 h. The resin was washed with wash buffer (10 mM PBS, pH 7.2, 0.5 M NaCl, 75 mM imidazole) and eluted with elution buffer (10 mM PBS, pH 7.2, 0.5 M NaCl, 200 mM imidazole). The eluted fractions containing purified enzymes were immediately desalted into 10 mM PBS buffer (pH 7.2) supplemented with 0.05% DDM. Purification of $His_6$-OpC4L was evaluated by SDS-PAGE (Figure S36A).

For GST-tagged proteins, the clarified lysate was incubated with 1 mL pre-equilibrated GST Sepharose 4FF resin on ice for 1 h with gentle shaking. The resin was washed with 10 mM PBS (pH 7.2) containing 0.05% DDM, and GST-fusion proteins were eluted with elution buffer (10 mM PBS, pH 7.2, 50 mM GSH). The eluted fractions containing purified enzyme were immediately desalted into 10 mM PBS buffer (pH 7.2) containing 0.05% DDM. To remove the GST tag, 4 U of PreScission Protease was added to a 1mL reaction mixture and incubated overnight at 4 °C. The digestion mixture was then incubated with 1 mL of pre-equilibrated GST Sepharose 4FF resin on ice with gentle shaking for 1 h. The flow-through fraction, which contained the cleaved protein, was collected and immediately desalted into 10 mM PBS buffer (pH 7.2) containing 0.05% DDM. SDS-PAGE analysis of purified GST-OpC4L and tag-cleaved OpC4L after GST-tag removal (Figure S36B).

#### Enzyme assays of OpC4L

For crude enzyme assays of OpC4L and its mutants, reactions were carried out in a final volume of 200 µL in 10 mM PBS (pH 7.2) containing 0.05% DDM, with GBA or GPO supplied at a final concentration of 0.5 mM. Time-course experiments were performed by sampling reactions at 1, 2, 4, 8, and 16 h to monitor product formation (Figures 6A, S30). To examine the effect of metal chelation on enzyme activity, EDTA was added to crude enzyme reactions at final concentrations of 0.01, 0.05, 0.1, 0.5, 1, and 5 mM, followed by incubation at 30 °C overnight (Figure 6C). Enzyme reactions for OpC4L mutants were performed by incubating crude enzyme extracts with 0.5 mM GBA as the substrate at 30 °C overnight (Figures 6D, S33).

For $D_2O$ and $H_2{}^{18}O$ labeling assays, harvested cells were resuspended in the corresponding isotope-labeled water and lysed by sonication. The lysates were clarified by centrifugation to obtain crude enzyme extracts prepared in $D_2O$ or $H_2{}^{18}O$, which were then used directly for reactions with GBA as the substrate. For anaerobic reactions, crude enzyme extracts were transferred into a 10 mL round-bottom flask and purged with $N_2$ for 30 min to remove $O_2$. For $^{18}O_2$-labeling assays, after nitrogen purging, $^{18}O_2$ gas (98% labeled) was introduced into the flask from a compressed gas cylinder through a syringe needle. GBA was then added to initiate the reaction, and the reaction mixtures were incubated at 30 °C overnight. The reaction products were analyzed by LC-MS to determine isotope-derived mass shifts of GHQ and GPO formed in the reaction mixtures (Figures S34, S35).

For purified OpC4L enzyme assays, reactions contained 10 µM purified OpC4L in 10 mM PBS (pH 7.2) with 0.05% DDM and 0.5 mM GBA, and were incubated at 30 °C overnight. To assess the effects of metal ions, 25 µM $ZnCl_2$, $ZnSO_4$, $MgCl_2$, $MgSO_4$, $MnCl_2$, $FeSO_4$, $FeCl_3$, or $CuSO_4$ was added to the reaction mixture. In parallel, crude lysates from empty-vector controls were fractionated using Ultra Centrifugal Filters with a 3 kDa molecular weight cutoff (Millipore) to obtain <3 kDa fraction. A portion of the empty-vector <3 kDa fraction was treated with 0.2 mg/mL Proteinase K (PK) at 37°C for 1 h, followed by boiling for 10 min, to evaluate its resistance to protease digestion and heat treatment. These fractions were then added to the purified enzyme reaction mixtures following the same conditions used for the purified enzyme assays. Reaction products were analyzed by LC-MS (Figures 6D, S37). Purified $His_6$-OpC4L and tag-cleaved OpC4L produced consistent results in parallel enzyme assays; therefore, the purified enzyme assays described here were performed using purified tag-cleaved OpC4L.

#### LC-MS analysis

The Agilent 1290/6530 UPLC-Q-TOF system (Agilent Technologies) was operated under optimized conditions. The dual ESI source was set to VCap 3500 V, gas temperature 350 °C, drying gas 9 L $min^{-1}$, and nebulizer pressure 35 psig. TOF-MS parameters included a fragmentor voltage of 135 V, skimmer 60 V, and OCT1RFVpp 750 V. Data were acquired in positive ionization mode over an m/z range of 50-500. Metabolites were separated on an Agilent ZORBAX Eclipse Plus C18 Rapid Resolution HD column (2.1 × 50 mm, 1.8 µm) maintained at 30 °C with a flow rate of 0.3 mL $min^{-1}$. Samples (1.0 µL) were injected and resolved using a linear gradient from 60% to 85% solvent B over 5.0 min, followed by a ramp to 100% B over 3.0 min (solvent A: 0.1% formic acid in water; solvent B: methanol). Data acquisition and processing were performed using Agilent MassHunter Workstation and MassHunter Qualitative Analysis B.06.00-ZRR3.m.

#### Chemical synthesis

GBA, GPO, and GHQ were prepared through electrophilic aromatic substitution. GHQ was obtained by treating hydroquinone with geraniol in the presence of $BF_3 \cdot Et_2O$ in 1,4-dioxane under $N_2$ at room temperature for 24 h. Under analogous conditions, GBA and GPO were synthesized from p-hydroxybenzoic acid and phenol, respectively. The products were purified by preparative HPLC on a Waters 1525 system equipped with an XBridge Prep C18-OBD column (19.0 × 250 mm, 5 µm). Their structures were confirmed by $^1H$ NMR spectroscopy, with spectroscopic data consistent with those previously reported for the known compounds GBA (Ramos and Kato, 2009), GHQ (Baeza *et al.*, 2012), and GPO (Chukicheva *et al.*, 2012), respectively (Figures S38-S40).

### Supplemental information References


**Adam Gayoso, and Jonathan Shor** (2025). JonathanShor/DoubletDetection: doubletdetection v4.3.0.post1 Advance Access published February 6, 2025, doi:10.5281/ZENODO.2678041.

**Baeza, E., Catalán, K., Peña-Cortés, H., Espinoza, L., Villena, J., and Carrasco, H.** (2012). Synthesis of geranylhydroquinone derivatives with potencial cytotoxic activity. *Quím. Nova* **35**:523–526.

**Bernhardt, C., Lee, M. M., Gonzalez, A., Zhang, F., Lloyd, A., and Schiefelbein, J.** (2003). The bHLH genes GLABRA3 (GL3) and ENHANCER OF GLABRA3(EGL3) specify epidermal cell fate in the Arabidopsis root. *Development* **130**:6431–6439.

**Bernhardt, C., Zhao, M., Gonzalez, A., Lloyd, A., and Schiefelbein, J.** (2005). The bHLH genes GL3 and EGL3 participate in an intercellular regulatory circuit that controls cell patterning in the Arabidopsis root epidermis. *Development* **132**:291–298.

**Birney, E., Clamp, M., and Durbin, R.** (2004). GeneWise and Genomewise. *Genome Res* **14**:988–995.

**Blum, M., Chang, H.-Y., Chuguransky, S., Grego, T., Kandasaamy, S., Mitchell, A., Nuka, G., Paysan-Lafosse, T., Qureshi, M., Raj, S., et al.** (2021). The InterPro protein families and domains database: 20 years on. *Nucleic Acids Res* **49**:D344–D354.

**Boutet, E., Lieberherr, D., Tognolli, M., Schneider, M., and Bairoch, A.** (2007). UniProtKB/Swiss-Prot. *Methods Mol Biol* **406**:89–112.

**Camacho, C., Coulouris, G., Avagyan, V., Ma, N., Papadopoulos, J., Bealer, K., and Madden, T. L.** (2009). BLAST+: architecture and applications. *BMC Bioinformatics* **10**:421.

**Chen, S.** (2023). Ultrafast one-pass FASTQ data preprocessing, quality control, and deduplication using fastp. *Imeta* **2**:e107.

**Cheng, H., Concepcion, G. T., Feng, X., Zhang, H., and Li, H.** (2021). Haplotype-resolved de novo assembly using phased assembly graphs with hifiasm. *Nat Methods* **18**:170–175.

**Choudhary, S., and Satija, R.** (2022). Comparison and evaluation of statistical error models for scRNA-seq. *Genome Biol* **23**:27.

**Chukicheva, I. Yu., Fedorova, I. V., Koroleva, A. A., and Kuchin, A. V.** (2012). Alkylation of phenol by nerol in the presence of organoaluminum compounds. *Chem Nat Compd* **48**:535–540.

**Denoeud, F., Carretero-Paulet, L., Dereeper, A., Droc, G., Guyot, R., Pietrella, M., Zheng, C., Alberti, A., Anthony, F., Aprea, G., et al.** (2014). The coffee genome provides insight into the convergent evolution of caffeine biosynthesis. *Science* **345**:1181–1184.

**Dixon, R. A., Achnine, L., Kota, P., Liu, C.-J., Reddy, M. S. S., and Wang, L.** (2002). The phenylpropanoid pathway and plant defence-a genomics perspective. *Mol Plant Pathol* **3**:371–390.

**Dudchenko, O., Batra, S. S., Omer, A. D., Nyquist, S. K., Hoeger, M., Durand, N. C., Shamim, M. S., Machol, I., Lander, E. S., Aiden, A. P., et al.** (2017). De novo assembly of the *Aedes aegypti* genome using Hi-C yields chromosome-length scaffolds. *Science* **356**:92–95.

**Durand, N. C., Robinson, J. T., Shamim, M. S., Machol, I., Mesirov, J. P., Lander, E. S., and Aiden, E. L.** (2016a). Juicebox Provides a Visualization System for Hi-C Contact Maps with Unlimited Zoom. *Cell Syst* **3**:99–101.

**Durand, N. C., Shamim, M. S., Machol, I., Rao, S. S. P., Huntley, M. H., Lander, E. S., and Aiden, E. L.** (2016b). Juicer Provides a One-Click System for Analyzing Loop-Resolution Hi-C Experiments. *cels* **3**:95–98.

**Emms, D. M., and Kelly, S.** (2019). OrthoFinder: phylogenetic orthology inference for comparative genomics. *Genome Biol* **20**:238.

**Germain, P.-L., Lun, A., Garcia Meixide, C., Macnair, W., and Robinson, M. D.** (2022). Doublet identification in single-cell sequencing data using scDblFinder. *F1000Res* **10**:979.

**Grabherr, M. G., Haas, B. J., Yassour, M., Levin, J. Z., Thompson, D. A., Amit, I., Adiconis, X., Fan, L., Raychowdhury, R., Zeng, Q., et al.** (2011). Full-length transcriptome assembly from RNA-Seq data without a reference genome. *Nat Biotechnol* **29**:644–652.

**Haas, B. J., Delcher, A. L., Mount, S. M., Wortman, J. R., Smith, R. K., Hannick, L. I., Maiti, R., Ronning, C. M., Rusch, D. B., Town, C. D., et al.** (2003). Improving the Arabidopsis genome annotation using maximal transcript alignment assemblies. *Nucleic Acids Res* **31**:5654–5666.

**Haas, B. J., Salzberg, S. L., Zhu, W., Pertea, M., Allen, J. E., Orvis, J., White, O., Buell, C. R., and Wortman, J. R.** (2008). Automated eukaryotic gene structure annotation using EVidenceModeler and the Program to Assemble Spliced Alignments. *Genome Biol* **9**:R7.

**Hao, Y., Stuart, T., Kowalski, M. H., Choudhary, S., Hoffman, P., Hartman, A., Srivastava, A., Molla, G., Madad, S., Fernandez-Granda, C., et al.** (2024). Dictionary learning for integrative, multimodal and scalable single-cell analysis. *Nat Biotechnol* **42**:293–304.

**He, Z., Luo, Y., Zhou, X., Zhu, T., Lan, Y., and Chen, D.** (2024). scPlantDB: a comprehensive database for exploring cell types and markers of plant cell atlases. *Nucleic Acids Res* **52**:D1629–D1638.

**Jiao, Y., Leebens-Mack, J., Ayyampalayam, S., Bowers, J. E., McKain, M. R., McNeal, J., Rolf, M., Ruzicka, D. R., Wafula, E., Wickett, N. J., et al.** (2012). A genome triplication associated with early diversification of the core eudicots. *Genome Biol* **13**:R3.

**Jin, J., Tian, F., Yang, D.-C., Meng, Y.-Q., Kong, L., Luo, J., and Gao, G.** (2017). PlantTFDB 4.0: toward a central hub for transcription factors and regulatory interactions in plants. *Nucleic Acids Res* **45**:D1040–D1045.

**Jin, J.-J., Yu, W.-B., Yang, J.-B., Song, Y., dePamphilis, C. W., Yi, T.-S., and Li, D.-Z.** (2020). GetOrganelle: a fast and versatile toolkit for accurate de novo assembly of organelle genomes. *Genome Biology* **21**:241.

**Jones, P., Binns, D., Chang, H.-Y., Fraser, M., Li, W., McAnulla, C., McWilliam, H., Maslen, J., Mitchell, A., Nuka, G., et al.** (2014). InterProScan 5: genome-scale protein function classification. *Bioinformatics* **30**:1236–1240.

**Kanehisa, M., Furumichi, M., Sato, Y., Matsuura, Y., and Ishiguro-Watanabe, M.** (2025). KEGG: biological systems database as a model of the real world. *Nucleic Acids Res* **53**:D672–D677.

**Katoh, K., and Standley, D. M.** (2013). MAFFT Multiple Sequence Alignment Software Version 7: Improvements in Performance and Usability. *Molecular Biology and Evolution* **30**:772–780.

**Kim, H., Lee, S. B., Kim, H. J., Min, M. K., Hwang, I., and Suh, M. C.** (2012). Characterization of Glycosylphosphatidylinositol-Anchored Lipid Transfer Protein 2 (LTPG2) and Overlapping Function between LTPG/LTPG1 and LTPG2 in Cuticular Wax Export or Accumulation in *Arabidopsis thaliana*. *Plant Cell Physiol* **53**:1391–1403.

**Kim, D., Paggi, J. M., Park, C., Bennett, C., and Salzberg, S. L.** (2019). Graph-based genome alignment and genotyping with HISAT2 and HISAT-genotype. *Nat Biotechnol* **37**:907–915.

**Lee, M. M., and Schiefelbein, J.** (1999). WEREWOLF, a MYB-Related Protein in *Arabidopsis*, Is a Position-Dependent Regulator of Epidermal Cell Patterning. *Cell* **99**:473–483.

**Li, H.** (2013). Aligning sequence reads, clone sequences and assembly contigs with BWA-MEM Advance Access published 2013, doi:10.48550/arxiv.1303.3997.

**Liao, Y., Smyth, G. K., and Shi, W.** (2014). featureCounts: an efficient general purpose program for assigning sequence reads to genomic features. *Bioinformatics* **30**:923–930.

**Liu, B., Shi, Y., Yuan, J., Hu, X., Zhang, H., Li, N., Li, Z., Chen, Y., Mu, D., and Fan, W.** (2013). Estimation of genomic characteristics by analyzing k-mer frequency in de novo genome projects. *arXiv* Advance Access published 2013, doi:10.48550/arxiv.1308.2012.

**Love, M. I., Huber, W., and Anders, S.** (2014). Moderated estimation of fold change and dispersion for RNA-seq data with DESeq2. *Genome Biol* **15**:550.

**Lun, A. T. L., Riesenfeld, S., Andrews, T., Dao, T. P., Gomes, T., Marioni, J. C., and participants in the 1st Human Cell Atlas Jamboree** (2019). EmptyDrops: distinguishing cells from empty droplets in droplet-based single-cell RNA sequencing data. *Genome Biol* **20**:63.

**Manni, M., Berkeley, M. R., Seppey, M., and Zdobnov, E. M.** (2021). BUSCO: Assessing Genomic Data Quality and Beyond. *Current Protocols* **1**:e323.

**Masucci, J. D., and Schiefelbein, J. W.** (1996). Hormones act downstream of TTG and GL2 to promote root hair outgrowth during epidermis development in the Arabidopsis root. *Plant Cell* **8**:1505–1517.

**McGinnis, C. S., Murrow, L. M., and Gartner, Z. J.** (2019). DoubletFinder: Doublet Detection in Single-Cell RNA Sequencing Data Using Artificial Nearest Neighbors. *Cell Systems* **8**:329-337.e4.

**Morabito, S., Reese, F., Rahimzadeh, N., Miyoshi, E., and Swarup, V.** (2023). hdWGCNA identifies co-expression networks in high-dimensional transcriptomics data. *Cell Reports Methods* **3**.

**Nakanishi, K., Li, H., Ichino, T., Tatsumi, K., Osakabe, K., Watanabe, B., Shimomura, K., and Yazaki, K.** (2024). Peroxisomal 4-coumaroyl-CoA ligases participate in shikonin production in *Lithospermum erythrorhizon*. *Plant Physiol* **195**:2843–2859.

**Nelson, B. K., Cai, X., and Nebenführ, A.** (2007). A multicolored set of in vivo organelle markers for co-localization studies in Arabidopsis and other plants. *The Plant Journal* **51**:1126–1136.

**Nepusz, T., Yu, H., and Paccanaro, A.** (2012). Detecting overlapping protein complexes in protein-protein interaction networks. *Nat Methods* **9**:471–472.

**Ohara, K., Muroya, A., Fukushima, N., and Yazaki, K.** (2009). Functional characterization of LePGT1, a membrane-bound prenyltransferase involved in the geranylation of p-hydroxybenzoic acid. *Biochem J* **421**:231–241.

**Oshikiri, H., Watanabe, B., Yamamoto, H., Yazaki, K., and Takanashi, K.** (2020). Two BAHD Acyltransferases Catalyze the Last Step in the Shikonin/Alkannin Biosynthetic Pathway. *Plant Physiol* **184**:753–761.

**Oshikiri, H., Li, H., Manabe, M., Yamamoto, H., Yazaki, K., and Takanashi, K.** (2024). Comparative Analysis of Shikonin and Alkannin Acyltransferases Reveals Their Functional Conservation in Boraginaceae. *Plant Cell Physiol* **65**:362–371.

**Ou, S., Su, W., Liao, Y., Chougule, K., Agda, J. R. A., Hellinga, A. J., Lugo, C. S. B., Elliott, T. A., Ware, D., Peterson, T., et al.** (2019). Benchmarking transposable element annotation methods for creation of a streamlined, comprehensive pipeline. *Genome Biol* **20**:275.

**Pertea, M., Kim, D., Pertea, G. M., Leek, J. T., and Salzberg, S. L.** (2016). Transcript-level expression analysis of RNA-seq experiments with HISAT, StringTie and Ballgown. *Nat Protoc* **11**:1650–1667.

**Radin, I., Mansilla, N., Rödel, G., and Steinebrunner, I.** (2015). The Arabidopsis COX11 Homolog is Essential for Cytochrome c Oxidase Activity. *Front. Plant Sci.* **6**.

**Ramos, C. S., and Kato, M. J.** (2009). Hydrolysis of methyl benzoate from *Piper arboreum* by *Naupactus bipes* beetle. *J. Braz. Chem. Soc.* **20**:560–563.

**Rishmawi, L., Pesch, M., Juengst, C., Schauss, A. C., Schrader, A., and Hülskamp, M.** (2014). Non-Cell-Autonomous Regulation of Root Hair Patterning Genes by WRKY75 in Arabidopsis. *Plant Physiol* **165**:186–195.

**Saier, M. H., Reddy, V. S., Moreno-Hagelsieb, G., Hendargo, K. J., Zhang, Y., Iddamsetty, V., Lam, K. J. K., Tian, N., Russum, S., Wang, J., et al.** (2021). The Transporter Classification Database (TCDB): 2021 update. *Nucleic Acids Res* **49**:D461–D467.

**Sato, S., Tabata, S., Hirakawa, H., Asamizu, E., Shirasawa, K., Isobe, S., Kaneko, T., Nakamura, Y., Shibata, D., Aoki, K., et al.** (2012). The tomato genome sequence provides insights into fleshy fruit evolution. *Nature* **485**:635–641.

**Seabold, S., and Perktold, J.** (2010). Statsmodels: Econometric and Statistical Modeling with Python.pp. 92–96. Austin, Texas.

**Simillion, C., Vandepoele, K., Montagu, M. C. E. V., Zabeau, M., and Peer, Y. V. de** (2002). The hidden duplication past of *Arabidopsis thaliana*. *PNAS* **99**:13627–13632.

**Song, W., Zhuang, Y., and Liu, T.** (2020). Potential role of two cytochrome P450s obtained from *Lithospermum erythrorhizon* in catalyzing the oxidation of geranylhydroquinone during Shikonin biosynthesis. *Phytochemistry* **175**:112375.

**Song, W., Zhuang, Y., and Liu, T.** (2021). CYP82AR Subfamily Proteins Catalyze C-1′ Hydroxylations of Deoxyshikonin in the Biosynthesis of Shikonin and Alkannin. *Org. Lett.* **23**:2455–2459.

**Stanke, M., Diekhans, M., Baertsch, R., and Haussler, D.** (2008). Using native and syntenically mapped cDNA alignments to improve *de novo* gene finding. *Bioinformatics* **24**:637–644.

**Suttiyut, T., Auber, R. P., Ghaste, M., Kane, C. N., McAdam, S. A. M., Wisecaver, J. H., and Widhalm, J. R.** (2022). Integrative analysis of the shikonin metabolic network identifies new gene connections and reveals evolutionary insight into shikonin biosynthesis. *Horticulture Research* **9**: uhab087.

**Tang, C.-Y., Li, S., Wang, Y.-T., and Wang, X.** (2020). Comparative genome/transcriptome analysis probes Boraginales’ phylogenetic position, WGDs in Boraginales, and key enzyme genes in the alkannin/shikonin core pathway. *Molecular Ecology Resources* **20**:228–241.

**Ueoka, H., Sasaki, K., Miyawaki, T., Ichino, T., Tatsumi, K., Suzuki, S., Yamamoto, H., Sakurai, N., Suzuki, H., Shibata, D., et al.** (2020). A Cytosol-Localized Geranyl Diphosphate Synthase from *Lithospermum erythrorhizon* and Its Molecular Evolution. *Plant Physiol* **182**:1933–1945.

**Virtanen, P., Gommers, R., Oliphant, T. E., Haberland, M., Reddy, T., Cournapeau, D., Burovski, E., Peterson, P., Weckesser, W., Bright, J., et al.** (2020). SciPy 1.0: fundamental algorithms for scientific computing in Python. *Nat Methods* **17**:261–272.

**Vishwanath, S. J., Delude, C., Domergue, F., and Rowland, O.** (2015). Suberin: biosynthesis, regulation, and polymer assembly of a protective extracellular barrier. *Plant Cell Rep* **34**:573–586.

**Vogt, T.** (2010). Phenylpropanoid biosynthesis. *Mol Plant* **3**:2–20.

**Wang, Y., Tang, H., DeBarry, J. D., Tan, X., Li, J., Wang, X., Lee, T., Jin, H., Marler, B., Guo, H., et al.** (2012). MCScanX: a toolkit for detection and evolutionary analysis of gene synteny and collinearity. *Nucleic Acids Res* **40**:e49.

**Wang, S., Wang, R., Liu, T., Lv, C., Liang, J., Kang, C., Zhou, L., Guo, J., Cui, G., Zhang, Y., et al.** (2019). CYP76B74 Catalyzes the 3″-Hydroxylation of Geranylhydroquinone in Shikonin Biosynthesis. *Plant Physiol.* **179**:402–414.

**Wang, X., Wang, C., Yang, M., Jie, W., Fazal, A., Fu, J., Yin, T., Cai, J., Liu, B., Lu, G., et al.** (2023). Genome-Wide Comparison and Functional Characterization of HMGR Gene Family Associated with Shikonin Biosynthesis in *Lithospermum erythrorhizon*. *International Journal of Molecular Sciences* **24**:12532.

**Wisecaver, J. H., Borowsky, A. T., Tzin, V., Jander, G., Kliebenstein, D. J., and Rokas, A.** (2017). A Global Coexpression Network Approach for Connecting Genes to Specialized Metabolic Pathways in Plants. *Plant Cell* **29**:944–959.

**Wolf, F. A., Angerer, P., and Theis, F. J.** (2018). SCANPY: large-scale single-cell gene expression data analysis. *Genome Biol* **19**:15.

**Wolock, S. L., Lopez, R., and Klein, A. M.** (2019). Scrublet: Computational Identification of Cell Doublets in Single-Cell Transcriptomic Data. *Cell Syst* **8**:281-291.e9.

**Wong, T. K. F., Ly-Trong, N., Ren, H., Demotte, P., Baños, H., Roger, A. J., Susko, E., Bielow, C., De Maio, N., Goldman, N., et al.** (2026). IQ-TREE 3: phylogenomic inference software using complex evolutionary models. *Mol Biol Evol* **43**:msag117.

**Xu, Y., Zhang, J., Ma, C., Lei, Y., Shen, G., Jin, J., Eaton, D. A. R., and Wu, J.** (2022). Comparative genomics of orobanchaceous species with different parasitic lifestyles reveals the origin and stepwise evolution of plant parasitism. *Molecular Plant* **15**:1384–1399.

**Yazaki, K., Kataoka, M., Honda, G., Severin, K., and Heide, L.** (1997). cDNA Cloning and Gene Expression of Phenylalanine Ammonia-Lyase in *Lithospermum erythrorhizon*. *Biosci. Biotechnol. Biochem.* **61**:1995–2003.

**Yazaki, K., Kunihisa, M., Fujisaki, T., and Sato, F.** (2002). Geranyl Diphosphate:4-Hydroxybenzoate Geranyltransferase from *Lithospermum erythrorhizon*. *Journal of Biological Chemistry* **277**: 6240–6246.

**Zappia, L., and Oshlack, A.** (2018). Clustering trees: a visualization for evaluating clusterings at multiple resolutions. *Gigascience* **7**:giy083.

**Zheng, G. X. Y., Terry, J. M., Belgrader, P., Ryvkin, P., Bent, Z. W., Wilson, R., Ziraldo, S. B., Wheeler, T. D., McDermott, G. P., Zhu, J., et al.** (2017). Massively parallel digital transcriptional profiling of single cells. *Nat Commun* **8**:14049.

### Supplemental Figures

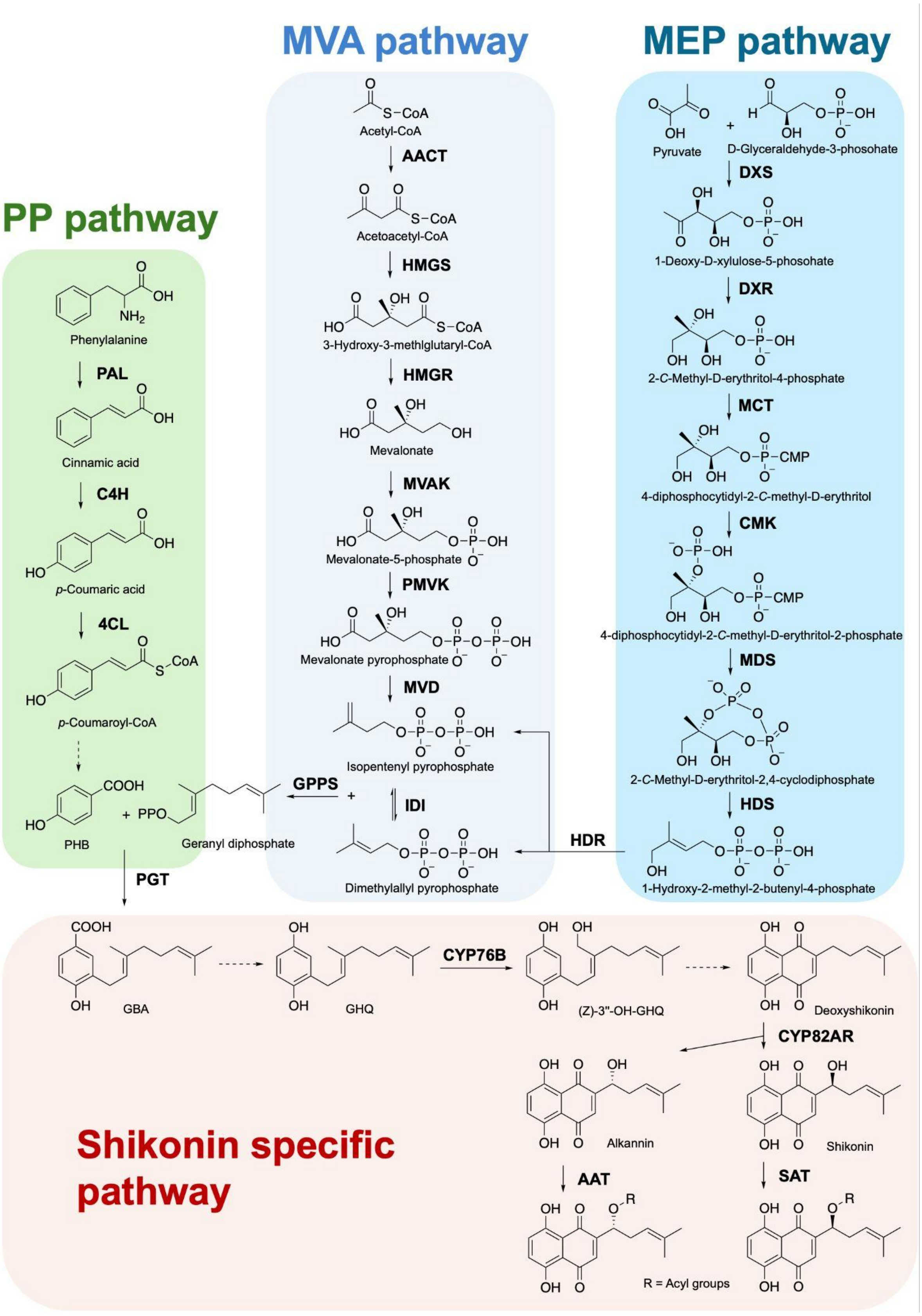

**Figure S1. Overview of the complete shikonin biosynthetic pathway.** Uncharacterized steps are shown with dotted arrows. MVA, mevalonate; MEP, 2-C-methyl-D-erythritol-4-phosphate; PP, phenylpropanoid; PAL, phenylalanine ammonia lyase; C4H, cinnamate 4-hydroxylase; 4CL, 4-coumarate-CoA ligase; AACT, acetoacetyl-CoA thiolase; HMGS, 3-hydroxy-3-methylglutaryl-CoA synthase; HMGR, 3-hydroxy-3-methylglutaryl-CoA reductase; MVAK, mevalonate 5-phosphokinase; PMVK, 5-phosphomevalonate phosphokinase; MVD, mevalonate diphosphate decarboxylase; IDI, isopentenyl diphosphate isomerase; DXS, 1-deoxy-D-xylulose-5-phosphate synthase; DXR, 1-deoxy-D-xylulose-5-phosphate reductoisomerase; MCT, 2-C-methyl-D-erythritol-4-phosphate cytidylyltransferase; CMK, 4-diphosphocytidyl-2-C-methyl-D-erythritol 2-phosphokinase; MDS, 2-C-methyl-D-erythritol 2,4-cyclodiphosphate synthase; HDS, 1-hydroxy-2-methyl-2-butenyl-diphosphate synthase; HDR, 1-hydroxy-2-methyl-2-(E)-butenyl-4-diphosphate reductase; GPPS, geranyl diphosphate synthase; PGT, 4-hydroxybenzoate-3-geranyltransferase; SAT: shikonin acyltransferases; AAT, alkannin acyltransferases.

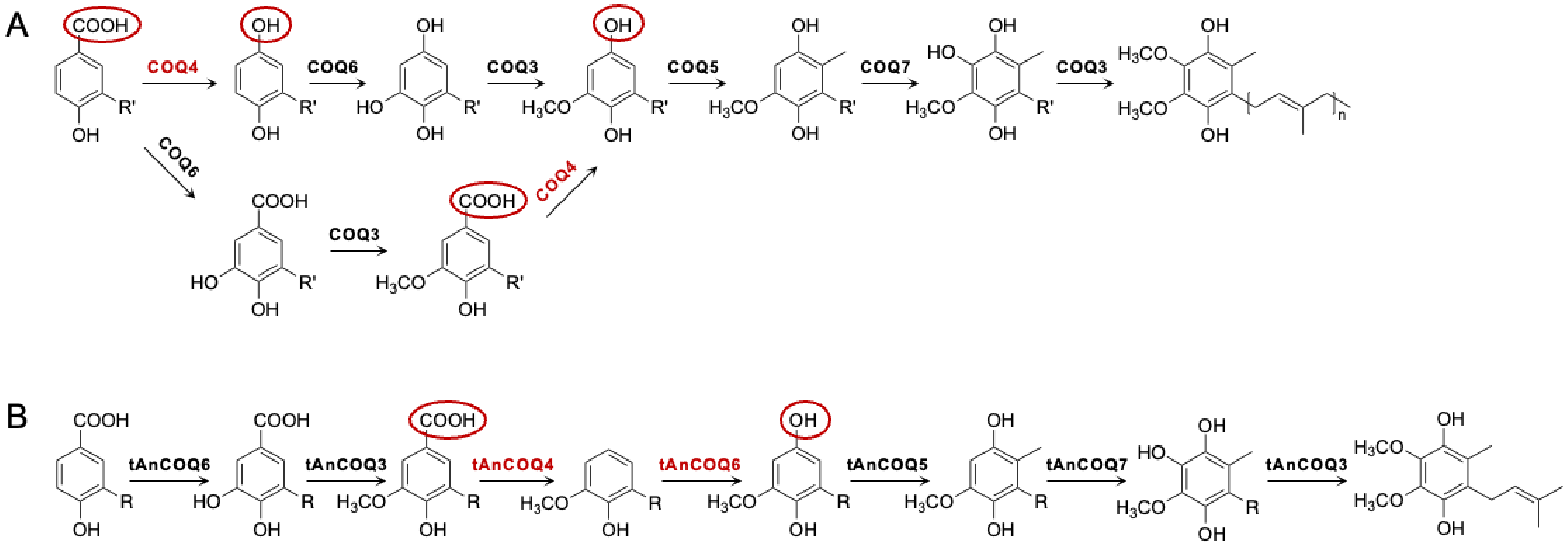


**Figure S2. Proposed models for C1 modification in the eukaryotic CoQ biosynthetic pathway.** (A) Model in which COQ4 catalyzes oxidative decarboxylation. Based on the accumulation of the polyprenylated *p*-hydroxybenzoate after *COQ4* knockout in yeast, this model proposes that COQ4 may first catalyze oxidative decarboxylation at the C1 position, followed by C5 modification by COQ6 and COQ3. Alternatively, COQ6 and COQ3 may act before COQ4. The polyprenyl chain length is denoted by $n$ ($n = 6$ in *S. cerevisiae* and $n = 10$ in humans). (B) Model in which tAnCOQ4 catalyzes only decarboxylation. Based on heterologous expression of the tetrapod ancestral gene *tAnCOQ4* and in vitro enzymatic assays, this model suggests that COQ4 catalyzes only the decarboxylation reaction, whereas the subsequent hydroxylation reaction may be mediated by tAnCOQ6 or other hydroxylases.

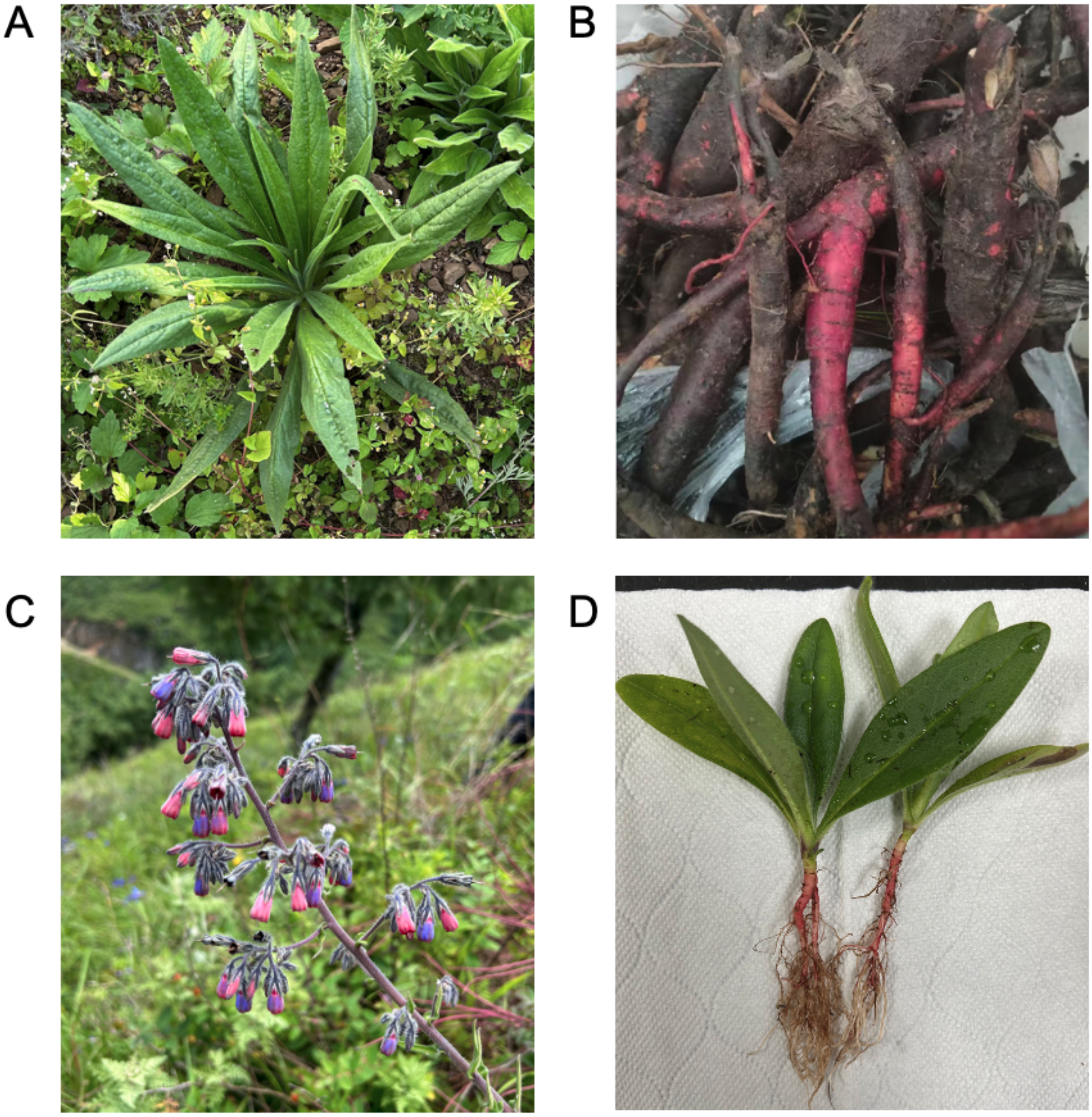


**Figure S3. Field and greenhouse-grown materials of *O. paniculata*.** (A) Leaves of a mature plant growing in the field at the collection site in Huize County, Yunnan, China. (B) Field-collected roots showing the characteristic reddish-purple pigmentation associated with shikonin accumulation. (C) Flowering branch of a field-grown plant. (D) Three-month-old greenhouse-grown seedlings, with roots from plants at this stage used for single-nucleus RNA sequencing.

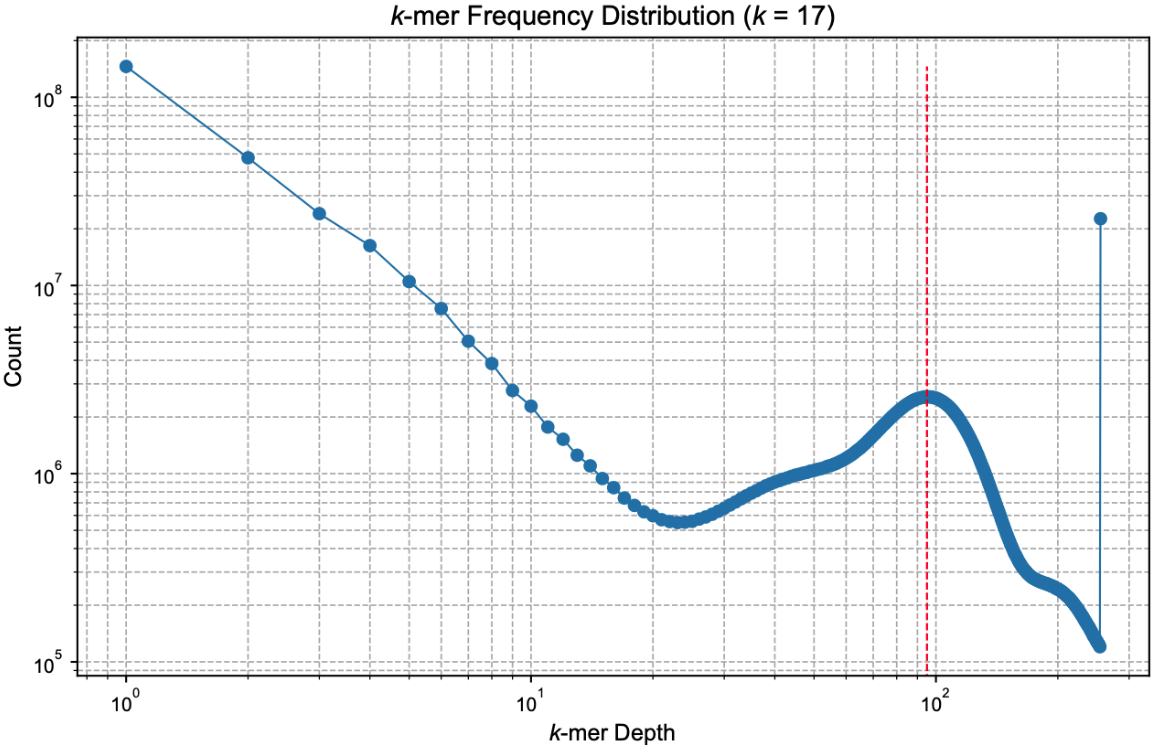


| Model | Estimated Genome Size | Heterozygous Ratio | Repeat Structure Ratio |
| --- | --- | --- | --- |
| H0 | 858.52 Mb | - | 79.39% |
| H1 | 858.54 Mb | 0.55% | 81.97% |

**Figure S4. Genome survey analysis of *O. paniculata* using 17-mer frequency distribution.** The x-axis represents k-mer depth and the y-axis represents the number of observed k-mers. The major peak around 100× indicates the expected sequencing depth of homozygous genomic regions. The red dashed line marks the inferred main peak position used for genome size estimation. Genome size estimates under the homozygous model (H0) and heterozygous model (H1) are shown in the table below.

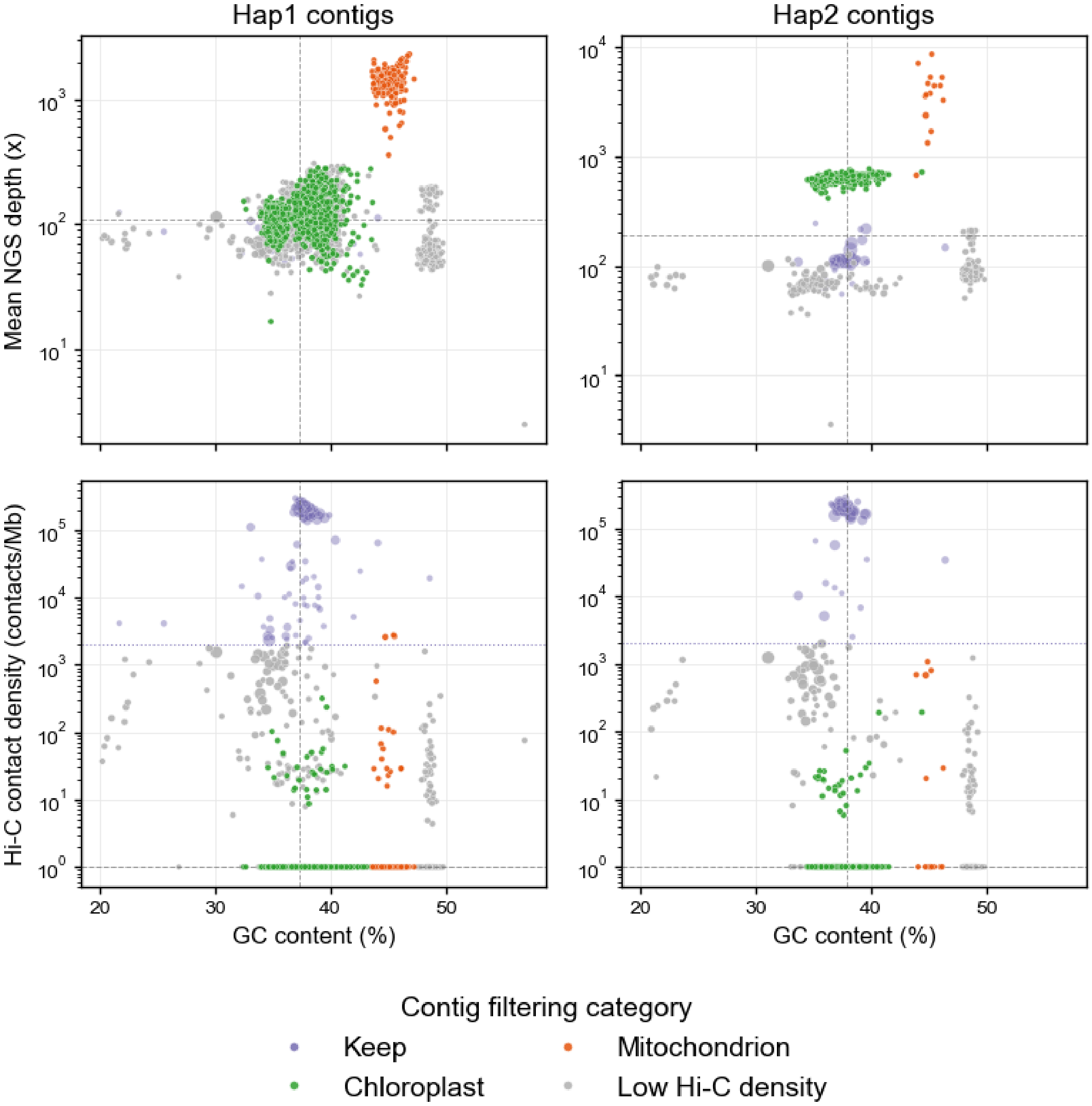


**Figure S5. Contig-level filtering of haplotype assemblies using GC content, short-read depth, organelle similarity, and Hi-C contact density.**

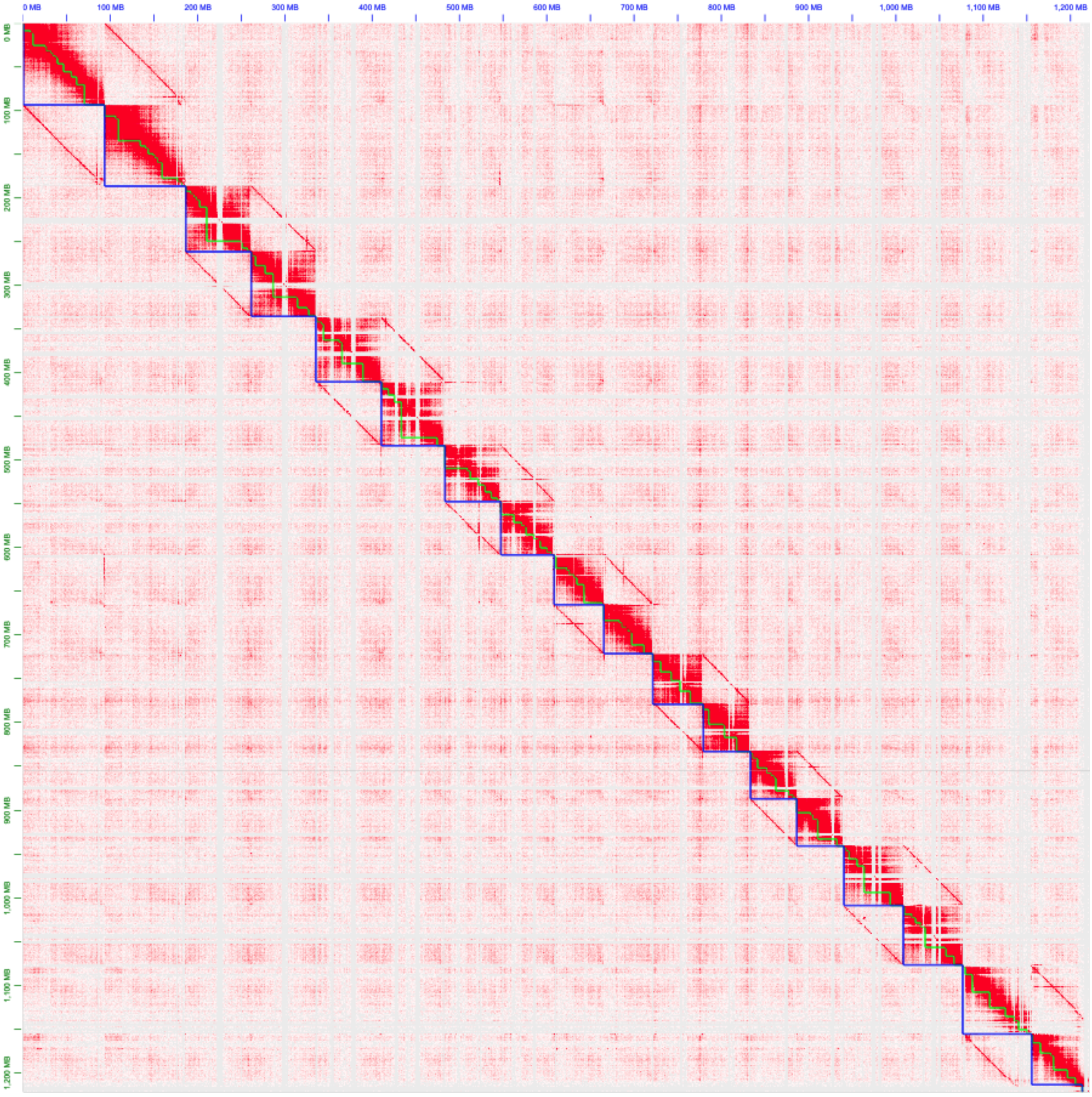


**Figure S6. Hi-C contact map of the *O. paniculata*.** The blue edges of each square indicate the range of the chromosome. The serrated green lines represent the contig fragments.

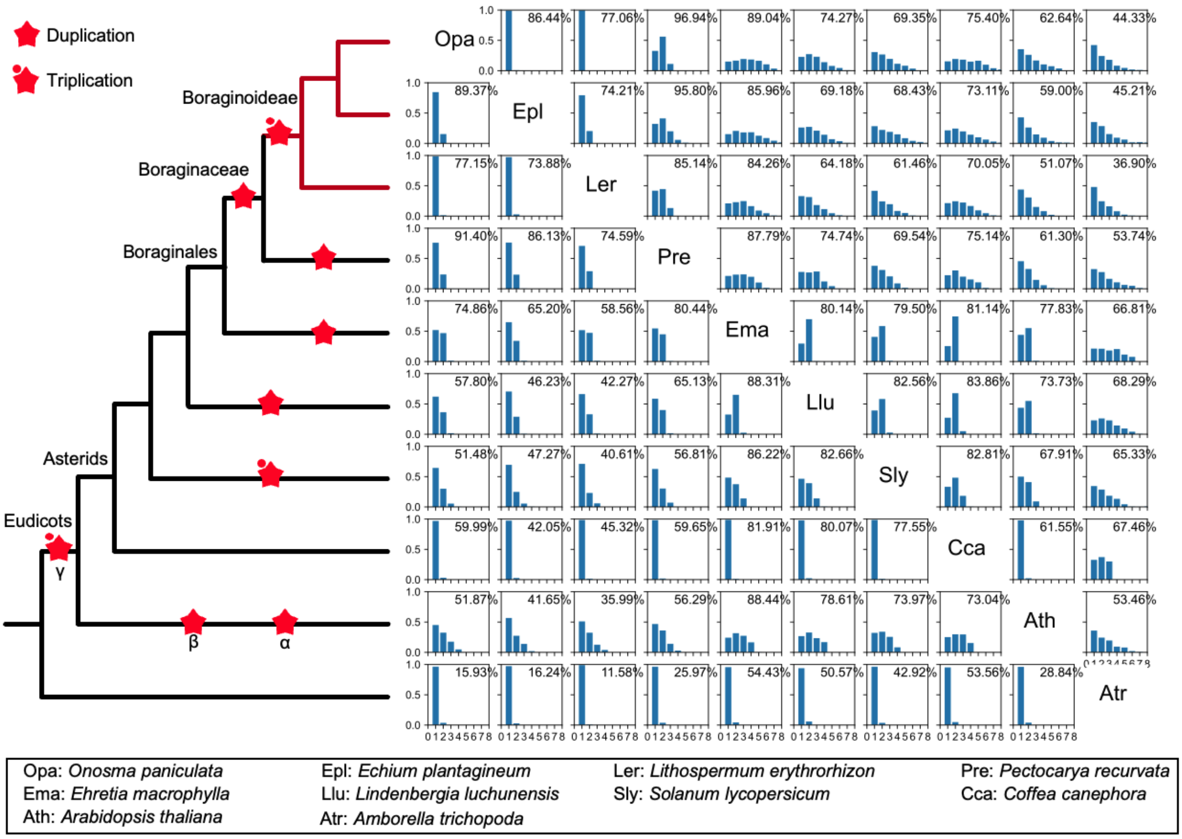


**Figure S7. Inferred paleopolyploidization events in *O. paniculata* and selected representative plant lineages.**

Left, phylogenetic framework of *O. paniculata* and nine representative angiosperm species used for comparative genomic analysis. The red branches indicate the Boraginoideae lineage. Red stars denote inferred whole-genome duplication events, whereas red stars with dots denote inferred whole-genome triplication events. The γ event shared by core eudicots and the α/β duplications in *Arabidopsis thaliana* are also indicated. Right, histogram matrix showing the coverage depths of orthologous collinear fragments (OCFs) from pairwise species comparisons. For each species pair, OCFs were mapped to each species, and the resulting histograms show the distribution of OCF coverage depth in the target genome. In each small histogram, the x axis represents the coverage depth of OCFs, and the y axis represents relative frequency. The species listed by column corresponds to the mapping-target genome. For each species listed by row, higher maximum OCF coverage depths in histograms where other species serve as mapping targets indicate that multiple collinear fragments from the row species correspond to regions in the target genome, thereby reflecting the relative ploidy of the row species. The percentage in the upper-right corner of each histogram indicates the proportion of genes in the target species covered by OCFs. Species abbreviations are shown below the figure.

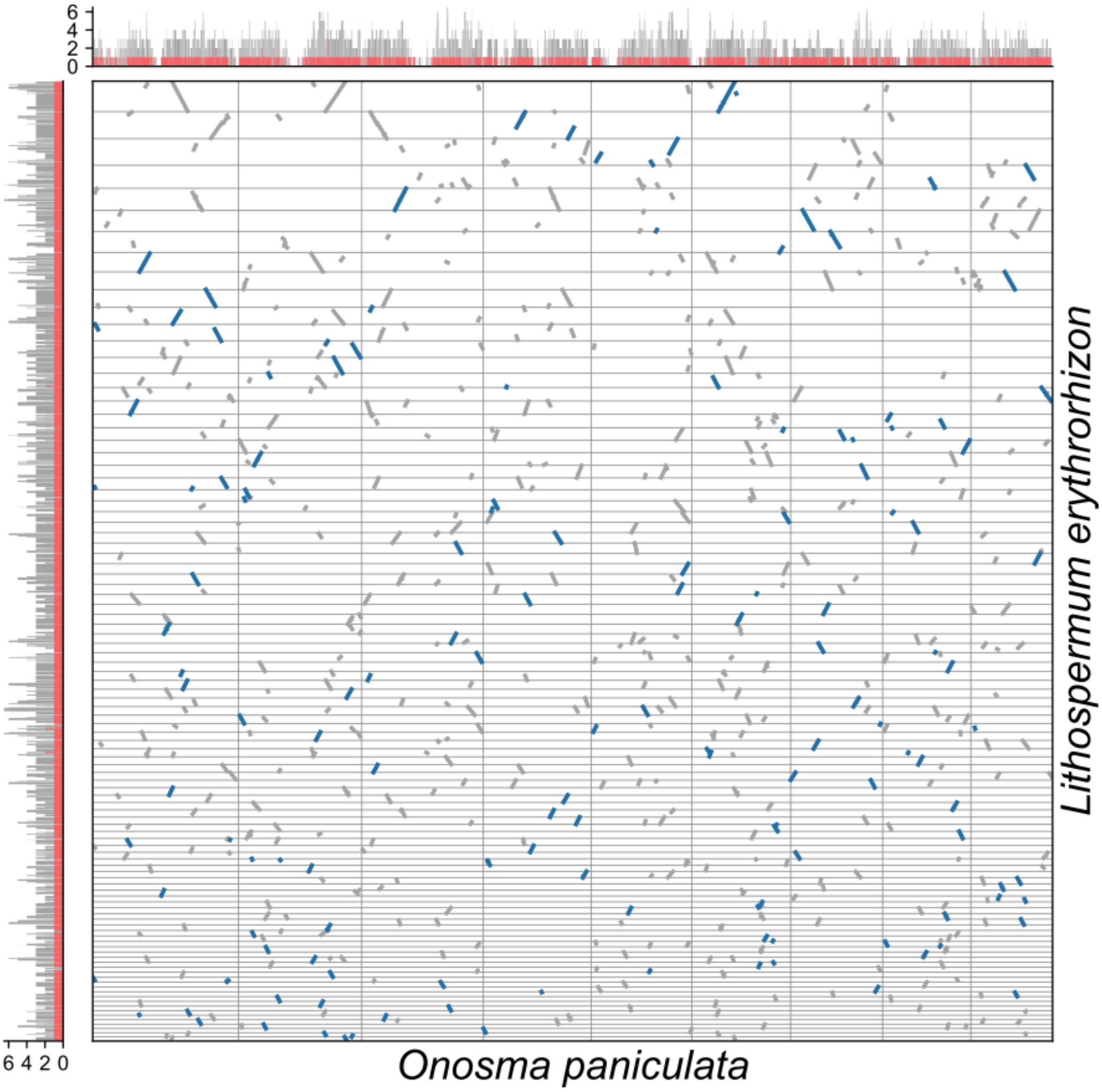


**Figure S8. Collinearity dot plot between *O. paniculata* and *Lithospermum erythrorhizon*.** Dot plot showing collinear fragments between two representative species. The x and y axes represent gene-order positions in the two genomes. Gray segments indicate all detected collinear fragments, and blue segments indicate orthologous collinear fragments (OCFs). The marginal plots along the top and left show collinear fragments coverage depth in the corresponding genomes, with gray representing all collinear fragments and red representing OCFs.

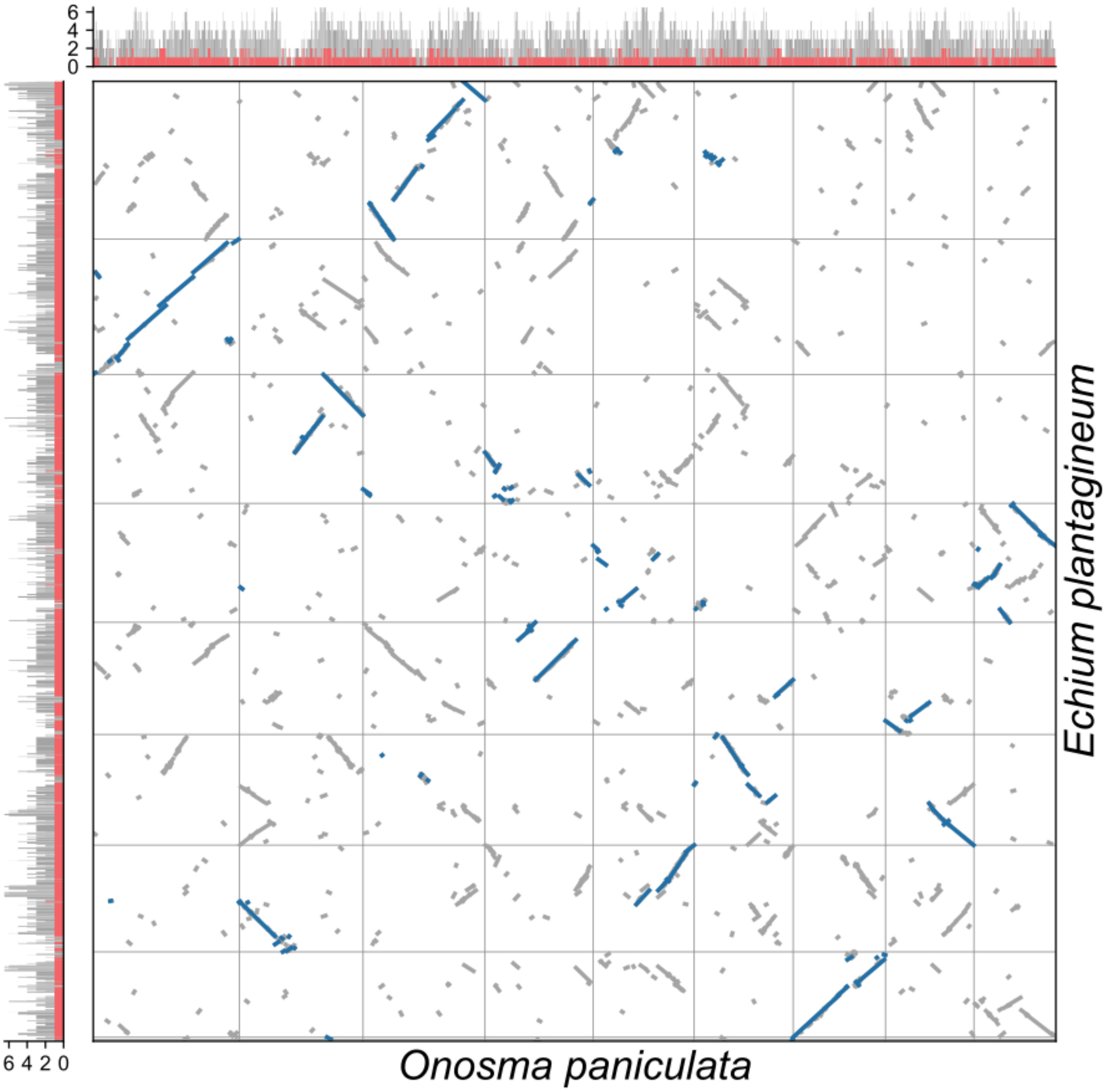


**Figure S9. Collinearity dot plot between *O. paniculata* and *Echium plantagineum*.** Dot plot showing collinear fragments between two representative species. The x and y axes represent gene-order positions in the two genomes. Gray segments indicate all detected collinear fragments, and blue segments indicate orthologous collinear fragments (OCFs). The marginal plots along the top and left show collinear fragments coverage depth in the corresponding genomes, with gray representing all collinear fragments and red representing OCFs.

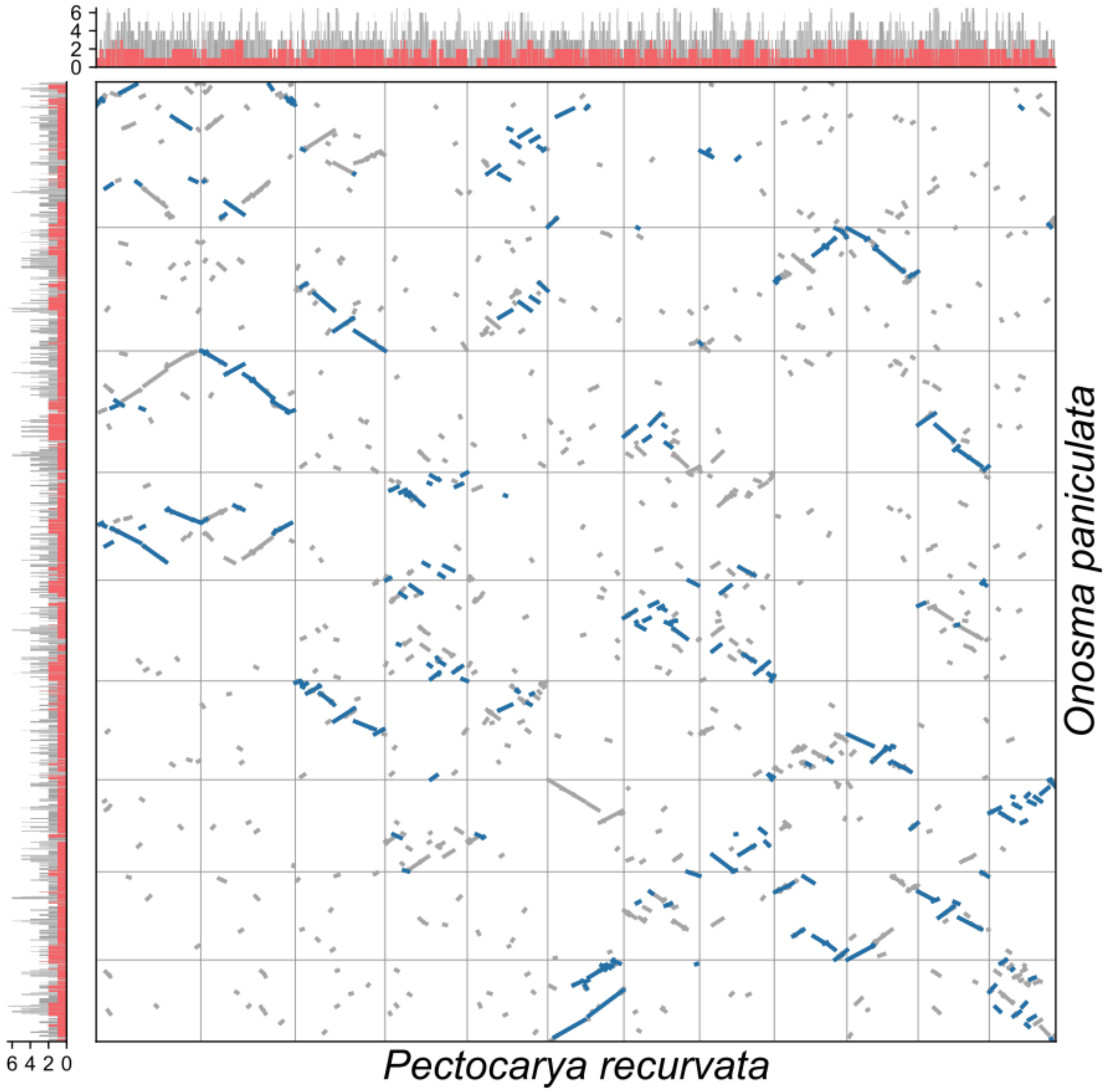


**Figure S10. Collinearity dot plot between *O. paniculata* and *Pectocarya recurvata*.** Dot plot showing collinear fragments between two representative species. The x and y axes represent gene-order positions in the two genomes. Gray segments indicate all detected collinear fragments, and blue segments indicate orthologous collinear fragments (OCFs). The marginal plots along the top and left show collinear fragments coverage depth in the corresponding genomes, with gray representing all collinear fragments and red representing OCFs.

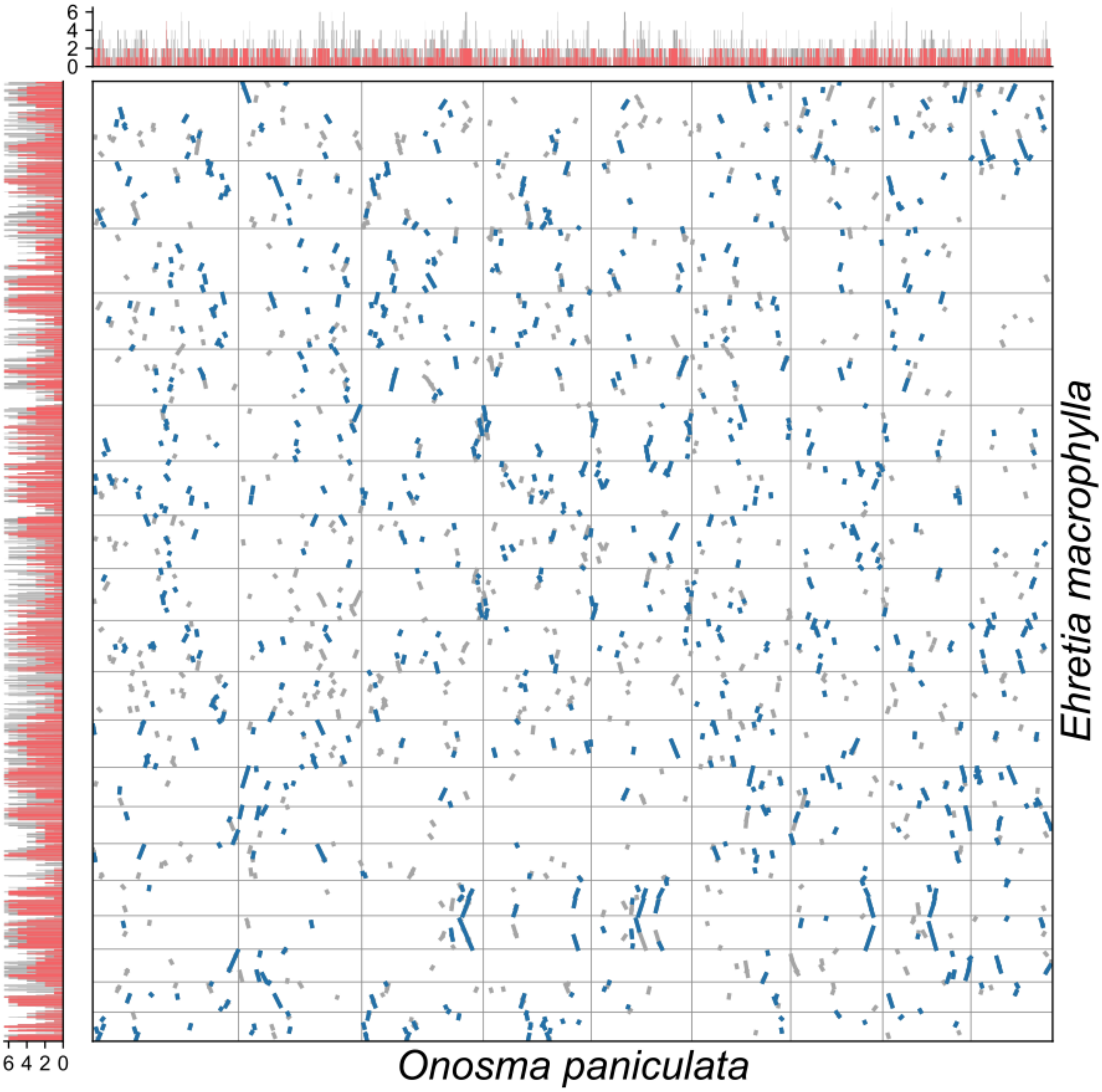


**Figure S11. Collinearity dot plot between *O. paniculata* and *Ehretia macrophylla*.** Dot plot showing collinear fragments between two representative species. The x and y axes represent gene-order positions in the two genomes. Gray segments indicate all detected collinear fragments, and blue segments indicate orthologous collinear fragments (OCFs). The marginal plots along the top and left show collinear fragments coverage depth in the corresponding genomes, with gray representing all collinear fragments and red representing OCFs.

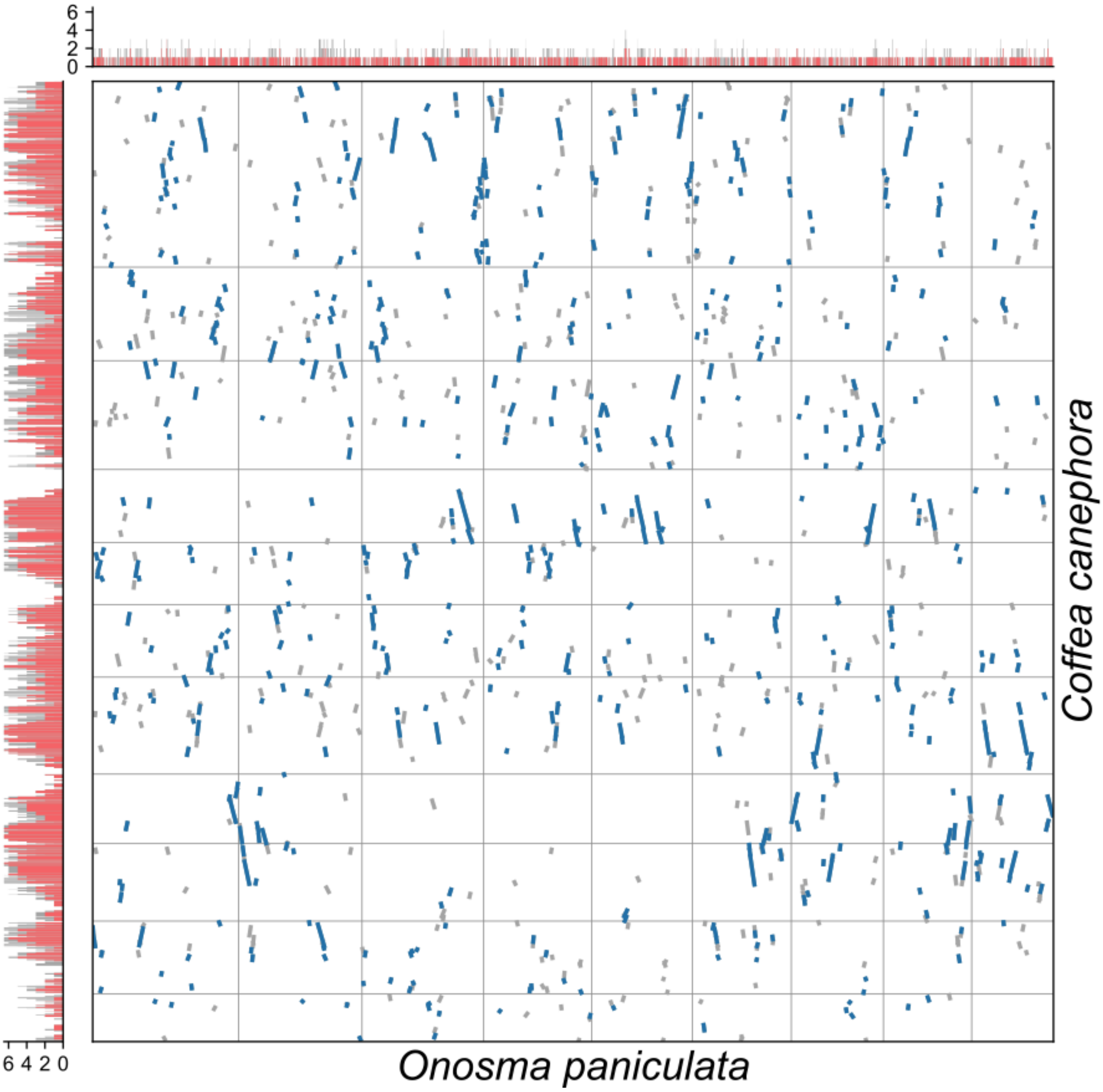


**Figure S12. Collinearity dot plot between *O. paniculata* and *Coffea canephora*.** Dot plot showing collinear fragments between two representative species. The x and y axes represent gene-order positions in the two genomes. Gray segments indicate all detected collinear fragments, and blue segments indicate orthologous collinear fragments (OCFs). The marginal plots along the top and left show collinear fragments coverage depth in the corresponding genomes, with gray representing all collinear fragments and red representing OCFs.

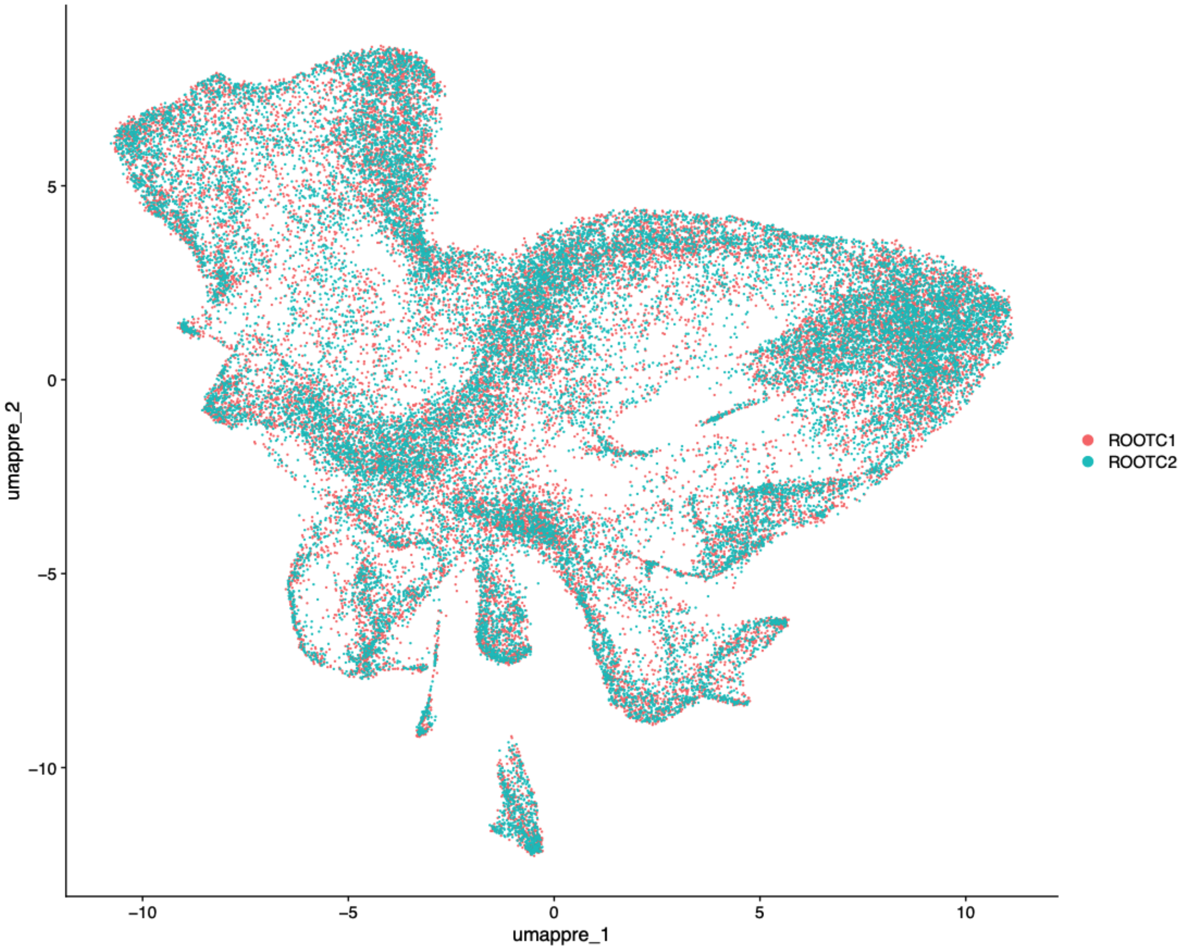


**Figure S13. UMAP visualization of sample mixing between two root single-nucleus RNA-seq replicates before anchor-based integration.**

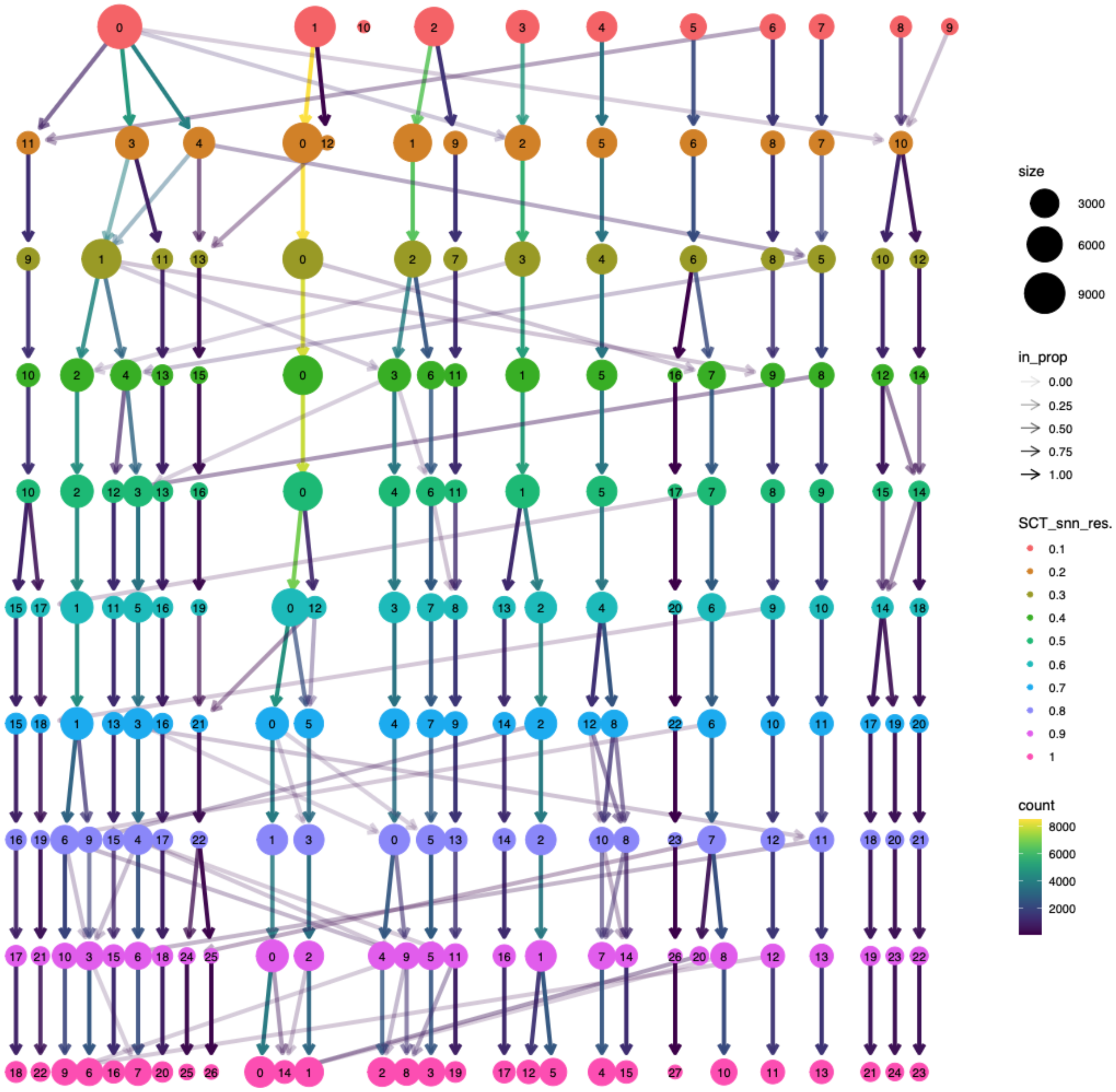



**Figure S14. Clustree analysis of root single-nucleus clustering across resolutions.** Clustree visualization of Seurat shared nearest-neighbor clustering across resolutions from 0.1 to 1.0 for the merged root single-nucleus dataset. Nodes represent clusters, node size indicates the number of nuclei, edges show cluster relationships between adjacent resolutions, edge color indicates the number of shared nuclei, and edge transparency indicates the proportion of nuclei transferred. Based on cluster stability and biological interpretability, resolution 0.4 was selected for downstream analyses.

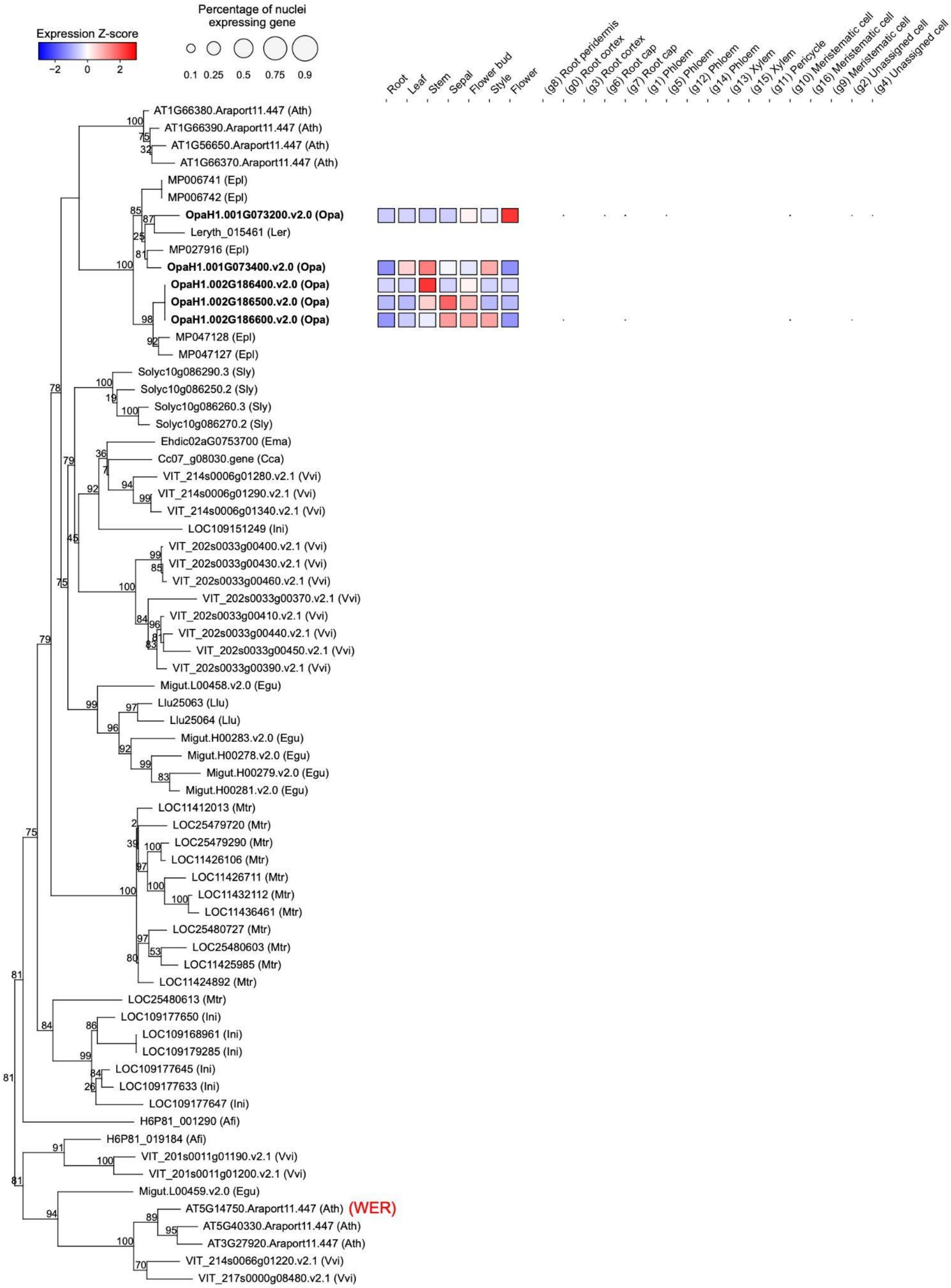


**Figure S15. Phylogenetic relationship and expression pattern of the *WER* orthogroup.** The left panel shows the gene tree of the orthogroup containing the Arabidopsis marker gene *WER*, highlighted in red. The *O. paniculata* ortholog is highlighted in bold. Bootstrap support values are shown at internal nodes. The right panel shows the expression profile of the *O. paniculata* ortholog across bulk RNA-seq tissues and root single-nucleus RNA-seq clusters. Squares indicate bulk tissue expression, and circles indicate expression across root cell clusters. Color represents scaled expression level (Z-score), and circle size represents the percentage of nuclei expressing the gene in each cluster. Cluster 8, annotated as a putative periderm-like cell cluster, is labeled as g8. Species abbreviations in parentheses after gene names are as follows: Opa, *Onosma paniculata*; Ler, *Lithospermum erythrorhizon*; Epl, *Echium plantagineum*; Pre, *Pectocarya recurvata*; Ema, *Ehretia macrophylla*; Llu, *Lindenbergia luchunensis*; Egu, *Erythranthe guttata*; Ini, *Ipomoea nil*; Sly, *Solanum lycopersicum*; Cca, *Coffea canephora*; Mtr, *Medicago truncatula*; Ath, *Arabidopsis thaliana*; Vvi, *Vitis vinifera*; Zma, *Zea mays*; Osa, *Oryza sativa*; Afi, *Aristolochia fimbriata*; Atr, *Amborella trichopoda*.

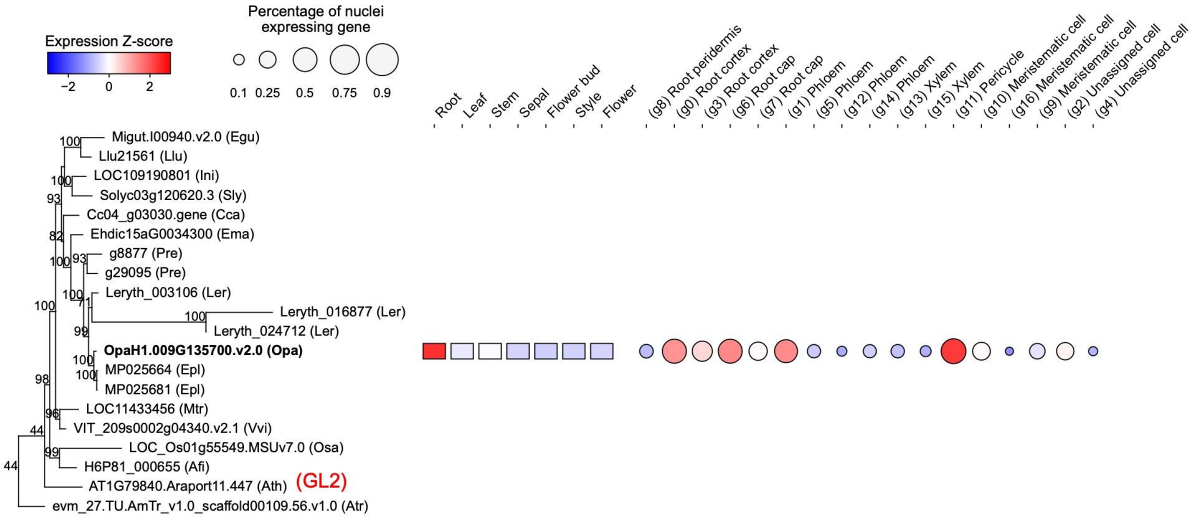



**Figure S16. Phylogenetic relationship and expression pattern of the *GL2* orthogroup.** The left panel shows the gene tree of the orthogroup containing the Arabidopsis marker gene *GL2*, highlighted in red. The *O. paniculata* ortholog is highlighted in bold. Bootstrap support values are shown at internal nodes. The right panel shows the expression profile of the *O. paniculata* ortholog across bulk RNA-seq tissues and root single-nucleus RNA-seq clusters. Squares indicate bulk tissue expression, and circles indicate expression across root cell clusters. Color represents scaled expression level (Z-score), and circle size represents the percentage of nuclei expressing the gene in each cluster. Cluster 8, annotated as a putative periderm-like cell cluster, is labeled as g8. Species abbreviations in parentheses after gene names are as follows: Opa, *Onosma paniculata*; Ler, *Lithospermum erythrorhizon*; Epl, *Echium plantagineum*; Pre, *Pectocarya recurvata*; Ema, *Ehretia macrophylla*; Llu, *Lindenbergia luchunensis*; Egu, *Erythranthe guttata*; Ini, *Ipomoea nil*; Sly, *Solanum lycopersicum*; Cca, *Coffea canephora*; Mtr, *Medicago truncatula*; Ath, *Arabidopsis thaliana*; Vvi, *Vitis vinifera*; Zma, *Zea mays*; Osa, *Oryza sativa*; Afi, *Aristolochia fimbriata*; Atr, *Amborella trichopoda*.

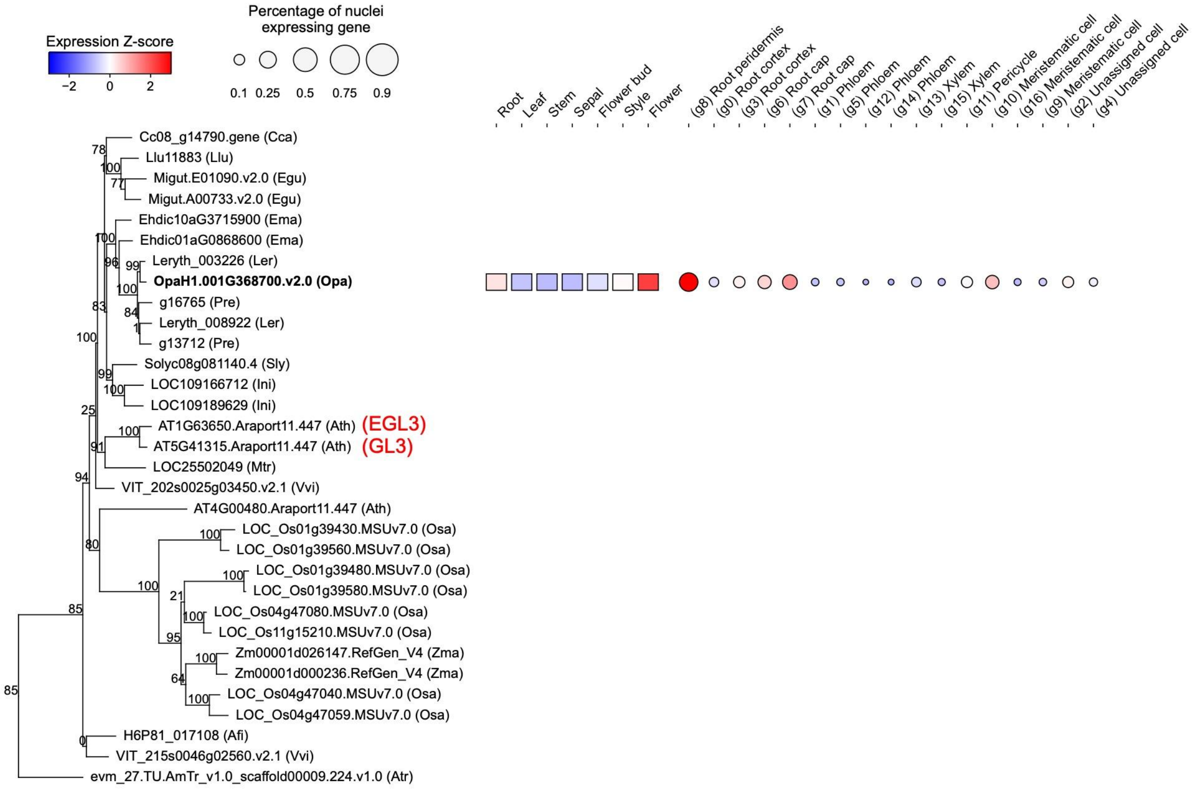


**Figure S17. Phylogenetic relationship and expression pattern of the *GL3/EGL3* orthogroup.** The left panel shows the gene tree of the orthogroup containing the Arabidopsis marker *GL3* and *EGL3*, highlighted in red. The *O. paniculata* ortholog is highlighted in bold. Bootstrap support values are shown at internal nodes. The right panel shows the expression profile of the *O. paniculata* ortholog across bulk RNA-seq tissues and root single-nucleus RNA-seq clusters. Squares indicate bulk tissue expression, and circles indicate expression across root cell clusters. Color represents scaled expression level (Z-score), and circle size represents the percentage of nuclei expressing the gene in each cluster. Cluster 8, annotated as a putative periderm-like cell cluster, is labeled as g8. Species abbreviations in parentheses after gene names are as follows: Opa, *Onosma paniculata*; Ler, *Lithospermum erythrorhizon*; Epl, *Echium plantagineum*; Pre, *Pectocarya recurvata*; Ema, *Ehretia macrophylla*; Llu, *Lindenbergia luchunensis*; Egu, *Erythranthe guttata*; Ini, *Ipomoea nil*; Sly, *Solanum lycopersicum*; Cca, *Coffea canephora*; Mtr, *Medicago truncatula*; Ath, *Arabidopsis thaliana*; Vvi, *Vitis vinifera*; Zma, *Zea mays*; Osa, *Oryza sativa*; Afi, *Aristolochia fimbriata*; Atr, *Amborella trichopoda*.

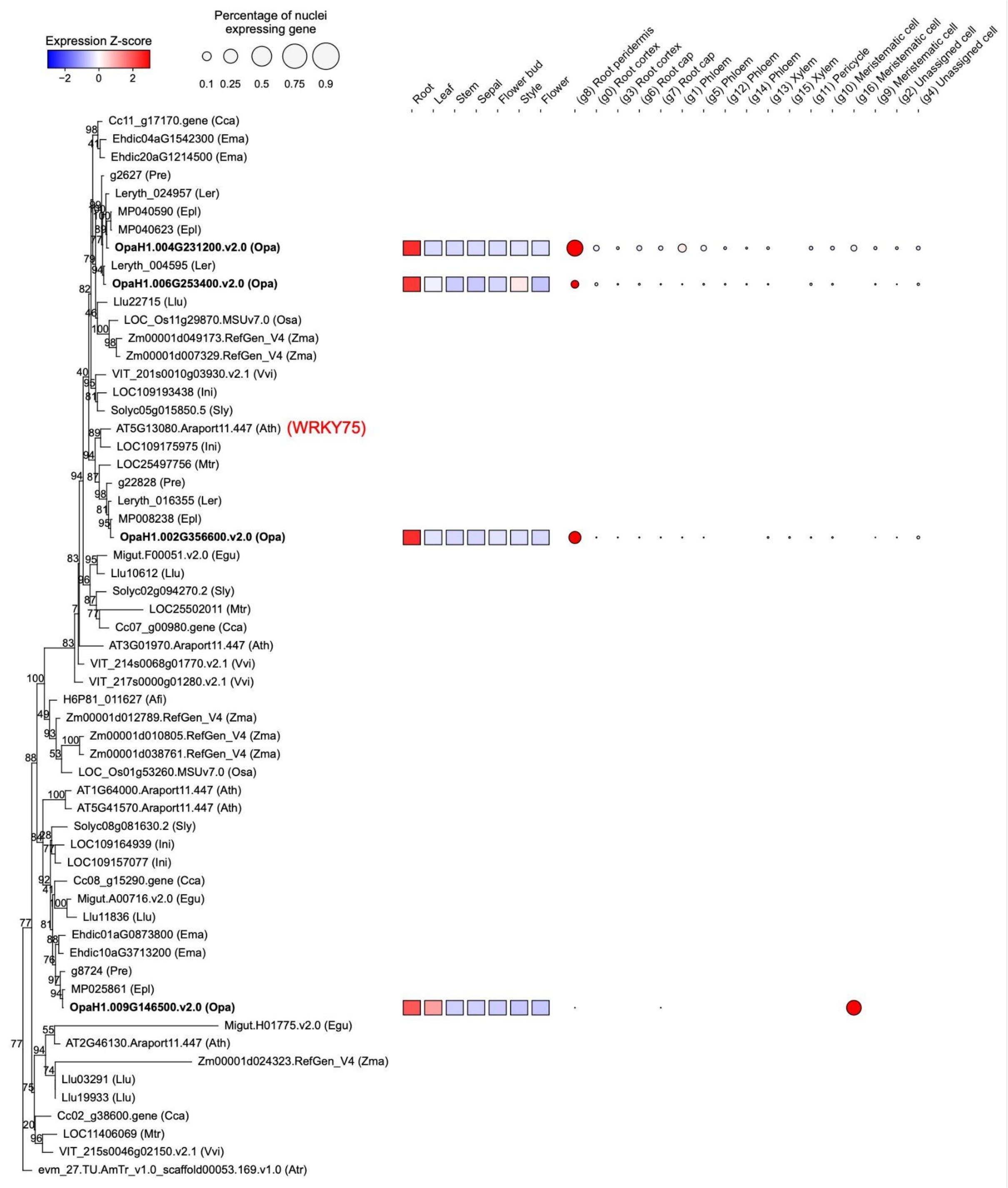


**Figure S18. Phylogenetic relationship and expression pattern of the *WRKY75* orthogroup.** The left panel shows the gene tree of the orthogroup containing the Arabidopsis marker gene *WRKY75*, highlighted in red. The *O. paniculata* ortholog is highlighted in bold. Bootstrap support values are shown at internal nodes. The right panel shows the expression profile of the *O. paniculata* ortholog across bulk RNA-seq tissues and root single-nucleus RNA-seq clusters. Squares indicate bulk tissue expression, and circles indicate expression across root cell clusters. Color represents scaled expression level

(Z-score), and circle size represents the percentage of nuclei expressing the gene in each cluster. Cluster 8, annotated as a putative periderm-like cell cluster, is labeled as g8. Species abbreviations in parentheses after gene names are as follows: Opa, *Onosma paniculata*; Ler, *Lithospermum erythrorhizon*; Epl, *Echium plantagineum*; Pre, *Pectocarya recurvata*; Ema, *Ehretia macrophylla*; Llu, *Lindenbergia luchunensis*; Egu, *Erythranthe guttata*; Ini, *Ipomoea nil*; Sly, *Solanum lycopersicum*; Cca, *Coffea canephora*; Mtr, *Medicago truncatula*; Ath, *Arabidopsis thaliana*; Vvi, *Vitis vinifera*; Zma, *Zea mays*; Osa, *Oryza sativa*; Afi, *Aristolochia fimbriata*; Atr, *Amborella trichopoda*.

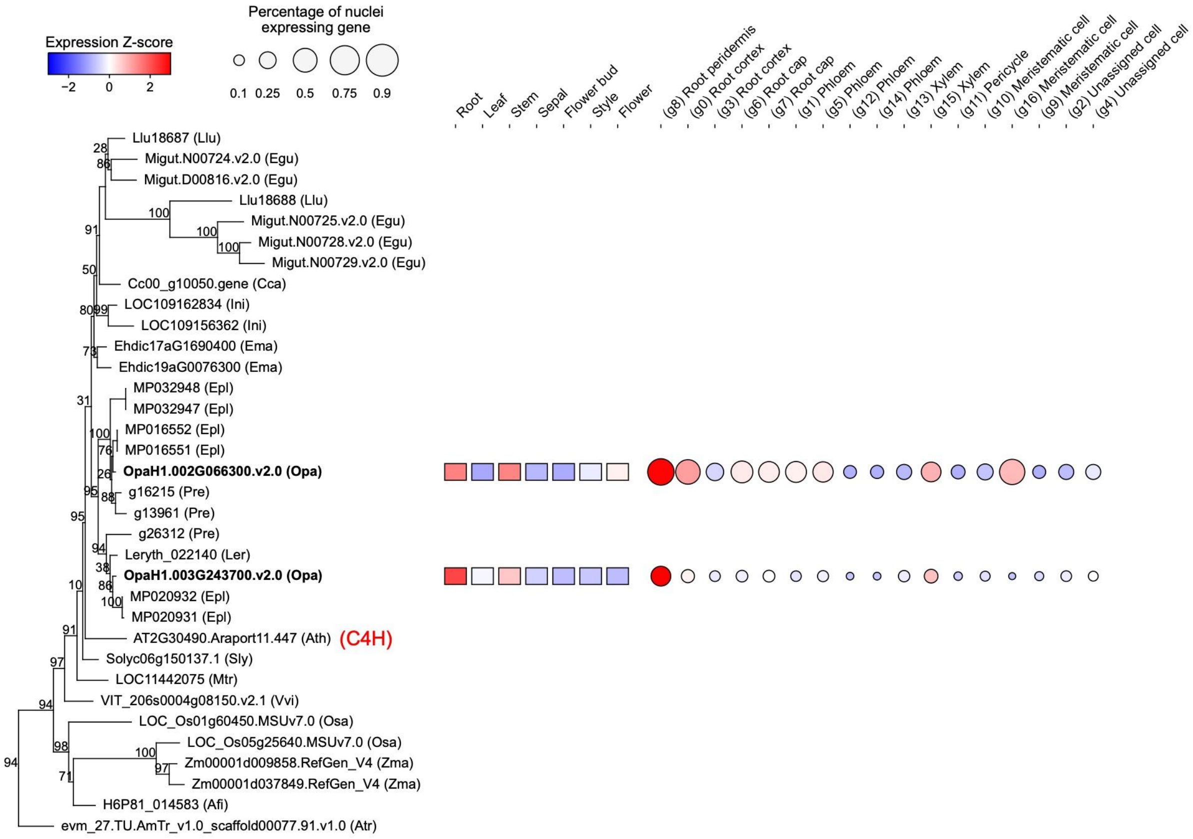


**Figure S19. Phylogenetic relationship and expression pattern of the *C4H* orthogroup.** The left panel shows the gene tree of the orthogroup containing the Arabidopsis marker gene *C4H*, highlighted in red. The *O. paniculata* ortholog is highlighted in bold. Bootstrap support values are shown at internal nodes. The right panel shows the expression profile of the *O. paniculata* ortholog across bulk RNA-seq tissues and root single-nucleus RNA-seq clusters. Squares indicate bulk tissue expression, and circles indicate expression across root cell clusters. Color represents scaled expression level (Z-score), and circle size represents the percentage of nuclei expressing the gene in each cluster. Cluster 8, annotated as a putative periderm-like cell cluster, is labeled as g8. Species abbreviations in parentheses after gene names are as follows: Opa, *Onosma paniculata*; Ler, *Lithospermum erythrorhizon*; Epl, *Echium plantagineum*; Pre, *Pectocarya recurvata*; Ema, *Ehretia macrophylla*; Llu, *Lindenbergia luchunensis*; Egu, *Erythranthe guttata*; Ini, *Ipomoea nil*; Sly, *Solanum lycopersicum*; Cca, *Coffea canephora*; Mtr, *Medicago truncatula*; Ath, *Arabidopsis thaliana*; Vvi, *Vitis vinifera*; Zma, *Zea mays*; Osa, *Oryza sativa*; Afi, *Aristolochia fimbriata*; Atr, *Amborella trichopoda*.

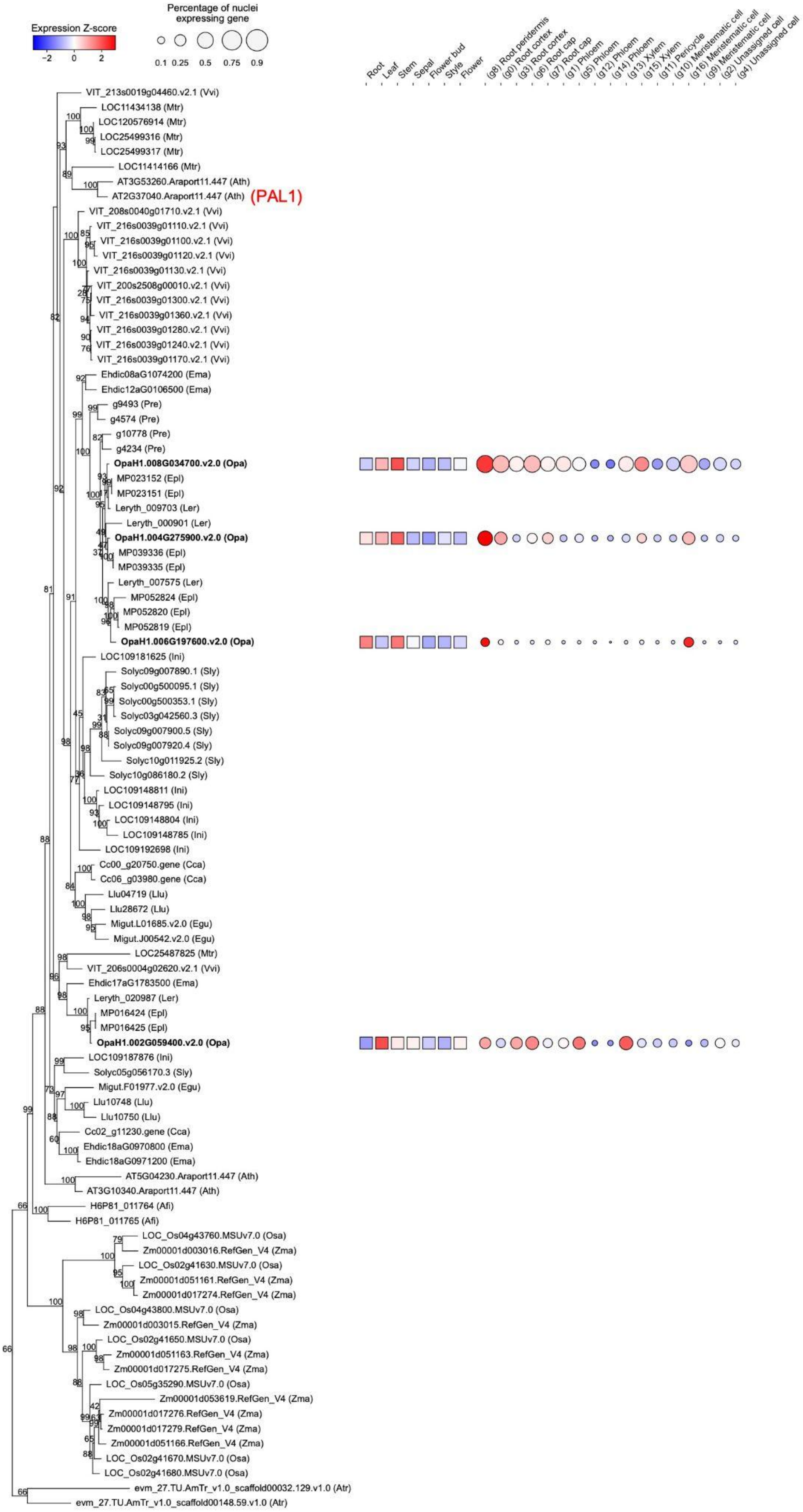

Expression Z-score
−2 0 2
Percentage of nuclei expressing gene
0.1 0.25 0.5 0.75 0.9
Root
Leaf
Stem
Sepal
Flower bud
Style
Flower
(g8) Root peridermis
(g0) Root cortex
(g3) Root cortex
(g6) Root cap
(g7) Root cap
(g1) Phloem
(g5) Phloem
(g12) Phloem
(g14) Phloem
(g13) Xylem
(g15) Xylem
(g11) Pericycle
(g10) Meristematic cell
(g16) Meristematic cell
(g9) Meristematic cell
(g2) Unassigned cell
(g4) Unassigned cell
VIT_213s0019g04460.v2.1 (Vvi)
LOC11434138 (Mtr)
LOC120576914 (Mtr)
LOC25499316 (Mtr)
LOC25499317 (Mtr)
LOC11414166 (Mtr)
AT3G53260.Araport11.447 (Ath)
AT2G37040.Araport11.447 (Ath) (PAL1)
VIT_208s0040g01710.v2.1 (Vvi)
VIT_216s0039g01110.v2.1 (Vvi)
VIT_216s0039g01100.v2.1 (Vvi)
VIT_216s0039g01120.v2.1 (Vvi)
VIT_216s0039g01130.v2.1 (Vvi)
VIT_200s2508g00010.v2.1 (Vvi)
VIT_216s0039g01300.v2.1 (Vvi)
VIT_216s0039g01360.v2.1 (Vvi)
VIT_216s0039g01280.v2.1 (Vvi)
VIT_216s0039g01240.v2.1 (Vvi)
VIT_216s0039g01170.v2.1 (Vvi)
Ehdic08aG1074200 (Ema)
Ehdic12aG0106500 (Ema)
g9493 (Pre)
g4574 (Pre)
g10778 (Pre)
g4234 (Pre)
**OpaH1.008G034700.v2.0 (Opa)**
MP023152 (Epl)
MP023151 (Epl)
Leryth_009703 (Ler)
Leryth_000901 (Ler)
**OpaH1.004G275900.v2.0 (Opa)**
MP039336 (Epl)
MP039335 (Epl)
Leryth_007575 (Ler)
MP052824 (Epl)
MP052820 (Epl)
MP052819 (Epl)
**OpaH1.006G197600.v2.0 (Opa)**
LOC109181625 (Ini)
Solyc09g007890.1 (Sly)
Solyc00g500095.1 (Sly)
Solyc00g500353.1 (Sly)
Solyc03g042560.3 (Sly)
Solyc09g007900.5 (Sly)
Solyc09g007920.4 (Sly)
Solyc10g011925.2 (Sly)
Solyc10g086180.2 (Sly)
LOC109148811 (Ini)
LOC109148795 (Ini)
LOC109148804 (Ini)
LOC109148785 (Ini)
LOC109192698 (Ini)
Cc00_g20750.gene (Cca)
Cc06_g03980.gene (Cca)
Llu04719 (Llu)
Llu28672 (Llu)
Migut.L01685.v2.0 (Egu)
Migut.J00542.v2.0 (Egu)
LOC25487825 (Mtr)
VIT_206s0004g02620.v2.1 (Vvi)
Ehdic17aG1783500 (Ema)
Leryth_020987 (Ler)
MP016424 (Epl)
MP016425 (Epl)
**OpaH1.002G059400.v2.0 (Opa)**
LOC109187876 (Ini)
Solyc05g056170.3 (Sly)
Migut.F01977.v2.0 (Egu)
Llu10748 (Llu)
Llu10750 (Llu)
Cc02_g11230.gene (Cca)
Ehdic18aG0970800 (Ema)
Ehdic18aG0971200 (Ema)
AT5G04230.Araport11.447 (Ath)
AT3G10340.Araport11.447 (Ath)
H6P81_011764 (Afi)
H6P81_011765 (Afi)
LOC_Os04g43760.MSUv7.0 (Osa)
Zm00001d003016.RefGen_V4 (Zma)
LOC_Os02g41630.MSUv7.0 (Osa)
Zm00001d051161.RefGen_V4 (Zma)
Zm00001d017274.RefGen_V4 (Zma)
LOC_Os04g43800.MSUv7.0 (Osa)
Zm00001d003015.RefGen_V4 (Zma)
LOC_Os02g41650.MSUv7.0 (Osa)
Zm00001d051163.RefGen_V4 (Zma)
Zm00001d017275.RefGen_V4 (Zma)
LOC_Os05g35290.MSUv7.0 (Osa)
Zm00001d053619.RefGen_V4 (Zma)
Zm00001d017276.RefGen_V4 (Zma)
Zm00001d017279.RefGen_V4 (Zma)
Zm00001d051166.RefGen_V4 (Zma)
LOC_Os02g41670.MSUv7.0 (Osa)
LOC_Os02g41680.MSUv7.0 (Osa)
evm_27.TU.AmTr_v1.0_scaffold00032.129.v1.0 (Atr)
evm_27.TU.AmTr_v1.0_scaffold00148.59.v1.0 (Atr)

**Figure S20. Phylogenetic relationship and expression pattern of the *PAL* orthogroup.** The left panel shows the gene tree of the orthogroup containing the Arabidopsis marker gene *PAL1*, highlighted in red. The *O. paniculata* ortholog is highlighted in bold. Bootstrap support values are shown at internal nodes. The right panel shows the expression profile of the *O. paniculata* ortholog across bulk RNA-seq tissues and root single-nucleus RNA-seq clusters. Squares indicate bulk tissue expression, and circles indicate expression across root cell clusters. Color represents scaled expression level (Z-score), and circle size represents the percentage of nuclei expressing the gene in each cluster. Cluster 8, annotated as a putative periderm-like cell cluster, is labeled as g8. Species abbreviations in parentheses after gene names are as follows: Opa, *Onosma paniculata*; Ler, *Lithospermum erythrorhizon*; Epl, *Echium plantagineum*; Pre, *Pectocarya recurvata*; Ema, *Ehretia macrophylla*; Llu, *Lindenbergia luchunensis*; Egu, *Erythranthe guttata*; Ini, *Ipomoea nil*; Sly, *Solanum lycopersicum*; Cca, *Coffea canephora*; Mtr, *Medicago truncatula*; Ath, *Arabidopsis thaliana*; Vvi, *Vitis vinifera*; Zma, *Zea mays*; Osa, *Oryza sativa*; Afi, *Aristolochia fimbriata*; Atr, *Amborella trichopoda*.

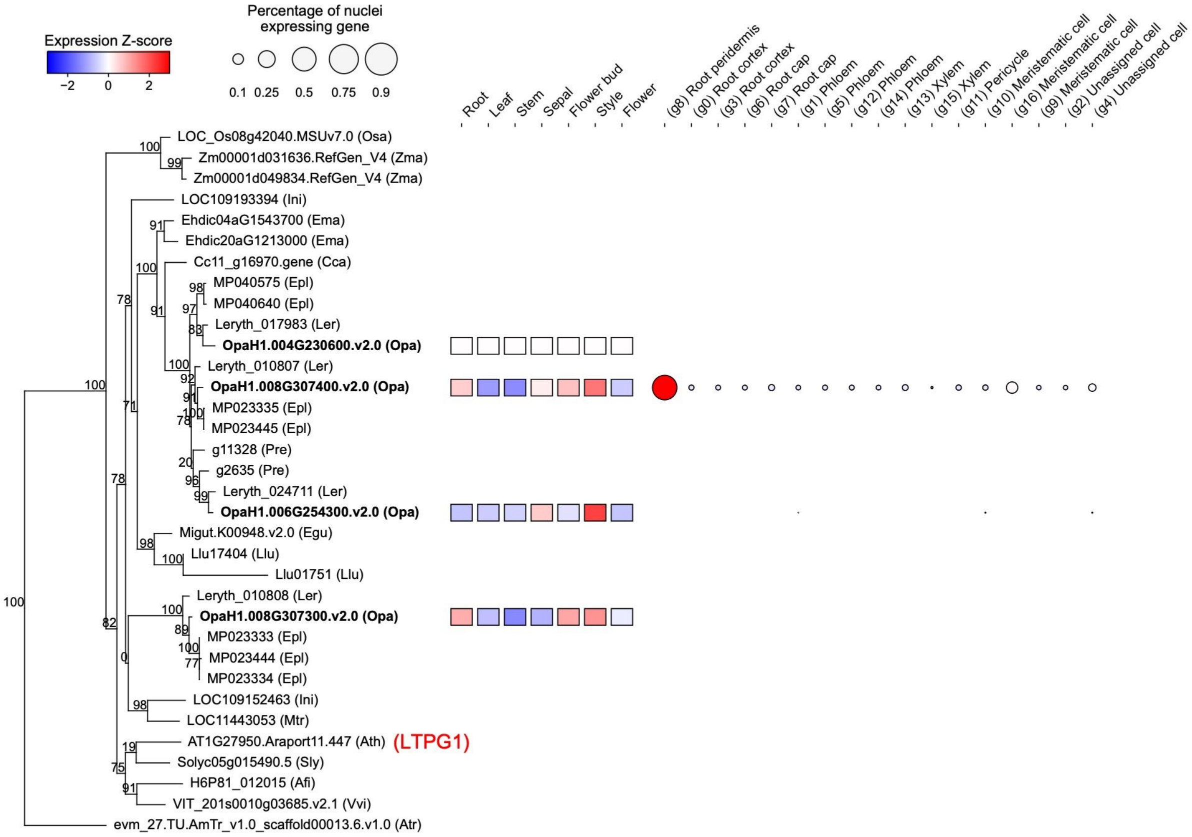


**Figure S21. Phylogenetic relationship and expression pattern of the *LTPG1* orthogroup.** The left panel shows the gene tree of the orthogroup containing the Arabidopsis marker gene *LTPG1*, highlighted in red. The *O. paniculata* ortholog is highlighted in bold. Bootstrap support values are shown at internal nodes. The right panel shows the expression profile of the *O. paniculata* ortholog across bulk RNA-seq tissues and root single-nucleus RNA-seq clusters. Squares indicate bulk tissue expression, and circles indicate expression across root cell clusters. Color represents scaled expression level (Z-score), and circle size represents the percentage of nuclei expressing the gene in each cluster. Cluster 8, annotated as a putative periderm-like cell cluster, is labeled as g8. Species abbreviations in parentheses after gene names are as follows: Opa, *Onosma paniculata*; Ler, *Lithospermum erythrorhizon*; Epl, *Echium plantagineum*; Pre, *Pectocarya recurvata*; Ema, *Ehretia macrophylla*; Llu, *Lindenbergia luchunensis*; Egu, *Erythranthe guttata*; Ini, *Ipomoea nil*; Sly, *Solanum lycopersicum*; Cca, *Coffea canephora*; Mtr, *Medicago truncatula*; Ath, *Arabidopsis thaliana*; Vvi, *Vitis vinifera*; Zma, *Zea mays*; Osa, *Oryza sativa*; Afi, *Aristolochia fimbriata*; Atr, *Amborella trichopoda*.

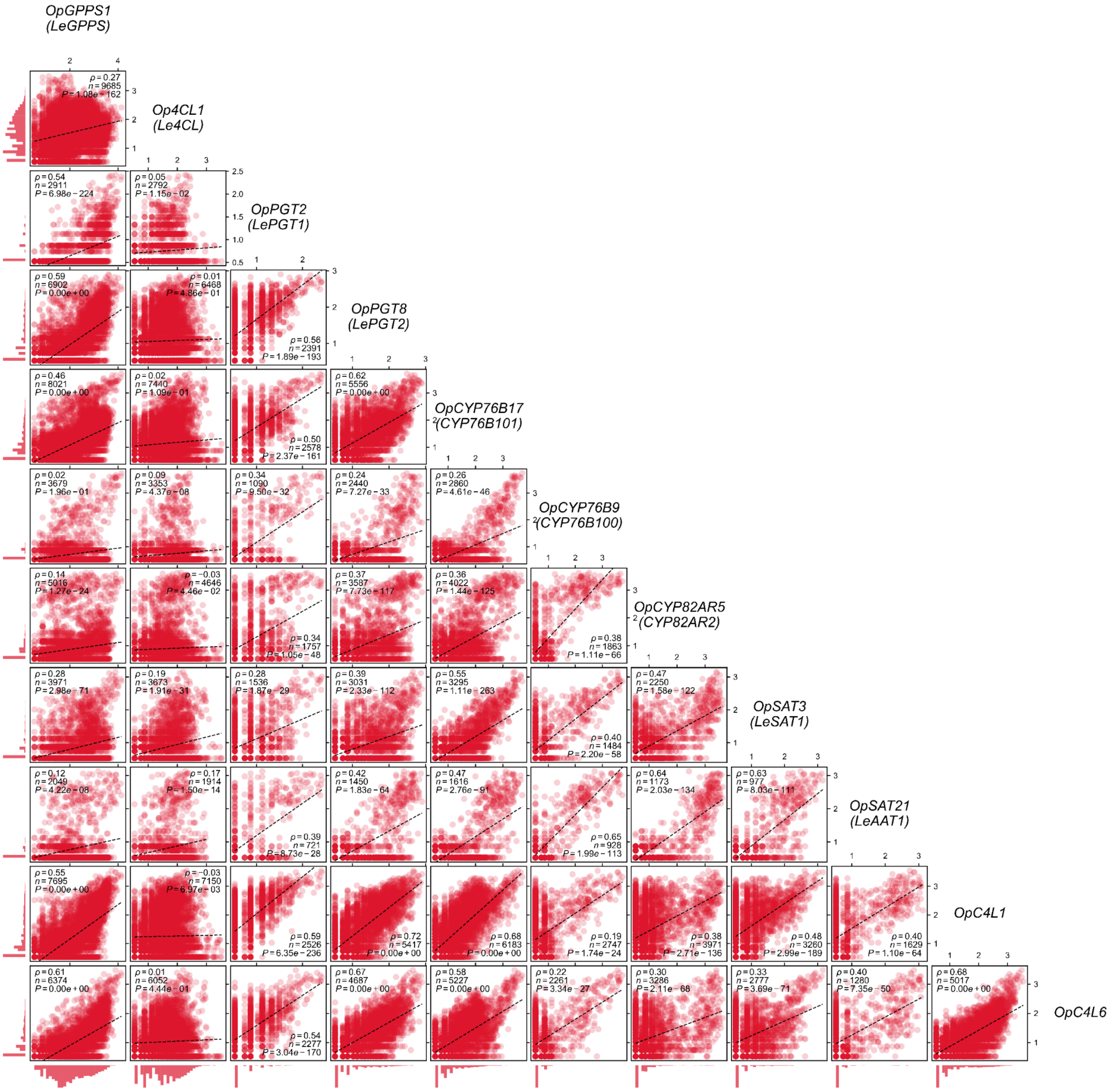


**Figure S22. Pairwise expression correlations among known and candidate shikonin biosynthetic genes across root metacells.** Pairwise expression correlations among selected known and candidate shikonin biosynthesis-related genes across all root metacells of *O. paniculata*. Expression values were summarized at the metacell level, and Spearman correlations were calculated for each gene pair. Each scatterplot shows the expression relationship between two genes across metacells, with the fitted trend line shown in black. The marginal histograms along the left and bottom show the expression distributions of individual genes across metacells. For each pairwise comparison, the number of metacells included in the analysis, Spearman’s correlation coefficient ($\rho$), and the associated $P$ value are shown within the corresponding panel. Gene labels include the *O. paniculata* gene names, with the corresponding *Lithospermum erythrorhizon* homologs shown in parentheses where applicable.

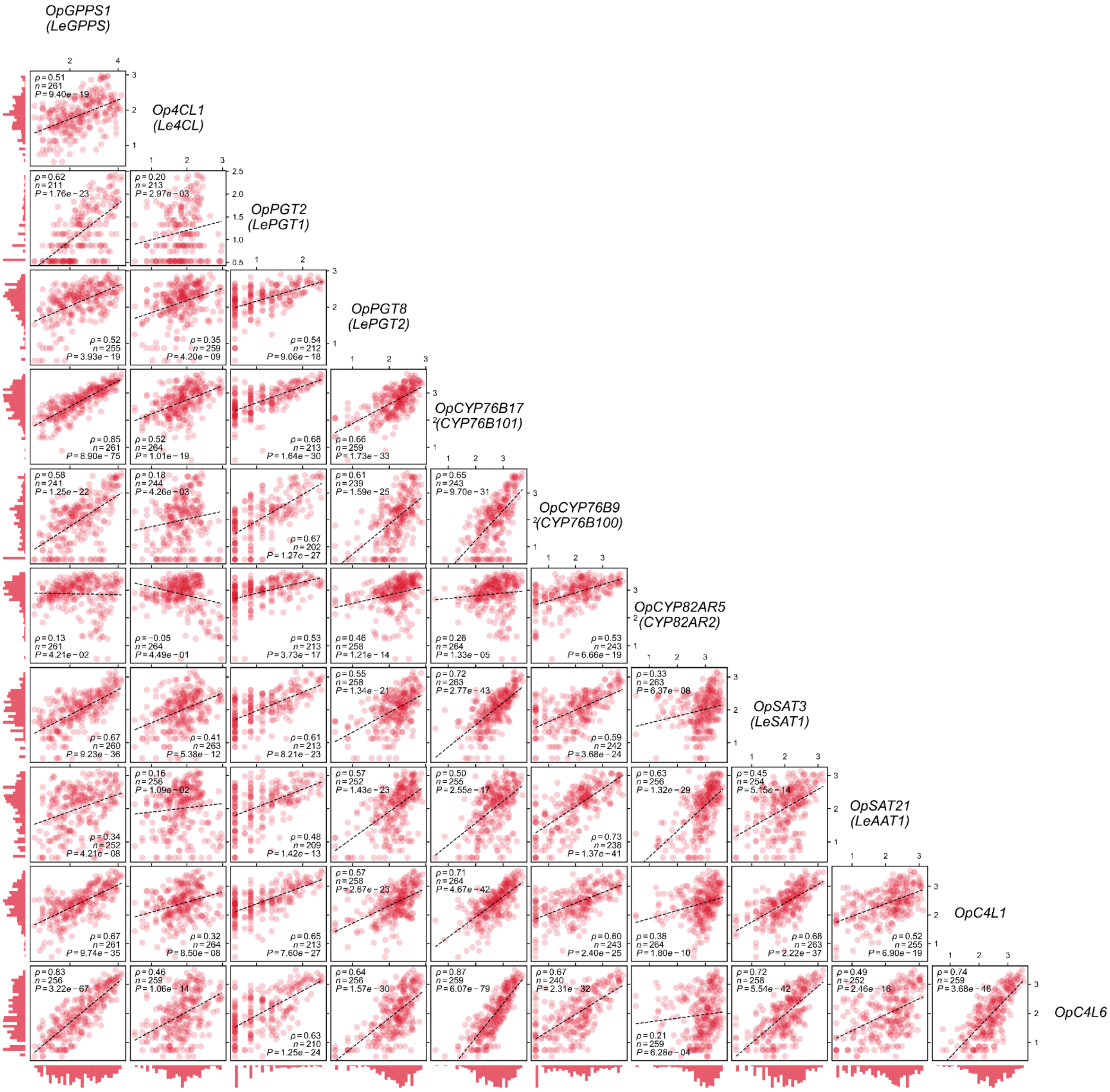


**Figure S23. Pairwise expression correlations among known and candidate shikonin biosynthetic genes in Cluster 8 metacells.** Pairwise expression correlations among selected known and candidate shikonin biosynthesis-related genes in Cluster 8, the root periderm-like cell cluster of *O. paniculata*. Expression values were summarized at the metacell level, and Spearman correlations were calculated for each gene pair. Each scatterplot shows the expression relationship between two genes across metacells, with the fitted trend line shown in black. The marginal histograms along the left and bottom show the expression distributions of individual genes across metacells. For each pairwise comparison, the number of metacells included in the analysis, Spearman’s correlation coefficient ($\rho$), and the associated $P$ value are shown within the corresponding panel. Gene labels include the *O. paniculata* gene names, with the corresponding *Lithospermum erythrorhizon* homologs shown in parentheses where applicable.

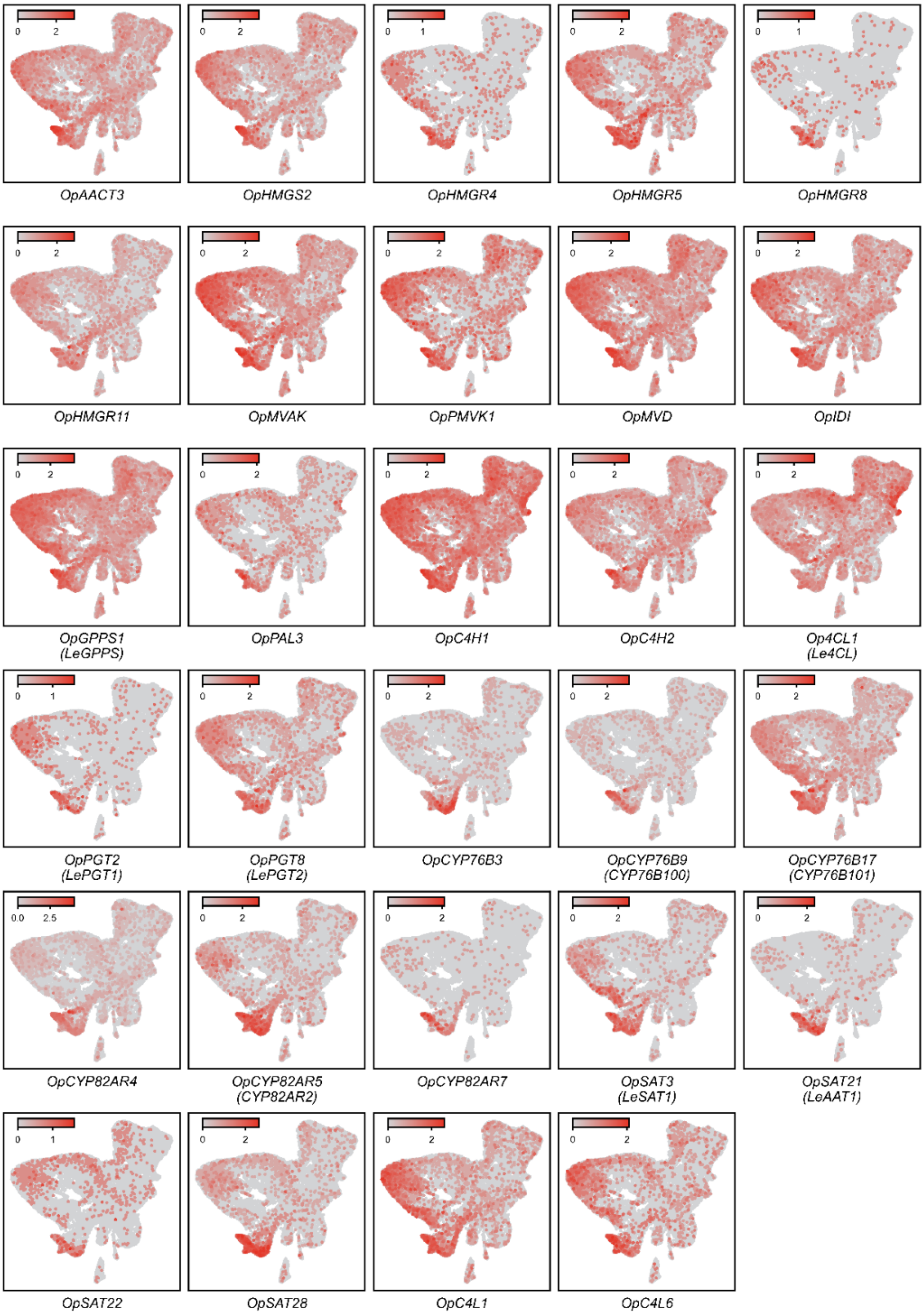


0 2
OpAACT3
0 2
OpHMGS2
0 1
OpHMGR4
0 2
OpHMGR5
0 1
OpHMGR8
0 2
OpHMGR11
0 2
OpMVAK
0 2
OpPMVK1
0 2
OpMVD
0 2
OpIDI
0 2
OpGPPS1
(LeGPPS)
0 2
OpPAL3
0 2
OpC4H1
0 2
OpC4H2
0 2
Op4CL1
(Le4CL)
0 1
OpPGT2
(LePGT1)
0 2
OpPGT8
(LePGT2)
0 2
OpCYP76B3
0 2
OpCYP76B9
(CYP76B100)
0 2
OpCYP76B17
(CYP76B101)
0.0 2.5
OpCYP82AR4
0 2
OpCYP82AR5
(CYP82AR2)
0 2
OpCYP82AR7
0 2
OpSAT3
(LeSAT1)
0 2
OpSAT21
(LeAAT1)
0 1
OpSAT22
0 2
OpSAT28
0 2
OpC4L1
0 2
OpC4L6

**Figure S24. UMAP visualization of selected shikonin biosynthesis-related genes in *O. paniculata* root single-nucleus RNA-seq data.** Expression patterns of selected *O. paniculata* genes associated with shikonin biosynthetic gene families are shown on the root single-nucleus UMAP. Each point represents one nucleus. Color intensity indicates SCT-normalized expression level. Gene names are shown below each panel. Names in parentheses indicate the corresponding reported orthologs in *L. erythrorhizon*.

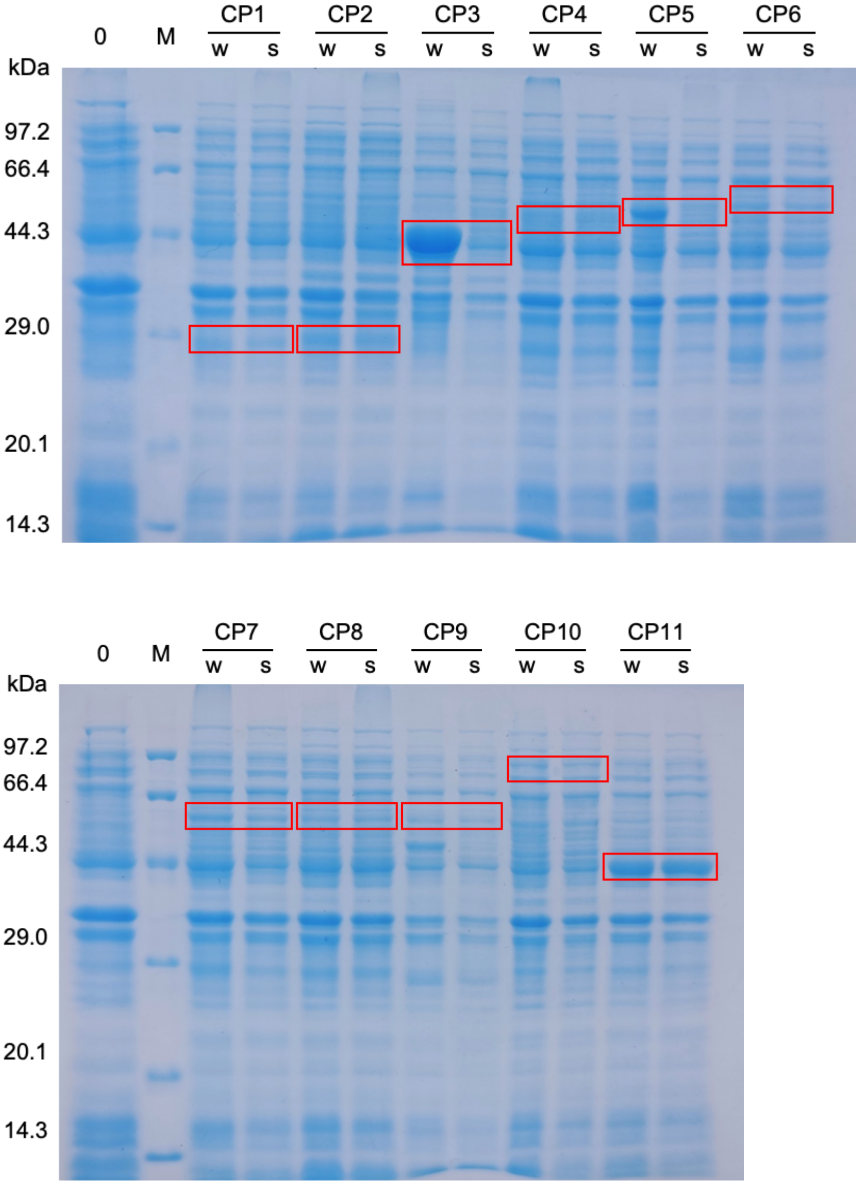


**Figure S25. SDS-PAGE analysis of heterologously expressed recombinant candidate proteins.** The 11 candidate genes were cloned from root mRNAs of *O. paniculata* and expressed via pET28a (+) in *E. coli* BL21(DE3). Protein expression was induced with 0.1 mM IPTG (isopropyl β-D-thiogalactoside) at 16°C for 24 h. The predicted sizes of the encoded proteins are indicated in red boxes. M, protein size marker; w, whole proteins; s, soluble proteins; 0, control with empty vector. The original gel photographs were supplied at the end of this file.

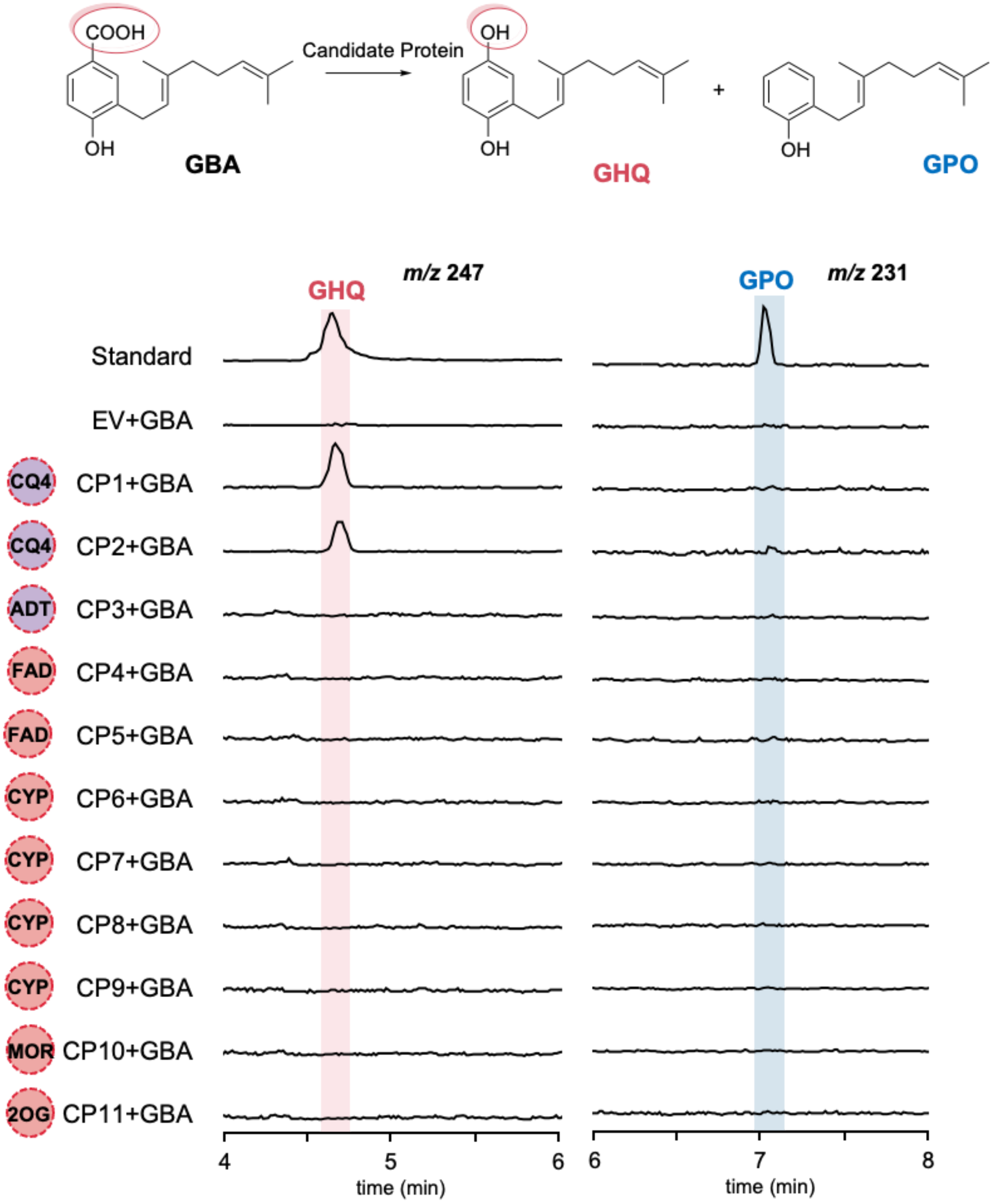


**Figure S26. LC-MS analysis of reactions of candidate proteins with GBA.** Eleven candidate genes were successfully cloned from cDNA derived from root tissues of *O. paniculata*, expressed via pET28a (+) in *Escherichia coli* BL21(DE3), and induced with 0.1 mM IPTG (isopropyl β-D-thiogalactoside) at 16 °C for 24 h. Among these, only CP1 and CP2 were able to convert GBA to GHQ in vitro. The reaction mixture contained 0.2 mL cleared *E. coli* lysate and 0.5 mM GBA, and was incubated at 30 °C for 2 h, then the reaction mixture was extracted with equal volume of ethyl acetate three times. The dried extract was dissolved in 50 μL of methanol and analyzed by LC-MS.

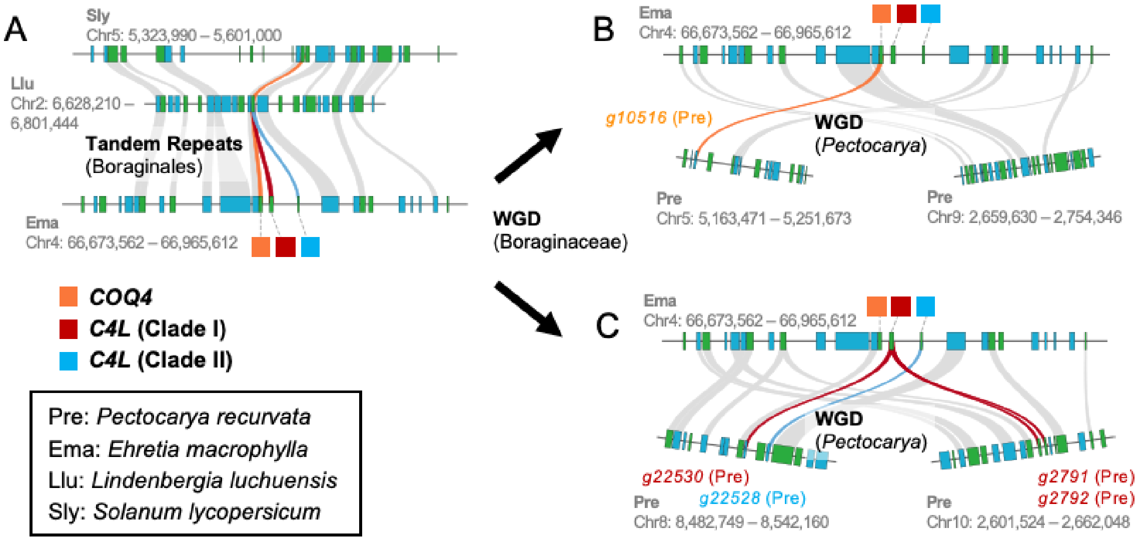


**Figure S27. Microsynteny of COQ4/C4L loci in *Pectocarya recurvata*.** (A) Microsynteny of COQ4/C4L loci among *Solanum lycopersicum* (Sly), *Lindenbergia luchuensis* (Llu), and *Ehretia macrophylla* (Ema). Chromosomal segments are labeled by species abbreviation and genomic coordinates. Gene positions and orientations are shown along each segment (blue, forward strand; green, reverse strand); COQ4/C4L genes are colored by phylogenetic clade (see Fig. 4). Gray ribbons indicate collinear gene pairs. The tandemly repeated COQ4/C4L locus in Ema contains three adjacent copies corresponding to the conserved COQ4 clade, C4L clade I, and C4L clade II. (B, C) Microsynteny of COQ4/C4L-containing regions associated with the *Pectocarya* WGD. Duplication events are marked on the figure (Tandem Repeats and WGD; parentheses, phylogenetic placement). The Pre regions shown retain the conserved COQ4 copy g10516 in **(B)**, and C4L clade I copies g22530, g2791, and g2792 together with the C4L clade II copy g22528 in **(C)**.

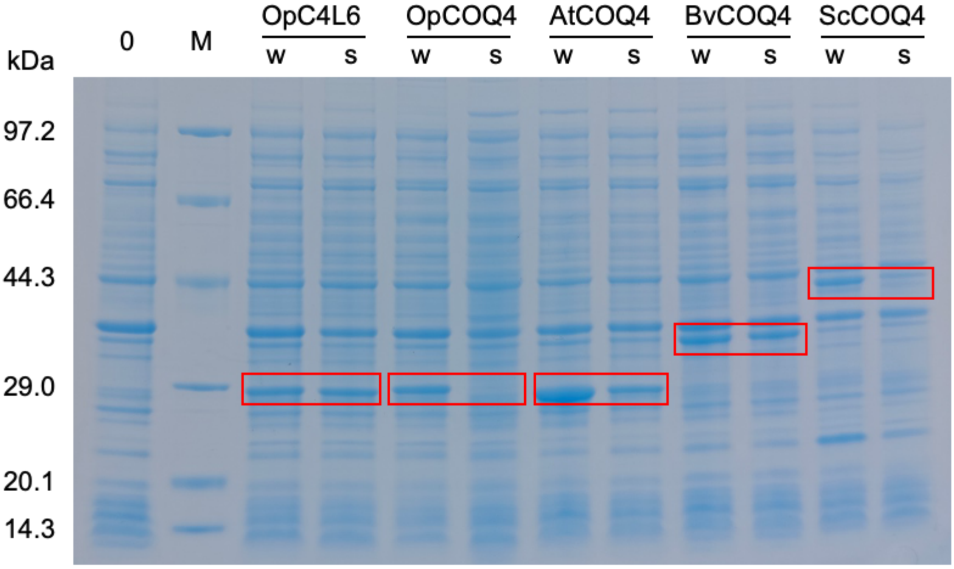


**Figure S28. SDS-PAGE analysis of heterologously expressed recombinant OpC4L6, OpCOQ4, AtCOQ4, BvCOQ4, and ScCOQ4 proteins.** Primary metabolism-associated COQ4 coding sequences were amplified from cDNA of *O. paniculata*, *Arabidopsis thaliana*, *Boreostereum vibrans*, and *Saccharomyces cerevisiae*, respectively, and cloned into the pET28a (+) expression vector. The recombinant plasmids were transformed into *Escherichia coli* BL21(DE3), and protein expression was induced with 0.1 mM IPTG (isopropyl β-D-thiogalactoside) at 30 °C for 24 h. M, protein size marker; w, whole proteins; s, soluble proteins; 0, control with empty vector. The original gel photographs were supplied at the end of this file.

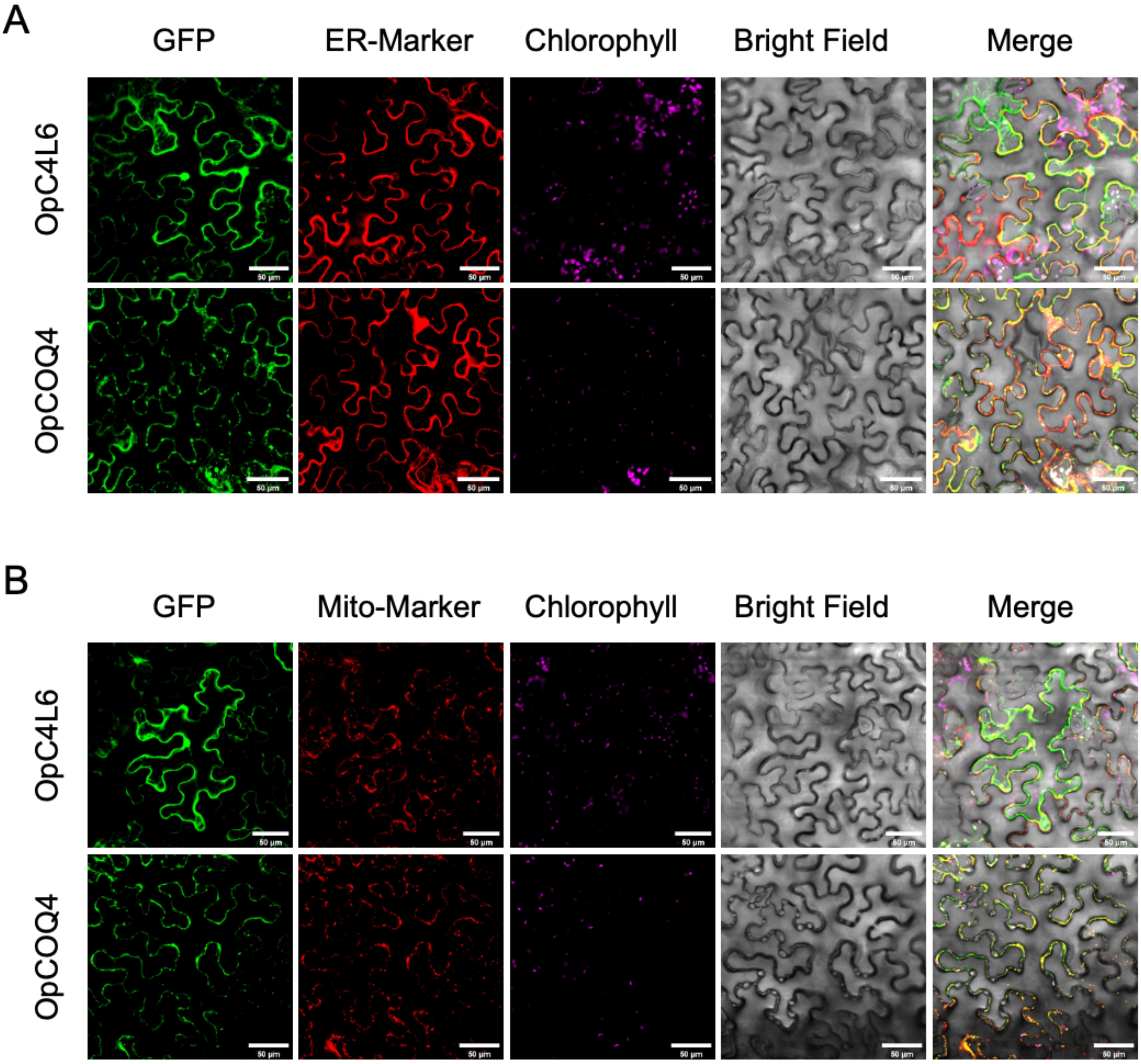


**Figure S29. Subcellular localization of OpC4L6 and OpCOQ4 in *Nicotiana bethamiana* leaves.** (A) Colocalization analysis of OpC4L6-GFP or OpCOQ4-GFP with the ER marker WAK2-HDEL-RFP. OpC4L6-GFP and OpCOQ4-GFP are shown as green fluorescence signals, and WAK2-HDEL-RFP is shown as the red fluorescence signal. Chlorophyll autofluorescence and bright-field images under white light are also shown. Merged images indicate that OpC4L6 localizes to the endoplasmic reticulum (ER), whereas OpCOQ4 does not. (B) Colocalization analysis of OpC4L6-GFP or OpCOQ4-GFP with the mitochondrial marker COX11-RFP. OpC4L6-GFP and OpCOQ4-GFP are shown as green fluorescence signals, and COX11-RFP is shown as the red fluorescence signal. Chlorophyll autofluorescence and bright-field images under white light are also shown. Merged images indicate that OpCOQ4 localizes to mitochondria, whereas OpC4L6 does not.

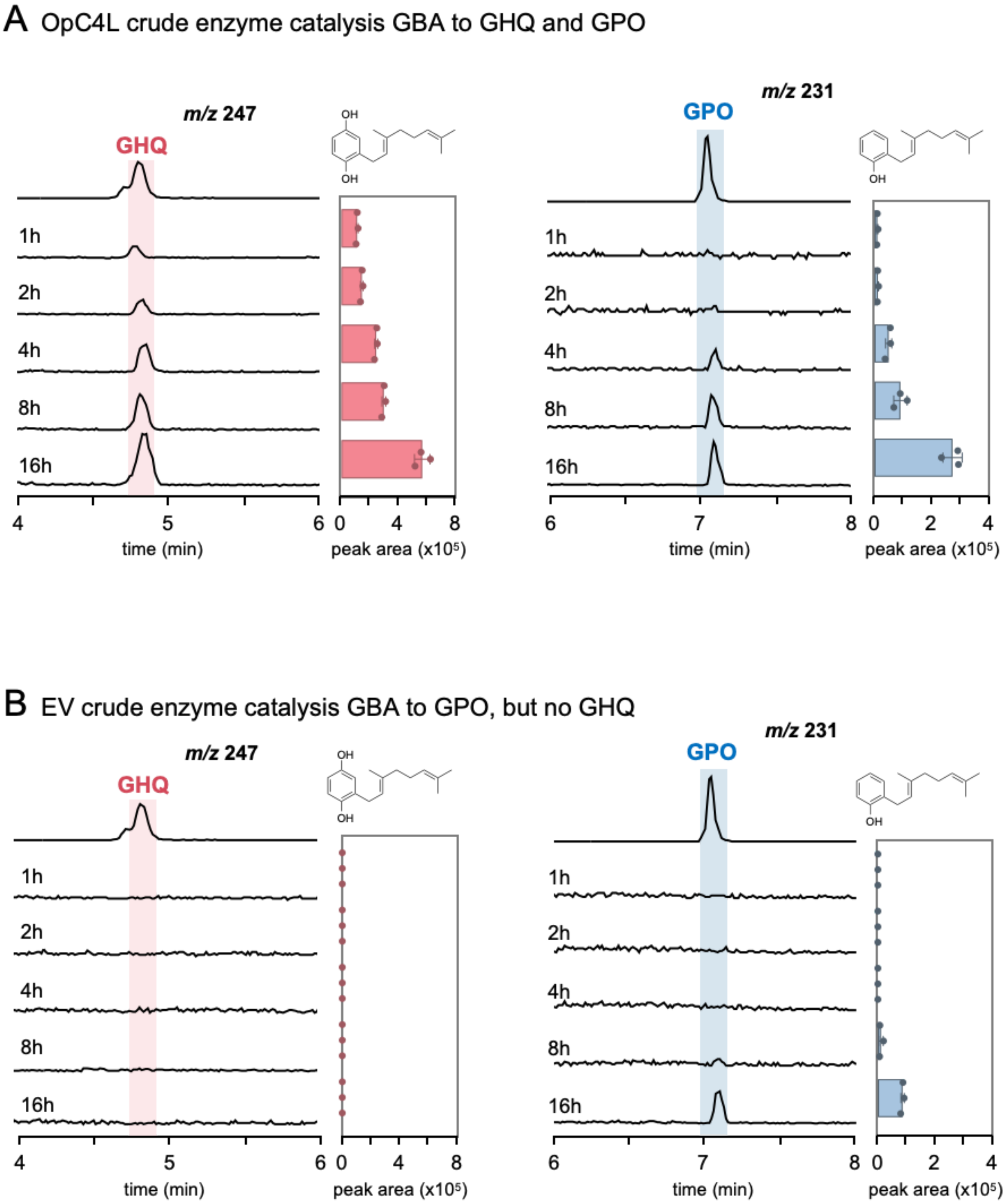


**Figure S30. Time-course LC-MS analysis of GBA conversion catalyzed by OpC4L crude lysate and empty-vector control (EV).** The reaction mixture contained 0.2 mL cleared *E. coli* lysate and 0.5 mM GBA, and was incubated at 30 °C. Samples were collected at 1, 2, 4, 8, and 16 h after initiation of the reaction, and the accumulation of products GPO and GHQ was monitored by LC-MS.

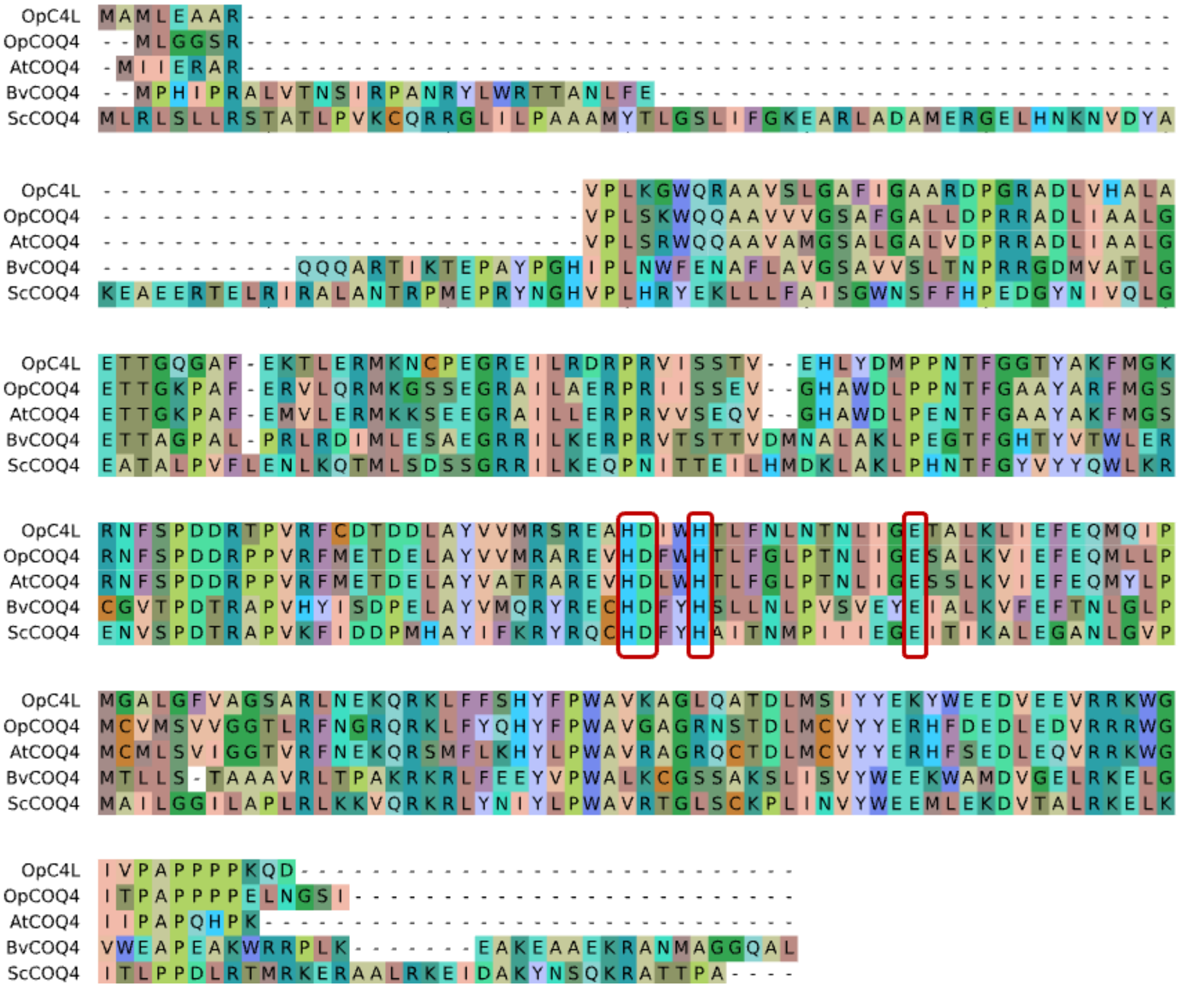


**Figure S31. Sequence alignment of OpC4L with OpCOQ4, AtCOQ4, BvCOQ4 and ScCOQ4.** Highly conserved sequences for canonical Zn-binding motif, HD-xx-H-(x)11-E. OpC4L residues of His128、Asp129、His132、Glu144 and Lys148 were mutated in this study.

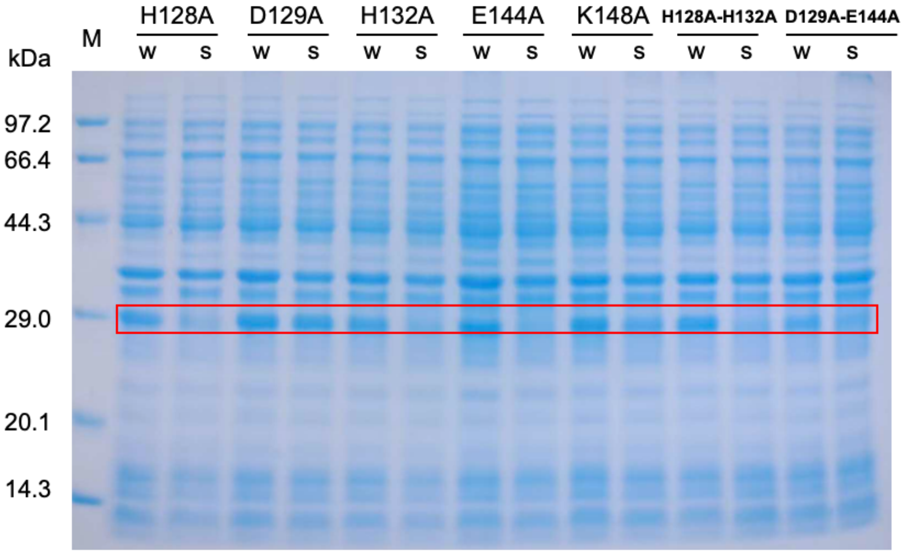



**Figure S32. SDS-PAGE analysis of heterologously expressed recombinant OpC4L mutant proteins.** OpC4L mutant proteins were expressed in *Escherichia coli* BL21(DE3) under the same conditions used for OpC4L wild-type. M, protein size marker; w, whole proteins; s, soluble proteins. The original gel photographs were supplied at the end of this file.

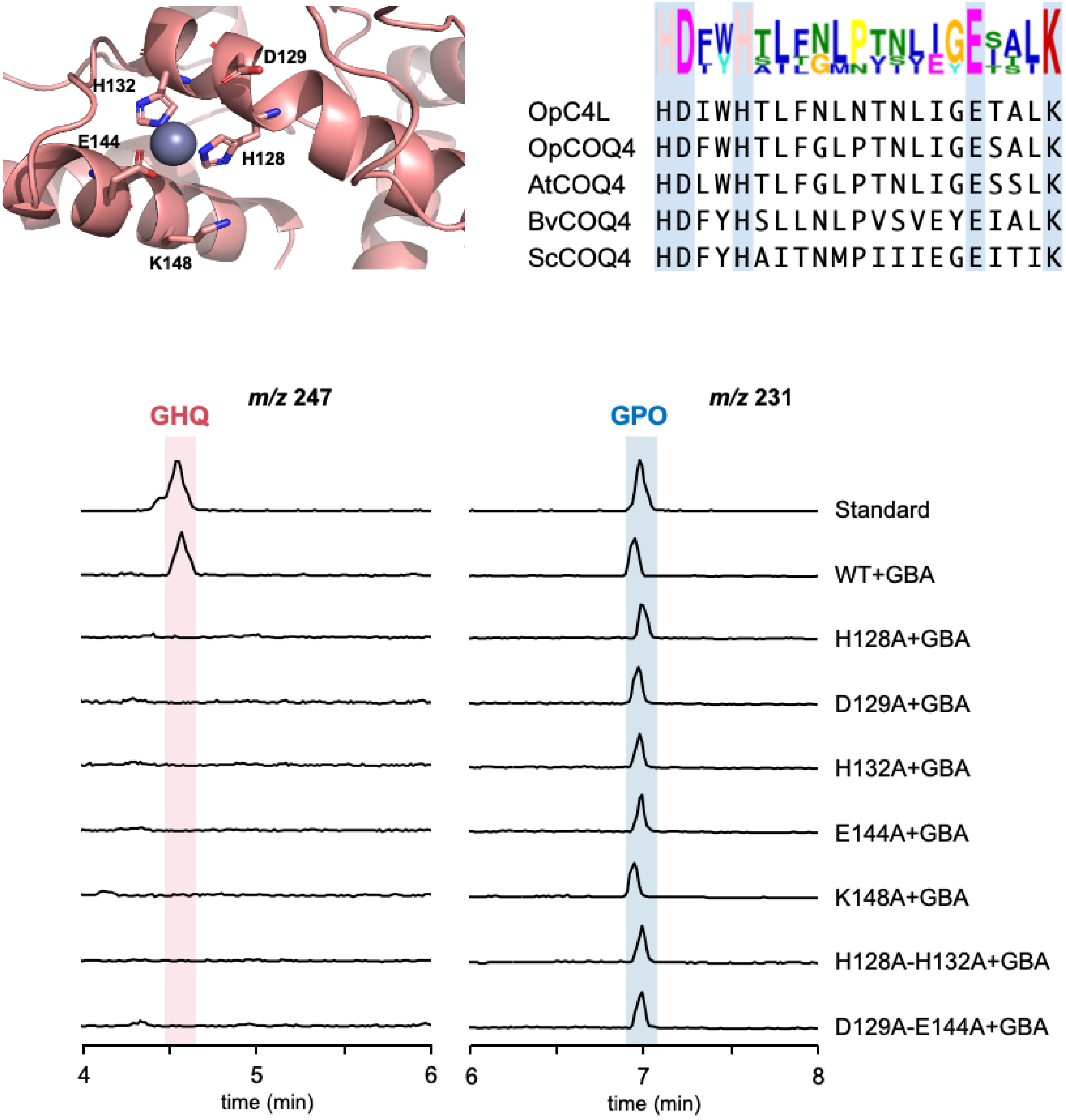


**Figure S33. In vitro enzyme assays of OpC4L wild type (WT) and its mutants.**
AlphaFold-based prediction of the OpC4L three-dimensional structure and analysis of the putative $Zn^{2+}$-binding region. The model showed that several conserved candidate metal-binding residues are located near the predicted $Zn^{2+}$-binding region. In vitro assays of OpC4L mutants were performed using GBA as the substrate at 30 °C overnight, followed by product analysis. Only WT produced GHQ, whereas both WT and all mutants produced substantial amounts of GPO.

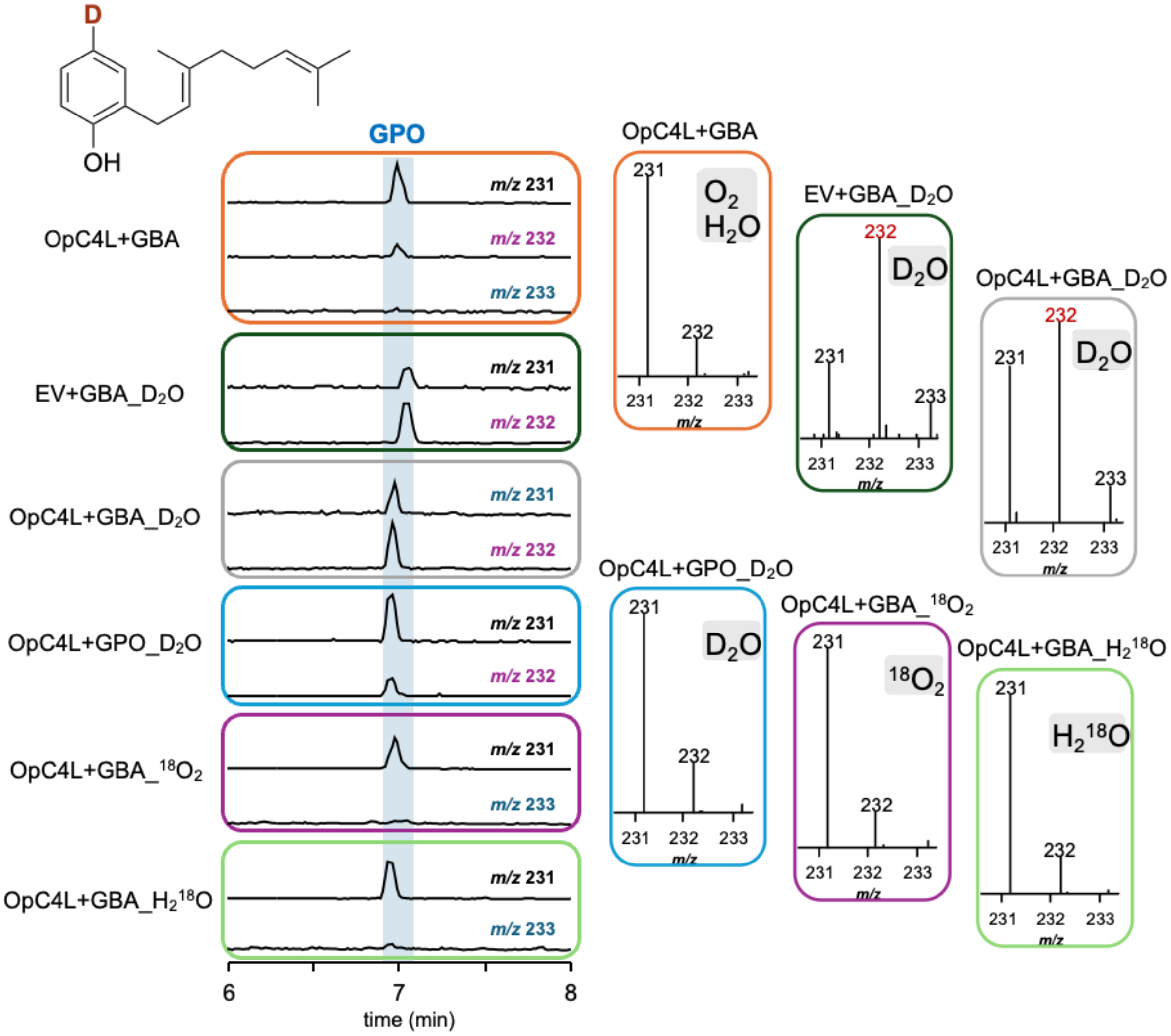



**Figure S34. LC-MS analysis of mass changes following the conversion of GBA to GPO under different isotope-labeling conditions.** A single labile proton-deuterium exchange was observed in GPO generated by both the OpC4L crude lysate and the empty-vector control reactions only in the $D_2O$ reaction system, resulting in a 1 Da increase in the molecular ion peak; no corresponding mass increase was detected in the $H_2{}^{18}O$, $^{18}O_2$, or normal reaction systems.

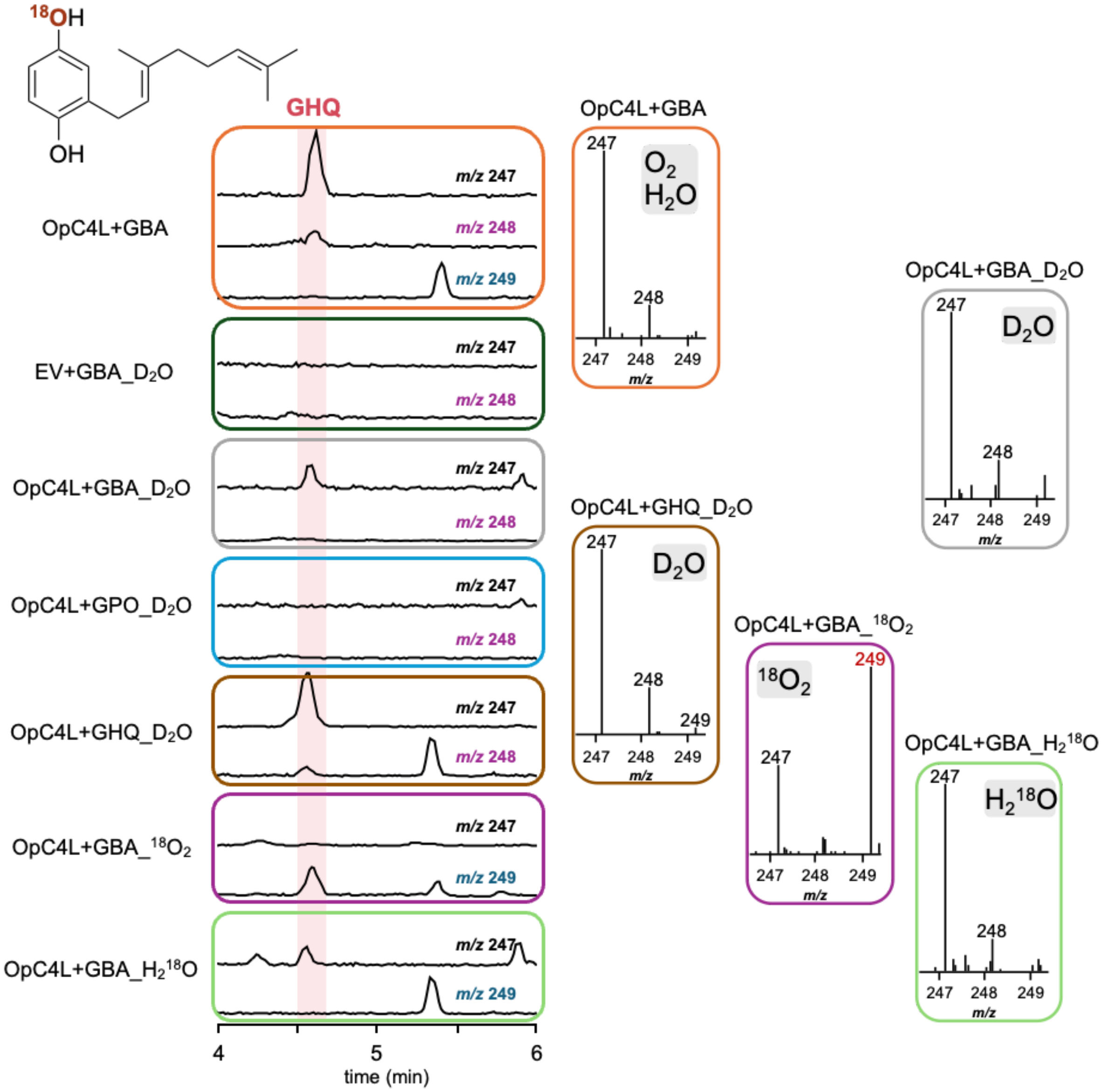



**Figure S35. LC-MS analysis of mass changes following the conversion of GBA to GHQ under different isotope-labeling conditions.** A 2 Da increase in the molecular ion peak was detected only for GHQ generated by the OpC4L crude lysate in the $^{18}O_2$ reaction system; no corresponding mass increase was detected in the $D_2O$, $H_2{}^{18}O$, or normal reaction systems. This result indicates that the oxygen atom incorporated into GHQ is derived from molecular oxygen. The empty-vector control reaction did not produce GHQ, and the OpC4L crude lysate did not catalyze the conversion of GPO to GHQ.

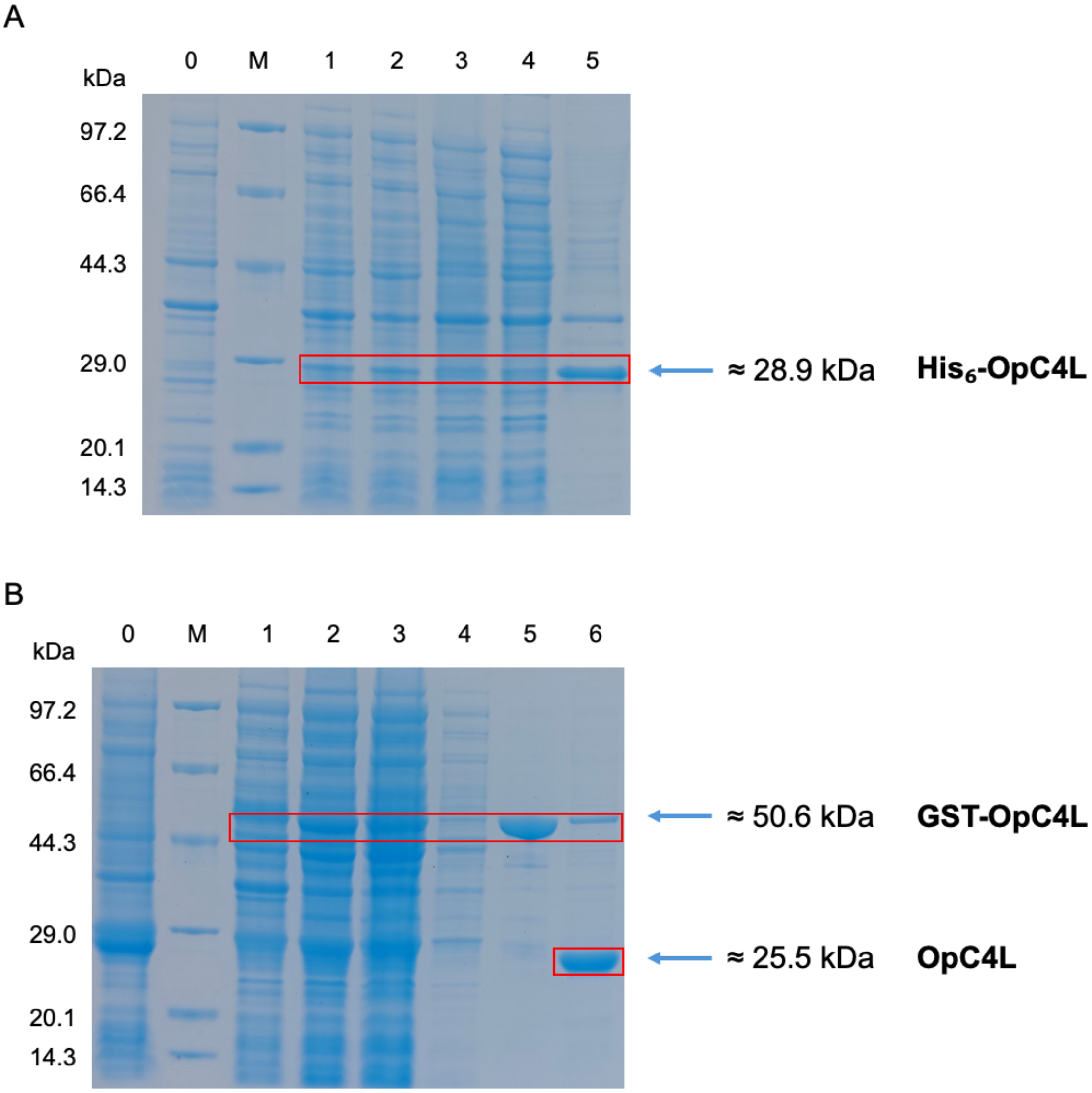


**Figure S36. SDS-PAGE analysis of recombinant OpC4L purification and tag removal.** (A) The pET28a (+) -OpC4L expression product was purified to obtain purified His$_6$-OpC4L. (B) The pGEX-6P-1-OpC4L expression product was purified to obtain purified GST-OpC4L, followed by enzymatic cleavage to remove the GST tag and generate tag-free purified OpC4L. All proteins were expressed in *E. coli* BL21(DE3) and induced with 0.1 mM IPTG at 30 °C for 24 h. M, protein size marker; 0, empty-vector control; 1, whole-cell lysate; 2, soluble fraction; 3, unbound fraction; 4, wash fraction; 5, eluate containing the purified protein; 6, purified OpC4L after tag removal. The original gel photographs were supplied at the end of this file.

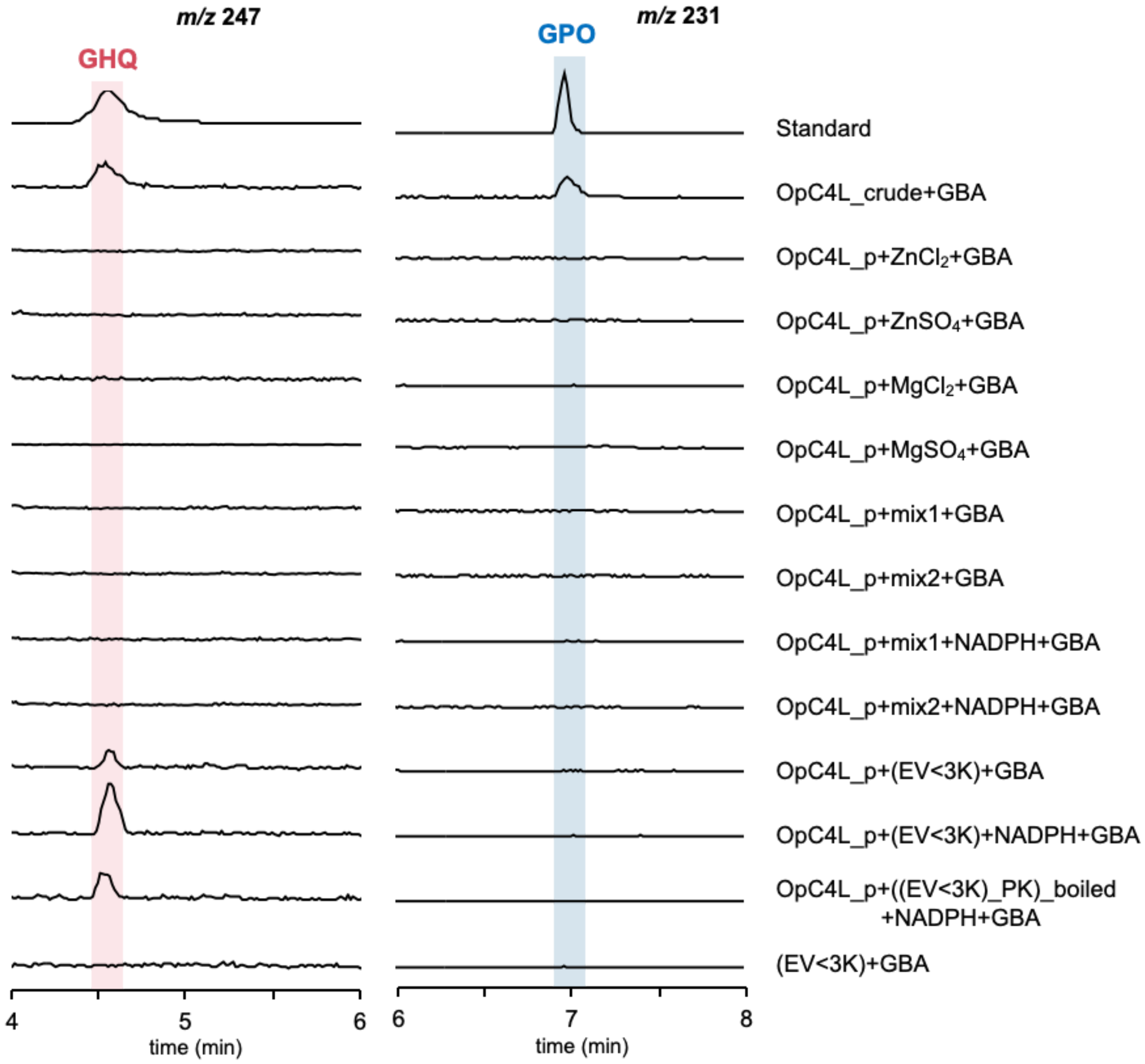


**Figure S37. LC-MS analysis of the in vitro activity of purified OpC4L.** Purified OpC4L failed to catalyze the conversion of GBA to GHQ or GPO in the presence of different metal ions, whereas addition of the EV<3 kDa fraction restored GHQ production. The activity-promoting effect of the EV<3 kDa fraction was retained after sequential Proteinase K treatment and boiling. OpC4L_p, purified OpC4L; mix1 contained $ZnCl_2$, $MgCl_2$, $MnCl_2$, and $FeCl_3$; mix2 contained $ZnSO_4$, $MgSO_4$, $CuSO_4$, and $FeSO_4$; EV<3k, the fraction smaller than 3 kDa from the empty-vector control lysate; ((EV<3K)_PK)_boiled, the <3 kDa fraction of EV after Proteinase K (PK) treatment followed by boiling.

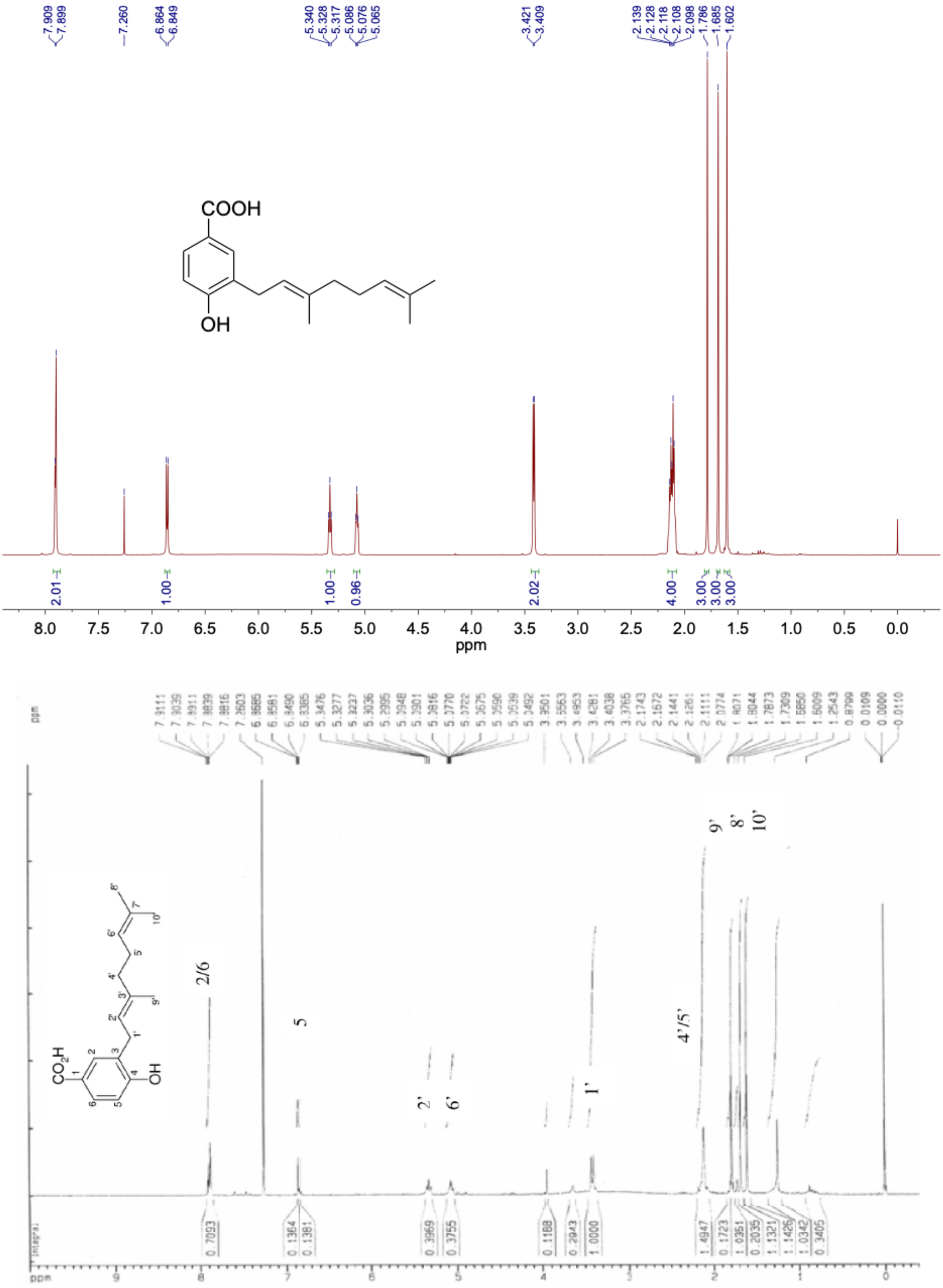



**Figure S38. $^1H$-NMR spectrum (600 MHz, $CDCl_3$) of GBA.** The spectral data are consistent with those previously reported for the known compound GBA.

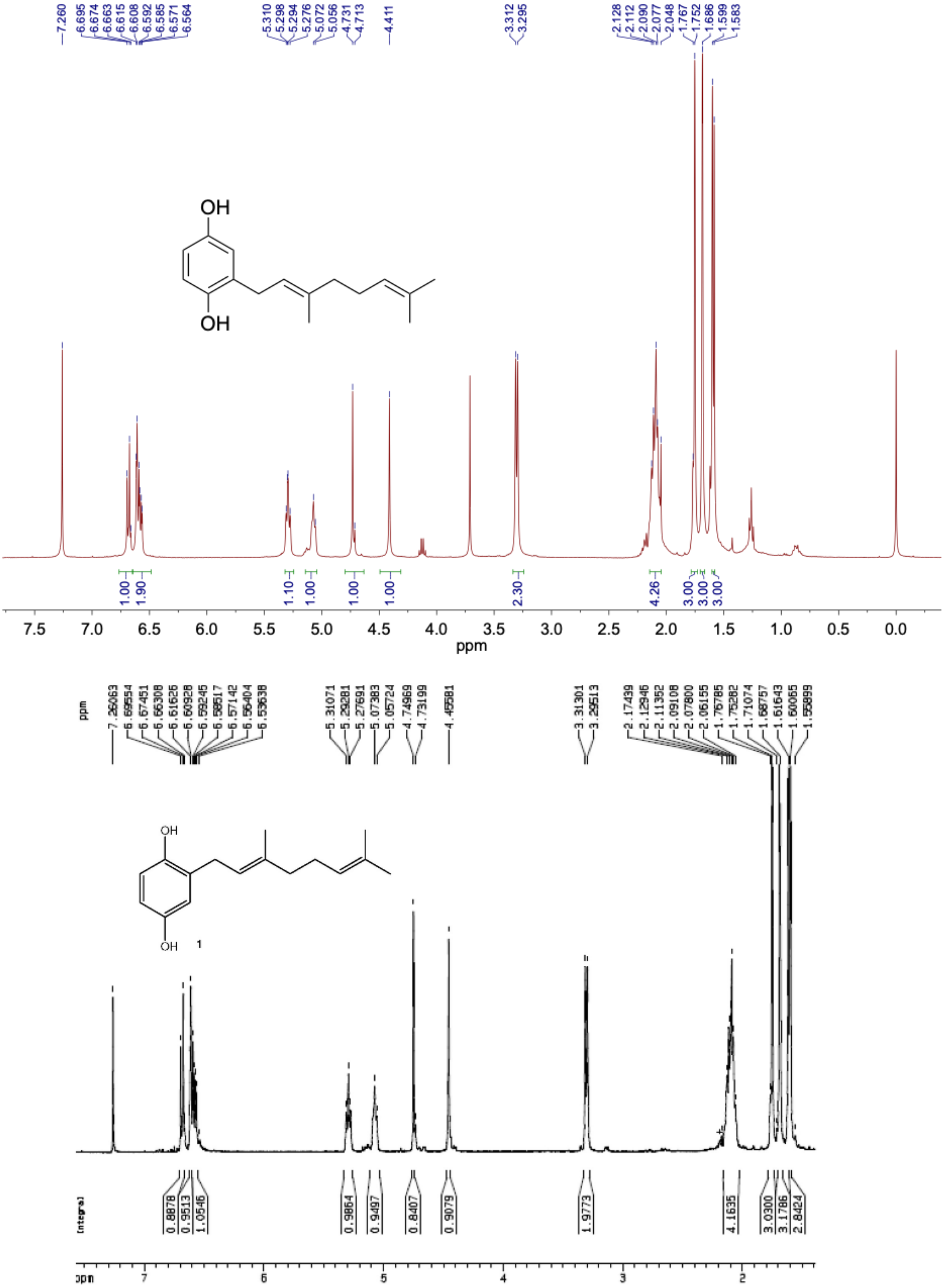


**Figure S39. $^1H$-NMR spectrum (600 MHz, $CDCl_3$) of GHQ.** The spectral data are consistent with those previously reported for the known compound GHQ.

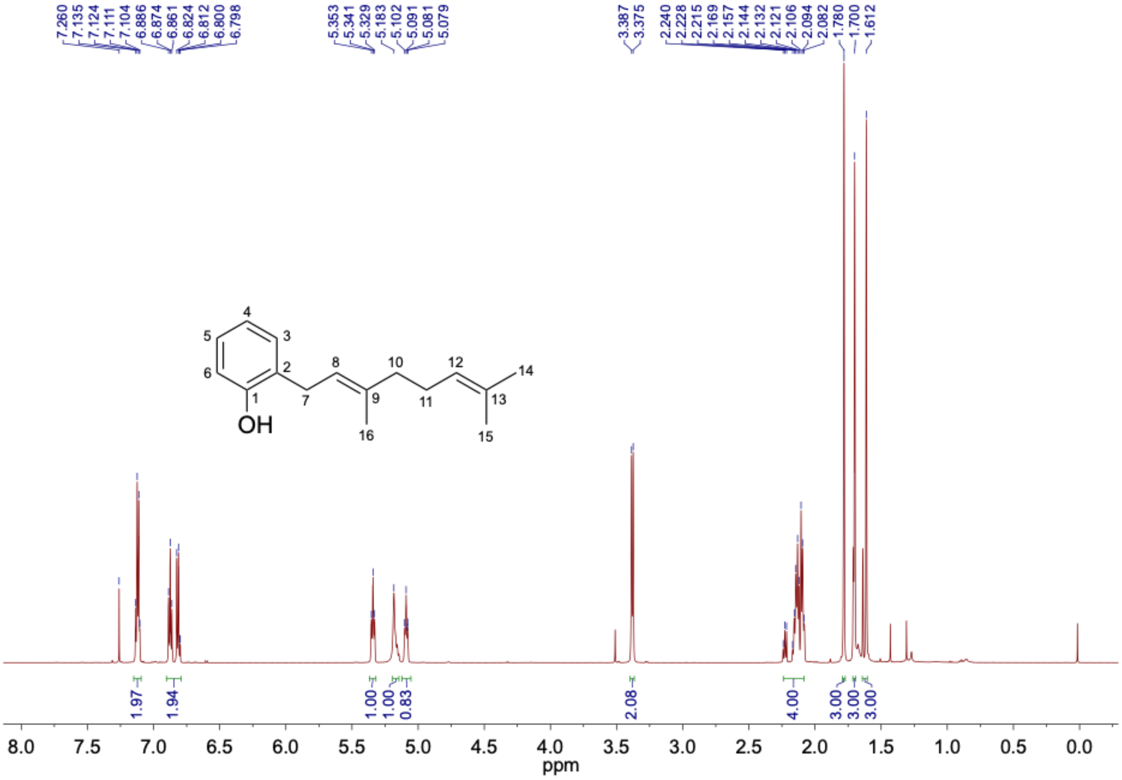


| | $\delta_H$ ($CDCl_3$, 600 MHz)<br>**This study** | $\delta_H$ ($CDCl_3$, 300 MHz)<br>Reported |
| --- | --- | --- |
| C3<br>C5 | 7.10-7.13 (2H, m) | 7.14-7.18 (2H, m) |
| C4<br>C6 | 6.80-6.89 (2H, m) | 6.81-6.94 (2H, m) |
| C7 | 3.38 (2H, d, 7.2) | 3.41-3.44 (2H, m) |
| C8 | 5.34 (1H, t, 7.2) | 5.39 (1H, t, 7.05) |
| C10<br>C11 | 2.08-2.24 (4H, m) | 2.16-2.27 (4H, m) |
| C12 | 5.10 (1H, t, 6.6) | 5.18-5.19 (1H, m) |
| C14 | 1.61 (3H, s) | 1.66 (3H, s) |
| C15 | 1.70 (3H, s) | 1.68 (3H, s) |
| C16 | 1.78 (3H, s) | 1.83 (3H, s) |
| OH | 5.18 (1H, s) | 5.20 (1H, s) |

**Figure S40. $^1H$-NMR spectrum (600 MHz, $CDCl_3$) of GPO.** The spectral data are consistent with those previously reported for the known compound GPO.

### Supplemental Tables

**Table S1. Flow cytometry-based genome size estimation of *O. paniculata*.**

**Internal standard** indicates the reference species used for calibration. **Ratio** indicates the fluorescence peak ratio between *O. paniculata* and maize. **Estimated genome size** indicates the calculated genome size of *O. paniculata*.

| Internal standard. | Standard fluorescence | Sample fluorescence | Ratio | Internal standard genome size (Gb) | Estimated genome size (Gb) |
| --- | --- | --- | --- | --- | --- |
| Maize | 69.99 | 23.03 | 0.33 | 2.3 | 0.76 |

#### Table S2. Summary statistics and BUSCO assessment of *O. paniculata* genome assemblies.

Assembly statistics and gene-space completeness were evaluated for both contig-level and chromosome-scale haplotype assemblies of *O. paniculata*. **Haplo.** indicates the assembled haplotype. **Assembly version** indicates whether the statistics were calculated for the contig-level assembly or the final chromosome-scale assembly. **Count** indicates the number of contigs or chromosomes in each assembly. **Length** and **N50** indicate the total assembly length and assembly contiguity, respectively. BUSCO completeness was assessed in genome mode using the embryophyta_odb10 dataset containing 1,614 conserved markers.

| Haplo. | Assembly version | Count | Length (Mbp) | N50 (Mbp) | BUSCO (genome mode; embryophyta_odb10; 1,614 markers) | | | | |
| --- | --- | --- | --- | --- | --- | --- | --- | --- | --- |
| | | | | | **complete (%)** | **single-copy (%)** | **duplicated (%)** | **fragmented (%)** | **missing (%)** |
| Hap1 | Contig | 2,664 | 878.03 | 9.55 | 97.2 | 91.1 | 6.1 | 0.6 | 2.2 |
| Hap1 | Chrom. | 9 | 618.99 | 72.56 | 97.7 | 91.8 | 5.9 | 0.4 | 1.9 |
| Hap2 | Contig | 626 | 823.31 | 10.31 | 97.5 | 91.4 | 6.1 | 0.6 | 1.9 |
| Hap2 | Chrom. | 9 | 594.67 | 68.38 | 97.3 | 91.2 | 6.1 | 0.6 | 2.1 |

**Table S3. Summary of sequencing data generated in this study.**

| Sample ID | Data type | Tissue | Description | Data size (Gb) | Main uses |
| --- | --- | --- | --- | --- | --- |
| Opa_Wild_1-1RL | Short-read WGS | Leaf | Wild plant 1-1 leaf | 67.89 | Genome survey |
| Opa_Wild_1-1RL | PacBio HiFi WGS | Leaf | Wild plant 1-1 leaf | 79.42 | Genome assembly |
| Opa_Lab_Leaf | Hi-C | Leaf | Three-month-old seedling leaf | 115.64 | Chromosome scaffolding |
| Opa_Lab_Root_R1 | Single-nucleus RNA-seq | Root | Three-month-old seedling root, rep. 1 | 103.13 | Single-nucleus transcriptome |
| Opa_Lab_Root_R2 | Single-nucleus RNA-seq | Root | Three-month-old seedling root, rep. 2 | 98.28 | Single-nucleus transcriptome |
| Opa_Lab_RootLeaf | Full-length transcriptome | Root and leaf | Mixed root and leaf tissues | 24.03 | Gene annotation |
| Opa_Wild_1-1S | Bulk RNA-seq | Flowering stem | Wild plant 1-1 flowering stem | 7.11 | Gene annotation |
| Opa_Wild_1-2B | Bulk RNA-seq | Floral bud | Wild plant 1-2 floral bud | 6.88 | Gene annotation |
| Opa_Wild_2-1B | Bulk RNA-seq | Floral bud | Wild plant 2-1 floral bud | 6.98 | Gene annotation |
| Opa_Wild_1-1X | Bulk RNA-seq | Sepal | Wild plant 1-1 sepal | 6.66 | Gene annotation |
| Opa_Wild_2-1X | Bulk RNA-seq | Sepal | Wild plant 2-1 sepal | 6.66 | Gene annotation |
| Opa_Wild_1-1FR | Bulk RNA-seq | Red flower | Wild plant 1-1 red flower | 6.73 | Gene annotation |
| Opa_Wild_1-1R | Bulk RNA-seq | Root | Wild plant 1-1 root | 6.94 | Gene annotation |
| Opa_Wild_2-1R | Bulk RNA-seq | Root | Wild plant 2-1 root | 6.72 | Gene annotation |
| Opa_Wild_1-1FP | Bulk RNA-seq | Purple flower | Wild plant 1-1 purple flower | 6.86 | Gene annotation |
| Opa_Wild_2-1FP | Bulk RNA-seq | Purple flower | Wild plant 2-1 purple flower | 6.11 | Gene annotation |
| Opa_Wild_1-1RL | Bulk RNA-seq | Leaf | Wild plant 1-1 leaf | 6.75 | Gene annotation |
| Opa_Wild_1-2RL | Bulk RNA-seq | Leaf | Wild plant 1-2 leaf | 6.62 | Gene annotation |
| Opa_Wild_2-1RL | Bulk RNA-seq | Leaf | Wild plant 2-1 leaf | 6.60 | Gene annotation |
| Opa_Wild_1-1SS | Bulk RNA-seq | Shoot tip | Wild plant 1-1 shoot tip | 7.10 | Gene annotation |
| Opa_Wild_1-2SS | Bulk RNA-seq | Shoot tip | Wild plant 1-2 shoot tip | 6.77 | Gene annotation |
| Opa_Wild_2-1SS | Bulk RNA-seq | Shoot tip | Wild plant 2-1 shoot tip | 6.98 | Gene annotation |
| Opa_Wild_1-1ST | Bulk RNA-seq | Style | Wild plant 1-1 style | 7.02 | Gene annotation |
| Opa_Wild_1-1B | Bulk RNA-seq | Floral bud | Wild plant 1-1 floral bud | 6.78 | Gene annotation |

**Table S4. Summary of Cell Ranger processing metrics for root single-nucleus RNA-seq samples.**

Cell Ranger count was used to process two root single-nucleus RNA-seq libraries. Intronic reads were included during read alignment and UMI counting. Est., estimated; Conf., confidently; UMI, unique molecular identifier.

| Sample | Reads | Est. nuclei | Mean reads/nucleus | Median UMIs/nucleus | Median genes/nucleus | Genes detected | Genome mapped | Conf. genome mapped | Conf. transcriptome mapped | Reads in nuclei |
|---|---|---|---|---|---|---|---|---|---|---|
| ROOTC1 | 363,258,572 | 29,674 | 12,242 | 2,237 | 1,536 | 26,295 | 93.80% | 88.10% | 63.50% | 82.90% |
| ROOTC2 | 346,847,156 | 28,377 | 12,223 | 2,257 | 1,542 | 26,285 | 93.50% | 87.60% | 62.50% | 83.10% |

**Table S5. Arabidopsis marker enrichment used for *O. paniculata* root cluster annotation.**

**Cluster ID**, cluster identifier; **# Nuclei**, number of nuclei; **%**, percentage of total nuclei; **Opa markers**, number of *O. paniculata* cluster markers; **Ath cell type**, Arabidopsis reference cell type or state; **Ath markers**, number of Arabidopsis reference markers; **Overlap markers**, number of shared orthologous markers; ***P* value**, enrichment *P* value; **Adj. *P* value**, Benjamini-Hochberg-adjusted *P* value.

| Cluster ID | # Nuclei | % | Opa markers | Ath cell type | Ath markers | Overlap markers | *P* value | Adj. *P* value |
|---|---|---|---|---|---|---|---|---|
| g0 | 8,085 | 18.48% | 67 | Stem cell niche | 95 | 14 | 0.0020 | 0.0418 |
| g0 | 8,085 | 18.48% | 67 | Non-hair | 159 | 19 | 0.0038 | 0.0652 |
| g0 | 8,085 | 18.48% | 67 | Root cortex | 125 | 16 | 0.0042 | 0.0677 |
| g0 | 8,085 | 18.48% | 67 | Lateral root cap | 154 | 17 | 0.0148 | 0.2009 |
| g0 | 8,085 | 18.48% | 67 | Xylem pole pericycle | 70 | 8 | 0.0771 | 0.6076 |
| g1 | 5,125 | 11.71% | 28 | Lateral root cap | 154 | 9 | 0.0161 | 0.2052 |
| g1 | 5,125 | 11.71% | 28 | Phloem parenchyma | 91 | 6 | 0.0309 | 0.3228 |
| g1 | 5,125 | 11.71% | 28 | Phloem pole pericycle | 102 | 6 | 0.0506 | 0.4466 |
| g2 | 4,846 | 11.07% | 1 | Root procambium | 90 | 1 | 0.0875 | 0.6273 |
| g2 | 4,846 | 11.07% | 1 | Columella root cap | 95 | 1 | 0.0923 | 0.6506 |
| g3 | 4,695 | 10.73% | 9 | Root endodermis | 129 | 5 | 0.0024 | 0.0456 |
| g4 | 3,789 | 8.66% | 1 | G1/G0 phase | 16 | 1 | 0.0155 | 0.2039 |
| g5 | 3,650 | 8.34% | 41 | Phloem/Pericycle | 14 | 4 | 0.0016 | 0.0356 |
| g5 | 3,650 | 8.34% | 41 | Protoxylem | 185 | 14 | 0.0085 | 0.1262 |
| g5 | 3,650 | 8.34% | 41 | Pericycle | 68 | 7 | 0.0149 | 0.2009 |
| g5 | 3,650 | 8.34% | 41 | Root procambium | 90 | 8 | 0.0214 | 0.2398 |
| g5 | 3,650 | 8.34% | 41 | Phloem parenchyma | 91 | 8 | 0.0228 | 0.2490 |
| g5 | 3,650 | 8.34% | 41 | Xylem pole pericycle | 70 | 6 | 0.0537 | 0.4648 |
| g5 | 3,650 | 8.34% | 41 | Non-hair | 159 | 10 | 0.0864 | 0.6273 |
| g6 | 2,636 | 6.02% | 24 | Columella root cap | 95 | 7 | 0.0043 | 0.0677 |
| g6 | 2,636 | 6.02% | 24 | Stem cell niche | 95 | 6 | 0.0181 | 0.2182 |
| g6 | 2,636 | 6.02% | 24 | Root cortex | 125 | 7 | 0.0193 | 0.2220 |
| g6 | 2,636 | 6.02% | 24 | Phloem pole pericycle | 102 | 5 | 0.0802 | 0.6076 |
| g7 | 2,603 | 5.95% | 22 | Lateral root cap | 154 | 7 | 0.0348 | 0.3472 |
| g7 | 2,603 | 5.95% | 22 | Non-hair | 159 | 7 | 0.0407 | 0.3894 |
| g7 | 2,603 | 5.95% | 22 | Columella root cap | 95 | 5 | 0.0448 | 0.4194 |
| g7 | 2,603 | 5.95% | 22 | Root cap | 107 | 5 | 0.0691 | 0.5769 |
| g7 | 2,603 | 5.95% | 22 | Root epidermis | 48 | 3 | 0.0787 | 0.6076 |
| g8 | 1,847 | 4.22% | 103 | Non-hair | 159 | 38 | <0.0001 | <0.0001 |
| g8 | 1,847 | 4.22% | 103 | Stem cell niche | 95 | 26 | <0.0001 | <0.0001 |
| g8 | 1,847 | 4.22% | 103 | Lateral root cap | 154 | 28 | 0.0005 | 0.0128 |

| | | | | | | | | |
|---|---|---|---|---|---|---|---|---|
| g8 | 1,847 | 4.22% | 103 | Root cap | 107 | 20 | 0.0027 | 0.0495 |
| g8 | 1,847 | 4.22% | 103 | Root cortex | 125 | 22 | 0.0036 | 0.0640 |
| g8 | 1,847 | 4.22% | 103 | Phloem parenchyma | 91 | 17 | 0.0059 | 0.0900 |
| g8 | 1,847 | 4.22% | 103 | Root endodermis | 129 | 20 | 0.0236 | 0.2516 |
| g8 | 1,847 | 4.22% | 103 | Columella root cap | 95 | 14 | 0.0808 | 0.6076 |
| g8 | 1,847 | 4.22% | 103 | Root epidermis | 48 | 8 | 0.0974 | 0.6671 |
| g9 | 1,476 | 3.37% | 42 | G2/M phase | 66 | 26 | <0.0001 | <0.0001 |
| g9 | 1,476 | 3.37% | 42 | Root epidermis | 48 | 7 | 0.0024 | 0.0456 |
| g9 | 1,476 | 3.37% | 42 | Meristematic cell | 21 | 3 | 0.0504 | 0.4466 |
| g9 | 1,476 | 3.37% | 42 | Lateral root primordia | 12 | 2 | 0.0829 | 0.6134 |
| g10 | 1,333 | 3.05% | 73 | S phase | 82 | 40 | <0.0001 | <0.0001 |
| g10 | 1,333 | 3.05% | 73 | G2/M phase | 66 | 19 | <0.0001 | <0.0001 |
| g11 | 1,200 | 2.74% | 55 | Phloem parenchyma | 91 | 15 | <0.0001 | 0.0010 |
| g11 | 1,200 | 2.74% | 55 | Pericycle | 68 | 12 | 0.0001 | 0.0034 |
| g11 | 1,200 | 2.74% | 55 | Phloem pole pericycle | 102 | 14 | 0.0005 | 0.0128 |
| g11 | 1,200 | 2.74% | 55 | Phloem | 115 | 15 | 0.0005 | 0.0129 |
| g11 | 1,200 | 2.74% | 55 | Root procambium | 90 | 10 | 0.0169 | 0.2096 |
| g11 | 1,200 | 2.74% | 55 | Xylem pole pericycle | 70 | 7 | 0.0727 | 0.5857 |
| g12 | 925 | 2.11% | 113 | Companion cell | 126 | 57 | <0.0001 | <0.0001 |
| g12 | 925 | 2.11% | 113 | Phloem | 115 | 34 | <0.0001 | <0.0001 |
| g12 | 925 | 2.11% | 113 | Sieve element | 153 | 25 | 0.0187 | 0.2200 |
| g12 | 925 | 2.11% | 113 | Meristematic cell | 21 | 5 | 0.0707 | 0.5791 |
| g13 | 813 | 1.86% | 84 | Root procambium | 90 | 28 | <0.0001 | <0.0001 |
| g13 | 813 | 1.86% | 84 | Xylem | 140 | 30 | <0.0001 | <0.0001 |
| g13 | 813 | 1.86% | 84 | Protoxylem | 185 | 33 | <0.0001 | <0.0001 |
| g13 | 813 | 1.86% | 84 | Root stele | 89 | 16 | 0.0013 | 0.0293 |
| g13 | 813 | 1.86% | 84 | Metaxylem | 164 | 20 | 0.0329 | 0.3360 |
| g13 | 813 | 1.86% | 84 | Columella root cap | 95 | 13 | 0.0374 | 0.3650 |
| g13 | 813 | 1.86% | 84 | Phloem pole pericycle | 102 | 13 | 0.0618 | 0.5252 |
| g13 | 813 | 1.86% | 84 | Pericycle | 68 | 9 | 0.0936 | 0.6506 |
| g14 | 401 | 0.92% | 72 | Sieve element | 153 | 46 | <0.0001 | <0.0001 |
| g14 | 401 | 0.92% | 72 | Phloem | 115 | 13 | 0.0483 | 0.4432 |
| g15 | 265 | 0.61% | 90 | Metaxylem | 164 | 51 | <0.0001 | <0.0001 |
| g15 | 265 | 0.61% | 90 | Xylem | 140 | 41 | <0.0001 | <0.0001 |
| g16 | 69 | 0.16% | 280 | Root endodermis | 129 | 72 | <0.0001 | <0.0001 |
| g16 | 69 | 0.16% | 280 | G1/G0 phase | 16 | 9 | 0.0128 | 0.1833 |

**Table S6. Known shikonin biosynthetic gene families in *O. paniculata*.**

**Ler query ID** indicates the *Lithospermum erythrorhizon* gene used for homology search. Gene numbers are shown for each species. **Root-high** and **Peri-high** indicate the numbers of *O. paniculata* genes with high expression in roots or the periderm-associated cluster, respectively.

| Pathway | Family Abbr. | Family Name | Ler query ID | Reference | Gene number | | | | | | | | | |
| --- | --- | --- | --- | --- | --- | --- | --- | --- | --- | --- | --- | --- | --- | --- |
| | | | | | **Opa** | **Epl** | **Ler** | **Pre** | **Ema** | **Llu** | **Cca** | **Ath** | **Root-high** | **Peri-high** |
| MVA | AACT | acetoacetyl-CoA thiolase | Leryth_024902 | (Suttiyut *et al.*, 2022) | 3 | 5 | 3 | 3 | 3 | 1 | 2 | 2 | 1 | 1 |
| MVA | HMGS | 3-hydroxy-3-methylglutaryl-CoA synthase | Leryth_023735 | (Suttiyut *et al.*, 2022) | 2 | 4 | 2 | 2 | 2 | 1 | 1 | 1 | 1 | 2 |
| MVA | HMGR | 3-hydroxy-3-methylglutaryl-CoA reductase | Leryth_013014 | (Wang *et al.*, 2023) | 13 | 17 | 7 | 12 | 4 | 5 | 2 | 2 | 6 | 11 |
| MVA | MVAK | mevalonate 5-phosphokinase | Leryth_020903 | (Suttiyut *et al.*, 2022) | 1 | 2 | 1 | 2 | 2 | 2 | 1 | 1 | 1 | 1 |
| MVA | PMVK | 5-phosphomevalonate phosphokinase | Leryth_000515 | (Suttiyut *et al.*, 2022) | 2 | 3 | 2 | 2 | 1 | 0 | 0 | 0 | 2 | 1 |
| MVA | MVD | mevalonate diphosphate decarboxylase | Leryth_007488 | (Suttiyut *et al.*, 2022) | 1 | 1 | 1 | 1 | 2 | 1 | 1 | 2 | 1 | 1 |
| MVA | IDI | isopentenyl diphosphate isomerase | Leryth_027290 | (Suttiyut *et al.*, 2022) | 1 | 2 | 1 | 2 | 2 | 2 | 1 | 2 | 1 | 1 |
| MVA | GPPS | geranyl diphosphate synthase | Leryth_023382 | (Ueoka *et al.*, 2020; Yazaki *et al.*, 2002) | 3 | 3 | 3 | 5 | 2 | 1 | 2 | 2 | 1 | 1 |
| MEP | DXS | 1-deoxy-D-xylulose-5-phosphate synthase | Leryth_023243 | (Suttiyut *et al.*, 2022) | 1 | 0 | 1 | 1 | 2 | 4 | 2 | 0 | 1 | 0 |

| | | | | | | | | | | | | | | |
|---|---|---|---|---|---|---|---|---|---|---|---|---|---|---|
| MEP | DXR | 1-deoxy-D-xylulose-5-phosphate reductoisomerase | Leryth_020602 | (Suttiyut *et al.*, 2022) | 1 | 2 | 1 | 2 | 2 | 3 | 1 | 1 | 0 | 0 |
| MEP | MCT | 2-C-methyl-D-erythritol-4-phosphate cytidylyltransferase | Leryth_022025 | (Suttiyut *et al.*, 2022) | 1 | 1 | 1 | 1 | 1 | 1 | 1 | 1 | 0 | 0 |
| MEP | CMK | 4-diphosphocytidyl-2-C-methyl-D-erythritol 2-phosphokinase | Leryth_000591 | (Suttiyut *et al.*, 2022) | 1 | 1 | 1 | 1 | 1 | 1 | 1 | 1 | 0 | 0 |
| MEP | MDS | 2-C-methyl-D-erythritol 2,4-cyclodiphosphate synthase | Leryth_019322 | (Suttiyut *et al.*, 2022) | 1 | 1 | 1 | 1 | 1 | 2 | 1 | 1 | 0 | 0 |
| MEP | HDS | 1-hydroxy-2-methyl-2-butenyl-diphosphate synthase | Leryth_011320 | (Suttiyut *et al.*, 2022) | 2 | 2 | 1 | 1 | 1 | 1 | 1 | 1 | 0 | 0 |
| MEP | HDR | 1-hydroxy-2-methyl-2-(E)-butenyl-4-diphosphate reductase | Leryth_011577 | (Suttiyut *et al.*, 2022) | 2 | 4 | 1 | 2 | 1 | 4 | 1 | 1 | 0 | 0 |
| PP | PAL | phenylalanine ammonia lyase | Leryth_007575 | (Yazaki *et al.*, 1997) | 4 | 9 | 4 | 4 | 5 | 4 | 3 | 4 | 1 | 2 |
| PP | C4H | cinnamate 4-hydroxylase | Leryth_022140 | (Suttiyut *et al.*, 2022) | 2 | 6 | 1 | 3 | 2 | 2 | 1 | 1 | 1 | 1 |
| PP | 4CL | 4-coumarate-CoA ligase | Leryth_022863 | (Nakanishi *et al.*, 2024) | 3 | 2 | 3 | 2 | 3 | 3 | 2 | 2 | 0 | 0 |
| Shikonin | PGT | 4-hydroxybenzoate-3-geranyltransferase | Leryth_015068 | (Ohara *et al.*, 2009) | 11 | 13 | 8 | 10 | 12 | 3 | 8 | 1 | 6 | 7 |
| Shikonin | CYP76B | cytochrome P450 family 76 subfamily B | Leryth_016594 | (Song *et al.*, 2020; Wang *et al.*, 2019) | 23 | 43 | 18 | 17 | 62 | 14 | 21 | 0 | 12 | 4 |
| Shikonin | CYP82AR | cytochrome P450 family 82 subfamily AR | Leryth_026973 | (Song *et al.*, 2021) | 8 | 13 | 7 | 4 | 34 | 6 | 13 | 5 | 4 | 3 |
| Shikonin | SAT/AAT | shikonin/alkannin acyltransferases | Leryth_026972 | (Oshikiri *et al.*, 2020, 2024) | 30 | 36 | 14 | 14 | 13 | 1 | 3 | 0 | 11 | 5 |

**Table S7. Copy number of the COQ4 gene family across representative species.**

| Species | Order | Family | COQ4 Count |
| --- | --- | --- | --- |
| *Amborella trichopoda* | Amborellales | Amborellaceae | 1 |
| *Aristolochia fimbriata* | Piperales | Aristolochiaceae | 1 |
| *Nelumbo nucifera* | Proteales | Nelumbonaceae | 2 |
| *Zostera marina* | Alismatales | Zosteraceae | 1 |
| *Brachypodium distachyon* | Poales | Poaceae | 1 |
| *Hordeum vulgare* | Poales | Poaceae | 1 |
| *Oryza sativa* | Poales | Poaceae | 2 |
| *Setaria italica* | Poales | Poaceae | 1 |
| *Sorghum bicolor* | Poales | Poaceae | 1 |
| *Triticum aestivum* | Poales | Poaceae | 3 |
| *Zea mays* | Poales | Poaceae | 1 |
| *Musa acuminata* | Zingiberales | Musaceae | 3 |
| *Spinacia oleracea* | Caryophyllales | Amaranthaceae | 1 |
| *Vitis vinifera* | Vitales | Vitaceae | 1 |
| *Citrus sinensis* | Sapindales | Rutaceae | 1 |
| *Eucalyptus grandis* | Myrtales | Myrtaceae | 1 |
| *Gossypium hirsutum* | Malvales | Malvaceae | 2 |
| *Theobroma cacao* | Malvales | Malvaceae | 1 |
| *Arabidopsis thaliana* | Brassicales | Brassicaceae | 1 |
| *Brassica campestris* | Brassicales | Brassicaceae | 2 |
| *Brassica napus* | Brassicales | Brassicaceae | 3 |
| *Prunus persica* | Rosales | Rosaceae | 1 |
| *Cucumis sativus* | Cucurbitales | Cucurbitaceae | 1 |
| *Juglans regia* | Fagales | Juglandaceae | 2 |
| *Manihot esculenta* | Malpighiales | Euphorbiaceae | 1 |
| *Populus trichocarpa* | Malpighiales | Salicaceae | 2 |
| *Ricinus communis* | Malpighiales | Euphorbiaceae | 3 |
| *Glycine max* | Fabales | Fabaceae | 3 |
| *Medicago truncatula* | Fabales | Fabaceae | 3 |
| *Helianthus annuus* | Asterales | Asteraceae | 7 |
| *Lactuca sativa* | Asterales | Asteraceae | 1 |
| *Erythranthe guttata* | Lamiales | Phrymaceae | 1 |
| *Lindenbergia luchunensis* | Lamiales | Orobanchaceae | 1 |
| *Coffea canephora* | Gentianales | Rubiaceae | 1 |
| *Capsicum annuum* | Solanales | Solanaceae | 1 |
| *Nicotiana tabacum* | Solanales | Solanaceae | 2 |
| *Solanum lycopersicum* | Solanales | Solanaceae | 1 |
| *Solanum tuberosum* | Solanales | Solanaceae | 1 |

| | | | |
|---|---|---|---|
| *Ipomoea nil* | Solanales | Convolvulaceae | 1 |
| *Onosma paniculata* | Boraginales | Boraginaceae | 7 |
| *Lithospermum erythrorhizon* | Boraginales | Boraginaceae | 9 |
| *Echium plantagineum* | Boraginales | Boraginaceae | 11 |
| *Pectocarya recurvata* | Boraginales | Boraginaceae | 7 |
| *Ehretia macrophylla* | Boraginales | Ehretiaceae | 5 |

**Table S8. Primers for cloning OpC4L candidates.**

| Primer names | Oligonucleotide sequences with adaptors underlined (5' to 3') |
| --- | --- |
| CP1-f | <u>AAATGGGTCGCGGATCC</u>ATGGCAATGCTAGAAGCTGC |
| CP1-r | <u>AAGCTTGTCGACGGAGCTC</u>TCAGTCTTGCTTTGGTGGTG |
| CP2-f | CP1-f |
| CP2-r | <u>AAGCTTGTCGACGGAGCTC</u>TCAGTCTTGGTTTGGTGGTG |
| CP3-f | <u>AAATGGGTCGCGGATCC</u>ATGCAGGCTTTAACTCCATCG |
| CP3-r | <u>AAGCTTGTCGACGGAGCTC</u>CTATTCCCTTGACGGGCTCC |
| CP4-f | <u>AAATGGGTCGCGGATCC</u>ATGCATTCATTAATTCTATCAATTATCC |
| CP4-r | <u>AAGCTTGTCGACGGAGCTC</u>TCACATAAACGGTGGAATAC |
| CP5-f | <u>AAATGGGTCGCGGATCC</u>ATGGAAAGAAAAGTGGCTATC |
| CP5-r | <u>AAGCTTGTCGACGGAGCTC</u>TCATGACTGAGCATAATCAAGAG |
| CP6-f | <u>AAATGGGTCGCGGATCC</u>ATGGAAGAAGGGCTCCATC |
| CP6-r | <u>AAGCTTGTCGACGGAGCTC</u>TCAAGATGCATTTAATTTGGACC |
| CP7-f | <u>AAATGGGTCGCGGATCC</u>ATGTGTTTTGGTTCACTAGCC |
| CP7-r | <u>AAGCTTGTCGACGGAGCTC</u>TCAAAGACAATTGAGTATAACCAG |
| CP8-f | <u>AAATGGGTCGCGGATCC</u>ATGGAAGAAGGATTTCAACTTC |
| CP8-r | <u>AAGCTTGTCGACGGAGCTC</u>TTAAGATCCTCCATCGAATC |
| CP9-f | <u>AAATGGGTCGCGGATCC</u>ATGCATAACATCTTCTTGGAG |
| CP9-r | <u>AAGCTTGTCGACGGAGCTC</u>TCAACATAGTTGGGGTAAAG |
| CP10-f | <u>AAATGGGTCGCGGATCC</u>ATGTTGTCCTTCAACAGAAGCAC |
| CP10-r | <u>AAGCTTGTCGACGGAGCTC</u>TCAACGGTAGCTACGATAACTGG |
| CP11-f | <u>AAATGGGTCGCGGATCC</u>ATGGGAGAAATAGCTGAACTAG |
| CP11-r | <u>AAGCTTGTCGACGGAGCTC</u>TCAAATCTTCACTAGATCAAGAG |

**Table S9. Primers for cloning COQ4 family proteins identified in this study.**

| Primer names | Oligonucleotide sequences with adaptors underlined (5' to 3') |
| --- | --- |
| OpCOQ4-f | AAATGGGTCGCGGATCCATGCTCGGAGGTTCACG |
| OpCOQ4-r | AAGCTTGTCGACGGAGCTCTCAAATGGATCCGTTC |
| AtCOQ4-f | AAATGGGTCGCGGATCCATGATTATTGAAAGAGC |
| AtCOQ4-r | AAGCTTGTCGACGGAGCTCTCATTTAGGATGTTGAG |
| BvCOQ4-f | AAATGGGTCGCGGATCCATGCCGCACATACCGCGG |
| BvCOQ4-r | AAGCTTGTCGACGGAGCTCTCACAGCGCCTGCCCAC |
| ScCOQ4-f | AAATGGGTCGCGGATCCATGTTGAGGTTATCTTTAC |
| ScCOQ4-r | AAGCTTGTCGACGGAGCTCTCATGCTGGAGTCGTGG |

**Table S10. Primers for cloning OpC4L mutants.**

| Primer names | Oligonucleotide sequences with adaptors underlined (5' to 3') |
| --- | --- |
| H128A-f | CTCGGGAGGCAGCTGACATATGGCACACACTGTTTAAC |
| H128A-r | GTGCCATATGTCAGCTGCCTCCCGAGATCTCATGACAAC |
| D129A-f | CGGGAGGCACATGGCATATGGCACACACTGTTTAACC |
| D129A-r | GTGTGTGCCATATGCCATGTGCCTCCCGAGATCTCATG |
| H132A-f | CACATGACATATGGGCCACACTGTTTAACCTCAATACT |
| H132A-r | GTTAAACAGTGTGGCCCATATGTCATGTGCCTCCCGAG |
| E144A-f | CTAACTTGATTGGTGCAACGGCGTTGAAGCTCATTGAAT |
| E144A-r | CTTCAACGCCGTTGCACCAATCAAGTTAGTATTGAGGT |
| K148A-f | GTGAAACGGCGTTGGCGCTCATTGAATTCGAGCAGAT |
| K148A-r | CTCGAATTCAATGAGCGCCAACGCCGTTTCACCAATC |

**Table S11. Primers for construction of OpC4L and OpCOQ4 expression vectors.**

| Primer names | Oligonucleotide sequences with adaptors underlined (5' to 3') |
| --- | --- |
| C4L_pGEX-6P-f | GGGGCCCCTGGGATCCATGGCAATGCTAGAAGCT |
| C4L_pGEX-6P-r | CGACCCGGGAATTCCGGTCAGTCTTGCTTTGGTGG |
| C4L_pRI101-f | CTTCACTGTTGATACATATGGCAATGCTAGAAGCT |
| C4L_pRI101-r | ATCCGGTACCCCCGGGGTCTTGCTTTGGTGGTGG |
| COQ4_pRI101-f | CTTCACTGTTGATACATATGCTCGGAGGTTCACGT |
| COQ4_pRI101-r | ATCCGGTACCCCCGGGAATGGATCCGTTCAGTTC |

### Datasets (separate file)

Dataset S1. Functional annotation of predicted protein-coding genes in *Onosma paniculata*.

Dataset S2. Highly expressed genes in the root tissues.

Dataset S3. Highly expressed genes in the peridermis-like cell cluster.

Dataset S4. *O. paniculata* genes assigned to known shikonin biosynthesis-related gene families.

Dataset S5. Annotation of genes in the shikonin co-expression module.

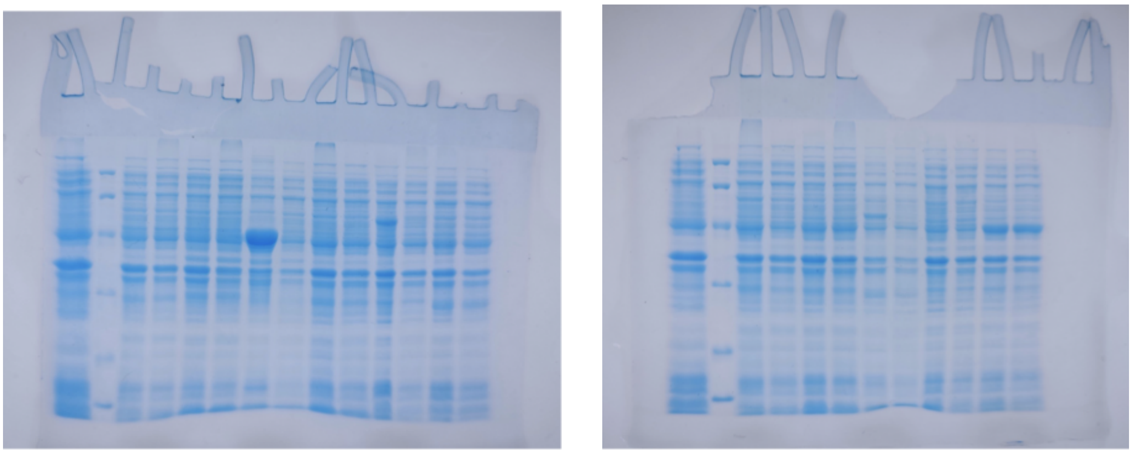

**The original SDS-PAGE gels in Supplementary Figure 25**

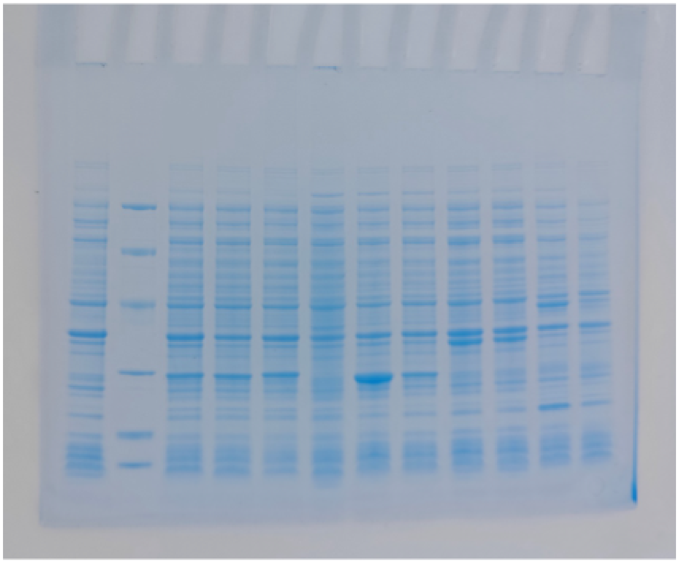

**The original SDS-PAGE gels in Supplementary Figure 28**

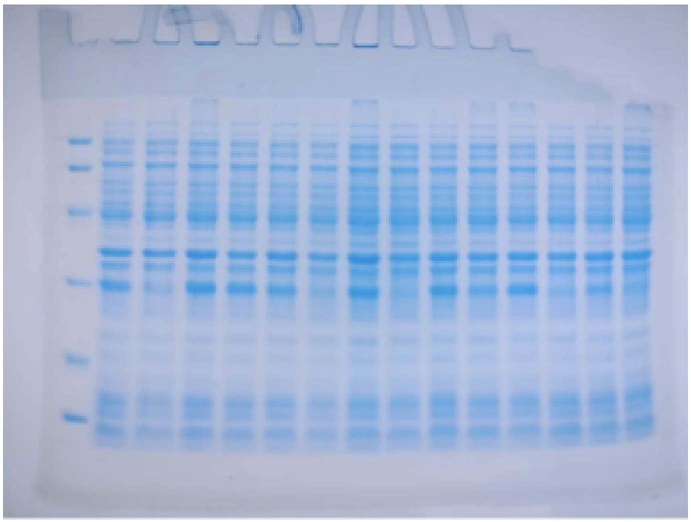

**The original SDS-PAGE gels in Supplementary Figure 32**

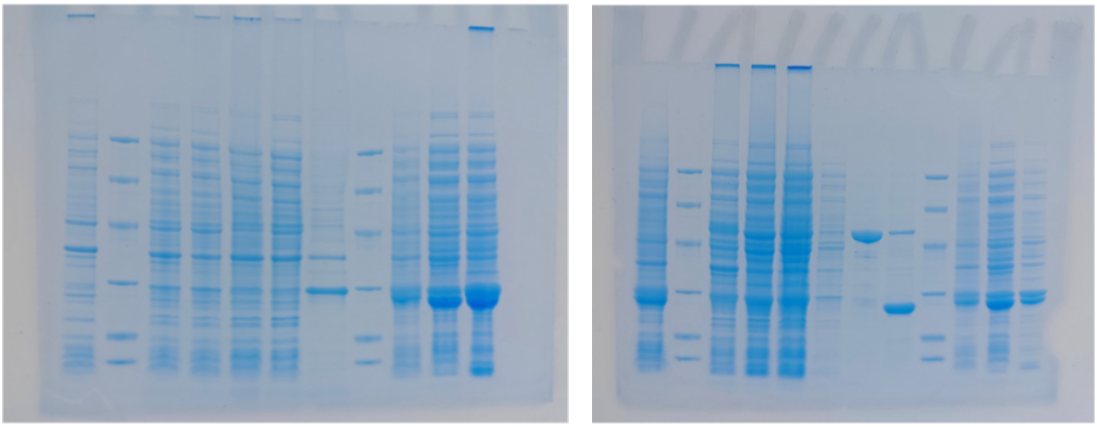

**The original SDS-PAGE gels in Supplementary Figure 36**
